# A core combination of post-transcriptional processes drives mRNA poly(A) profile diversity

**DOI:** 10.64898/2026.12.10.772590

**Authors:** Pietro Giraudo, Quentin Simonnot, Hanzhang Yu, Léa Gerber, Jackson Peter, David Pflieger, Elodie Ubrig, Anatole Dos Anjos Alves Simao, Maïssanne Dahmani, Ikram Bendraoua, Caroline de Almeida, Pattarayuth Nakkongkum, Abdelmalek Alioua, Anthony Gobert, Damien Garcia, Reed S. Sorenson, Leslie E. Sieburth, Hoel Queffelec, Thanin Chantarachot, Heike Lange, Nikolay E. Shirokikh, Alice Cleynen, Hélène Zuber, Dominique Gagliardi

## Abstract

Eukaryotic mRNAs exhibit diverse poly(A) tail length distributions whose regulatory origins remain elusive. Intriguingly, poly(A) tail length shows limited correlation with the translational engagement of mRNAs, their abundance or stability, except for early developmental stages in animals. Using *Arabidopsis thaliana*, we show that poly(A) tail heterogeneity arises from the interplay of PABP loading, deadenylation, decapping, and uridylation, and that gene-specific determinants can add another regulatory layer. These combinatorial poly(A) tail-shaping constraints can be modulated in a transcript-dependent manner, producing distinct polyadenylation profiles even among mRNAs with comparable abundance, stability, or translational output. Mathematical modeling reveals that complex polyadenylation patterns can be accurately reproduced using a small number of parameters. Conversely, different combinations of those parameters can converge on near-identical profiles. Altogether, our findings suggest that poly(A) tail diversity reflects combinatorial post-transcriptional processes. We propose that this dynamic interplay of constraints confers robustness to gene expression while enabling flexible regulation in response to developmental or environmental cues.

**Graphical abstract:** 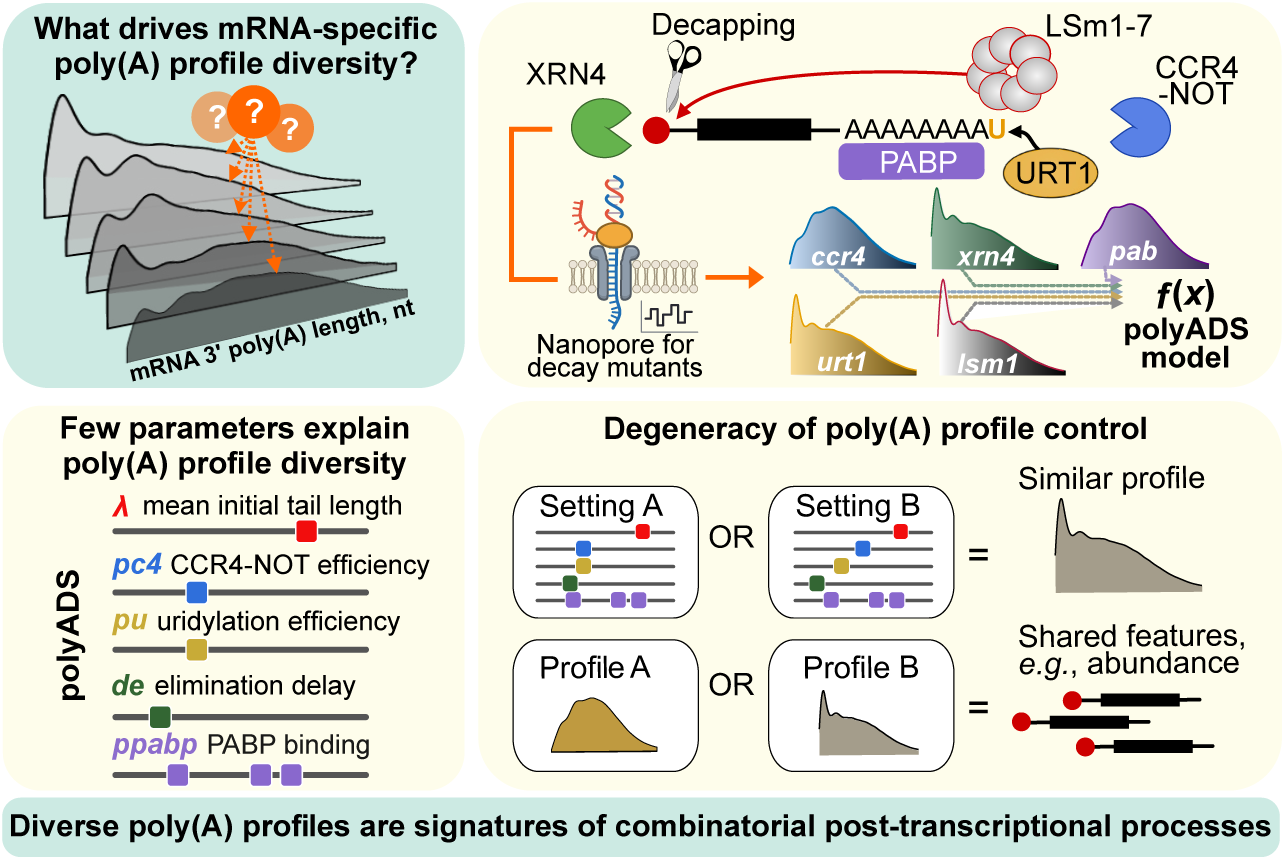

## Introduction

The 3′ poly(A) tail is an essential feature of eukaryotic mRNAs, promoting nuclear export, translation, and stability^1^. However, the mechanisms by which poly(A) tail length regulates translation and decay have proven surprisingly complex. Highly regulated processes, including deadenylation, readenylation, heteropolymeric extension (i.e., the 3’ addition of A-rich tails interspersed with non-A nucleotides), terminal uridylation and cycles of translation, modulate poly(A) tail dynamics^1–3^. Understanding these processes requires accurate estimation of poly(A) tail length and composition.

Over the past decade, poly(A) tail length has been measured with increasing precision, initially by dedicated transcriptome-wide profiling methods built on Illumina sequencing^4–6^, and more recently by long-read approaches based on PacBio and Nanopore sequencing^7^. These long-read methods enable the resolution of individual mRNA molecules and their poly(A) tails, including internal and terminal non-adenosine residues^8–10^. All these sequencing approaches have revealed puzzling and sometimes counterintuitive features of poly(A) tail regulation. For example, outside of early animal development, mRNA poly(A) tail length does not correlate positively with translation or stability^5,11^. In differentiated cells, some stable, well-translated mRNAs can have relatively short tails, while unstable mRNAs can possess long ones^5,6^. Furthermore, both global and gene-specific poly(A) length distributions vary across developmental stages in *Arabidopsis thaliana* (hereafter Arabidopsis) and across mouse organs^8,10,12^. Early profiling methods also observed that poly(A) profiles can differ substantially between mRNAs with comparable steady-state abundance or translational engagement^5,8^. Notably, poly(A) profile diversity can be evolutionarily conserved among orthologous mRNAs across mammalian or plant species, as well as across tissues^5,8,12,13^. This conservation suggests that intergenic variability in poly(A) profiles reflects functional roles that are only beginning to be explored^12^.

The relationship between deadenylation and decay remains incompletely understood. In mouse fibroblasts, deadenylation rates span a 1,000-fold range, as do the decay rates of short-tailed mRNAs. Transcripts that are deadenylated more rapidly also decay faster once their tails become short^14^. More broadly, transcriptome-wide deadenylation rates correlate with mRNA half-life in both mouse and yeast^14,15^. However, decay of yeast mRNAs can be modelled independently of deadenylation^16^. Overall, deadenylation may be viewed as promoting mRNA decapping without being a prerequisite. Dissecting the global relationship between deadenylation and decay in mouse and budding yeast cells has greatly benefited from mathematical models built using transcriptome-wide poly(A) datasets^14–16^. To date, such models have not been used to explain the intriguing intergenic diversity of poly(A) profiles observed at steady state.

In this study, we characterized a core set of poly(A)-shaping parameters and developed a mathematical model to understand how poly(A) tail diversity is established in Arabidopsis. We first identified a gene-specific determinant that acts as a positive regulator of gene expression and modulates poly(A) profiles, illustrating the influence of gene-specific determinants on poly(A) profiles. However, the diversity of profiles observed *in vivo* cannot be explained solely by gene-specific determinants. Therefore, we also investigated how global processes linked to RNA decay, including deadenylation, uridylation, decapping, 5′-3′ exoribonucleolytic digestion, and PABP loading, shape mRNA poly(A) profiles. Our results show that distinct RNA decay factors modulate poly(A) profiles in specific ways. In particular, we find that the paralogous deadenylases CCR4A/B, subunits of the CCR4-NOT deadenylase complex^17^, prevent uridylation of long poly(A) tails in wild-type cells, and that uridylation and deadenylation act antagonistically in shaping poly(A) tails. We integrated these findings into a mathematical model, named polyADS (PolyA tail Distribution Statistics), which predicts steady-state poly(A) tail profiles in both wild-type and RNA decay mutant backgrounds. Notably, polyADS demonstrates that the diversity of gene-specific poly(A) profiles can be predicted by varying a small number of constraints, and that distinct combinations of parameters can yield identical poly(A) profiles.

Together, our findings show that mRNA poly(A) profile diversity can be explained by a core combination of post-transcriptional processes, with another layer of gene-specific determinants further modulating poly(A) tail patterns. We propose that this diversity in poly(A) profiles does not constitute an independent regulatory layer, but rather emerges as a signature of the multiple post-transcriptional processes that jointly control mRNA metabolism. This variety of combinations might be advantageous for cells, enabling coordinated regulation of subsets of the transcriptome in response to developmental or environmental cues.

## Results

### Abundant and well-translated mRNAs have diverse poly(A) profiles

In this study, poly(A) tail size distributions of Arabidopsis mRNAs were analyzed using the nanopore sequencing method FLEP-seq2^8,10^. All poly(A) tail size distributions presented hereafter are gene-weighted, to avoid a predominant impact of abundant mRNAs. For most Arabidopsis tissues previously analyzed using FLEP-seq2, poly(A) tail sizes were broadly and usually bimodally distributed, producing two peaks corresponding to the 3′ end of poly(A) tails bound by one or two poly(A)-binding proteins (PABPs), respectively^8,10^. Yet, the position and prominence of these peaks showed variability between tissues, as previously reported^8,10^ and shown here for three biological replicates of rosette leaves and aerial parts of 11-day-old seedlings (Fig. 1a, b; Supplementary Table 1). The peaks were less well separated for the seedlings. Yet, both peaks became obvious when poly(A) size distributions were separately drawn for three groups that were defined by the position of their prominent peak in individual profiles: mRNAs with a prominent peak < 35 As, mRNAs with a prominent peak between 35 and 60 As and mRNAs with a prominent peak > 60 As (Supplementary Fig. 1a). Even though peaks in poly(A) profile distribution correspond to PABP toeprints^18^, their position varies between tissues, genes and, as shown thereafter, in mutant backgrounds. Therefore, we will not refer to those peaks by their position, but by the number of PABPs that can be accommodated (e.g., one-PABP Peak, two-PABP Peak).

**Fig. 1.**
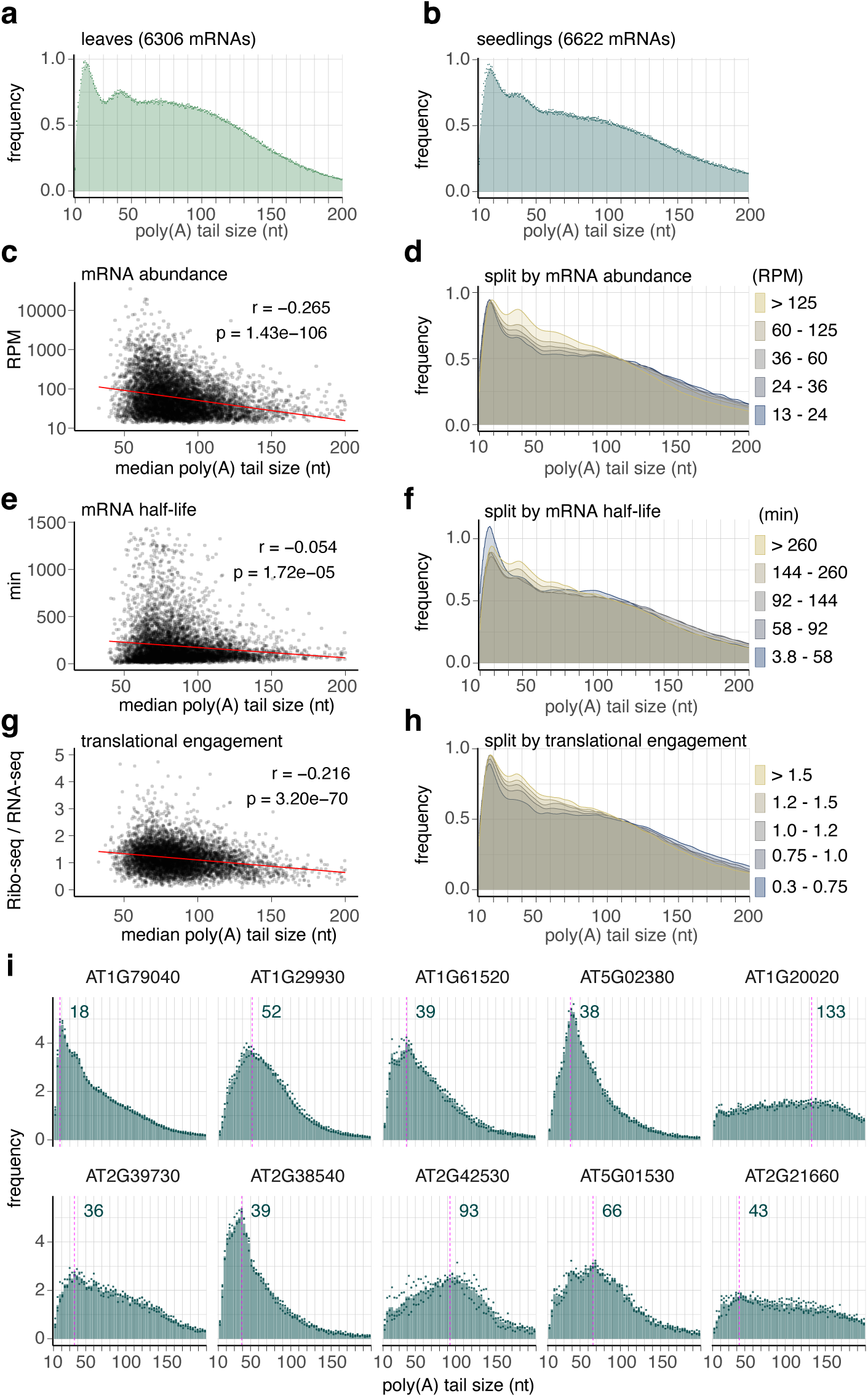
Abundant and well-translated mRNAs have diverse poly(A) profiles. **a**, Weighted poly(A) tail size distribution of the 6306 mRNAs supported by at least 50 reads in each of the three FLEP-seq2 library replicates for 24-day-old rosette leaves. **b**, Weighted poly(A) tail size distribution of the 6622 mRNAs supported by at least 50 reads in each of the three FLEP-seq2 library replicates for aerial parts of 11-day-old seedlings. In a and b, each dot shows the frequency (in %) of a specific poly(A) tail size (in nt) in one replicate. The border of the colored area shows the mean of three biological replicates. **c**, Dot plot comparing mRNA abundance versus median poly(A) tail size. Each dot shows the average abundance (in RPM) for each of the 6622 mRNAs detected in the seedling FLEP-seq2 datasets versus the median poly(A) tail size (in nt). **d**, Weighted poly(A) tail size distributions of the 6622 seedling mRNAs split into quantiles according to their mean abundance in the FLEP-seq2 datasets. **e**, Dot plot comparing mRNA half-life (in min) versus median poly(A) tail size (in nt) for the 6275 mRNAs detected in both FLEP-seq2 and the dataset from^19^. **f**, Weighted poly(A) tail size distributions of 6275 seedling mRNAs split into quantiles according to their half-life. **g**, Dot plot comparing translation engagement versus median poly(A) tail size for the 6549 mRNAs detected in both seedling FLEP-seq2 and the dataset from^20^. **h**, Weighted poly(A) tail size distributions of 6549 seedling mRNAs split into quantiles according to their translation engagement. **i**, Examples of poly(A) tail size profiles of 10 individual mRNAs selected among the top 40 most abundant mRNAs in the seedling FLEP-seq2 datasets. The dots show the frequency (in %) for poly(A) tail size bins of 3 nt for individual replicates. The bars represent the mean of three biological replicates. The dashed vertical line and the number indicate the most prominent peak determined by calculating the local maxima in the density estimation across the pooled data from three replicates. RPM, reads per million; r, spearman correlation coefficient; p, spearman associated p-value. Details for statistical analyses are shown in Supplementary Table 1.

To explore how mRNA poly(A) tail length relates to stability and translational engagement in *Arabidopsis thaliana*, our seedling FLEP-seq2 data were compared with published datasets generated from seedlings of similar age^19,20^. We also examined how poly(A) tail profiles vary with the abundance of mRNAs detected in our seedling FLEP-seq2 libraries. Consistent with findings in mammalian cell lines and *Caenorhabditis elegans*^5,6^, median poly(A) tail length in Arabidopsis mRNAs showed only weak negative correlations with abundance, stability, or translational engagement. Notably, highly expressed and efficiently translated mRNAs could have short median poly(A) tails (Fig. 1c, e, g). Median poly(A) tail length is therefore not a good indicator of stability, abundance or translational engagement.

It must be considered, however, that mRNAs with similar median poly(A) tail lengths may nonetheless have distinct tail length distributions. Therefore, we examined the poly(A) tail profiles for mRNAs grouped into five quantiles according to abundance, half-life, or translational engagement (Fig. 1d, f, h). Across all comparisons, a subtle yet consistent trend emerged: mRNAs with higher abundance, stability or translational engagement exhibited a significant enrichment of the two-PABP Peak (Fig. 1d, f, h; Supplementary Table 1). Conversely, mRNAs with a shorter half-life had a significantly increased one-PABP Peak (Fig. 1f; Supplementary Table 1). Both trends were confirmed when the first quantiles for the most abundant and least stable mRNAs were further subdivided into quantiles (Supplementary Fig. 1b, c; Supplementary Table 1). Similar observations were reproduced using previously published FLEP-seq2 poly(A) profiles for seedlings^8^ (Supplementary Fig. 1d-f; Supplementary Table 1).

Yet, transcriptome-wide correlations conceal an intriguing and as yet unexplained phenomenon: the remarkable diversity of poly(A) tail profiles among abundant and well-translated mRNAs. As illustrated in Fig. 1i, poly(A) profiles from 10 of the 40 most abundant mRNAs in our seedling libraries differed greatly in the number, shape, position, and amplitude of their peaks (all 40 profiles are shown in Supplementary Fig. 2). This heterogeneity showed no consistent association with functional category, ontology, or subcellular localization. Even among photosynthesis-related transcripts, which dominate the most abundant mRNA class in light-grown seedlings, profiles differed widely. For example, *PSBR* (AT1G79040, *PHOTOSYSTEM II SUBUNIT R*) mRNAs exhibited short poly(A) tails with a sharp peak at 18 As, whereas *CAB1* (AT1G29930, *CHLOROPHYLL A/B BINDING PROTEIN 1*) mRNAs displayed a broader distribution peaking at 52 As (Fig. 1i). Conversely, transcripts encoding functionally unrelated proteins such as *FNR-2* (AT1G20020, *FERREDOXIN-NADP(+)-OXIDOREDUCTASE 2*) and *GRP7* (AT2G21660, *GLYCINE RICH PROTEIN 7*) shared remarkably flat poly(A) distributions spanning 10-150 As (Fig. 1i), indicating relatively uniform poly(A) size distribution at steady state.

Finally, the 40 abundant mRNAs had different translation efficiencies and displayed a wide range of half-lives, with no clear relationship between decay rates and poly(A) tail sizes (Supplementary Fig. 1g, h, Supplementary Fig. 2). Of note, poly(A) tail size distributions are biologically robust and had little variability among the three biological replicates (Fig. 1i, Supplementary Fig. 2). This limited variability underscores the controlled nature of molecular mechanisms producing poly(A) profiles for individual mRNAs. A logical, yet unexplored, interpretation of these observations is that the diversity in poly(A) tail profiles arises from the interplay between general and gene-specific processes shaping poly(A) tails, both of which remain elusive in Arabidopsis.

### Cis-elements specifying poly(A) profiles can be located in 3’UTRs

The diversity of poly(A) profiles observed even among abundant transcripts may reflect the preferential routing of individual mRNAs to different poly(A)-shaping processes. This implies the existence of gene- and transcript-specific determinants impacting mRNA poly(A) profiles. To test the existence of such determinants in Arabidopsis, six genes were selected from the rosette leaf FLEP-seq2 data because of the varied poly(A) profiles in their mRNAs. Three of those genes code for chloroplast nuclear-encoded proteins: *DNA-DAMAGE-REPAIR/TOLERATION PROTEIN 112* (*DRT112*, AT1G20340) also known as *PLASTOCYANIN 2* (*PETE2*), *RUBISCO ACTIVASE* (*RCA*, AT2G39730) and *RUBISCO SMALL SUBUNIT 3B* (*RBCS3B*, AT5G38410). The remaining three genes were *RIBOSOME LARGE SUBUNIT PROTEIN 27* (*RPL27*, AT3G22230), a homologue of the *Drosophila melanogaster TRANSLATIONALLY CONTROLLED TUMOR PROTEIN* (*TCTP1*, AT3G16640) and *LIPID TRANSFER PROTEIN 1* (*ATLTP1*, called *LP1* hereafter, AT2G38540). *DRT112* and *RBCS3B* mRNAs presented poly(A) size distributions with clearly defined one-PABP and two-PABP Peaks with maxima at 20 and 41-42 As, respectively (Fig. 2a). *RPL27* and *TCTP1* mRNAs presented a prominent one-PABP Peak around 20 As with different proportions of long tails. *RCA* had a flatter and longer profile and *LP1* had a predominant two-PABP Peak around 40 As. To test whether those genes contain defined elements specifying their respective poly(A) profiles, they were cloned including their promoter and terminator (defined as *ca.* 2 and 0.5 kbp regions, respectively upstream of their transcription start site and downstream of the major polyadenylation site) and transiently expressed in *Nicotiana benthamiana* leaves. Transcript-specific poly(A) profiles were then analyzed in triplicates using Nano3’RACE, a protocol designed to identify tailing of individual mRNAs with substantial depth^21^. Minor differences exist between Arabidopsis leaf FLEP-seq2 profiles and those determined by Nano3’RACE from *N. benthamiana*. However, the respective poly(A) profiles were remarkably similar despite ectopic gene overexpression (Fig. 2a, b). Thus, we concluded that sequences of the six candidate genes are carrying the information necessary to shape the poly(A) tail length profiles of the respective transcripts and that the poly(A) shaping mechanisms are conserved between Arabidopsis and *N. benthamiana*.

**Fig. 2.**
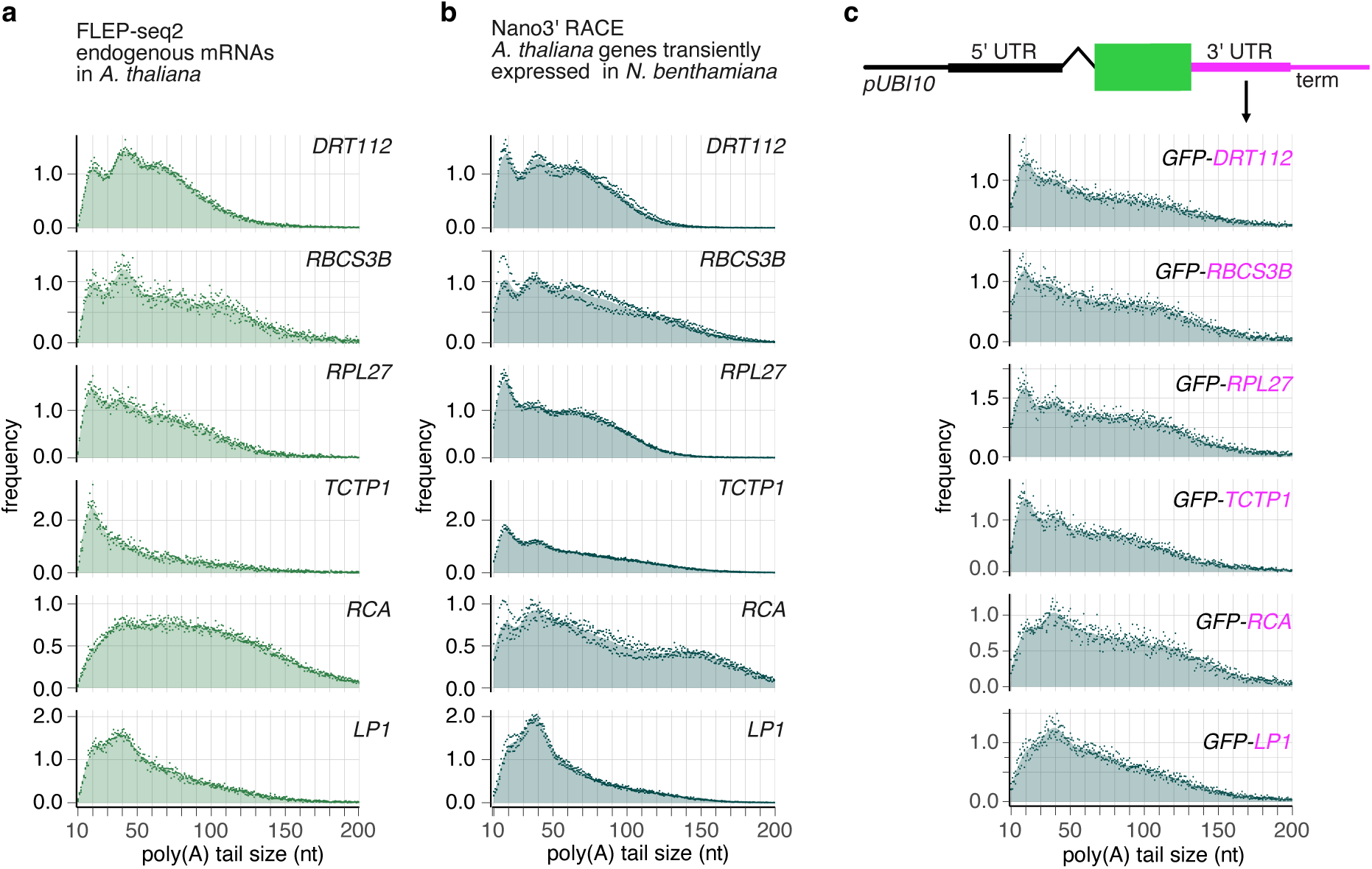
Preservation of *Arabidopsis* mRNA poly(A) profiles upon transient expression in *N. benthamian*a. **a**, Poly(A) tail size distributions of individual mRNA determined by FLEP-seq2 analysis of leaves of 24-day old *Arabidopsis thaliana* plants. Each dot shows the frequency (in %) of a specific poly(A) tail size (in nt) in one replicate. The border of the colored area shows the mean of three biological replicates. *DRT112, DNA-DAMAGE-REPAIR/TOLERATION PROTEIN 112* (AT1G20340); *RCA, RUBISCO ACTIVASE* (AT2G39730); *RBCS3B, RUBISCO SMALL SUBUNIT 3B* (AT5G38410); *RPL27*, *RIBOSOME LARGE SUBUNIT PROTEIN 27* (AT3G22230), *TCTP1, TRANSLATIONALLY CONTROLLED TUMOR PROTEIN* (AT3G16640); *LP1*, *LIPID TRANSFER PROTEIN 1* (AT2G38540). **b**, Poly(A) tail size distributions determined by Nano3’RACE following transient expression of *A. thaliana* genes in *N. benthamiana* leaves. Legend as in a. **c**, Poly(A) tail size distributions of chimeric mRNAs consisting of a sequence encoding GFP and the 3’ UTR of the indicated *A. thaliana* genes. The diagram on the top indicates the organization of the reporter constructs. The black line represents the promoter and the 5’ UTR of the Arabidopsis *UBIQUITIN 10* gene. The intron of the petunia chalcone synthase gene is indicated as bent line. The green block represents the sequence encoding GFP. The 3’ UTR and terminator of the different Arabidopsis genes are represented in magenta. Poly(A) profiles were determined by Nano3’RACE following transient expression of the reporter constructs in *N. benthamiana* leaves. Legend as in a. Details for statistical analyses are shown in Supplementary Table 2.

Gene-specific poly(A) determinants could be located anywhere in the gene sequence. Here, we focused on those that could be present in the 3’UTR, as the simplest and most closely localized *cis*-acting scenario. To this end, the 3’ region of the gene, from the 3’UTR to the terminator, was cloned downstream of a sequence coding for mGFP5 (hereafter called GFP), which contained an intron from a Petunia chalcone synthase gene. The *UBIQUITIN10* (*UBI10*) promoter was used to drive the expression of the reporter mRNAs (Fig. 2c). Both the *DRT112* and *RBCS3B* 3’ regions were insufficient to establish the poly(A) profiles of the respective endogenous gene sequence, implying the existence of determinants in other parts of those genes or alternatively, that unknown determinants in the synthetic GFP construct overrule the endogenous ones. By contrast, the poly(A) profiles were globally maintained using the respective 3’ region of the other candidate genes, indicating the presence of *cis*-elements sufficient for controlling the respective poly(A) profiles.

### A gene-specific determinant shapes poly(A) tails and stabilizes *LP1* mRNAs

We thereafter focused on the *LP1* gene, as its 3’ region is sufficient to establish a robust and specific poly(A) profile with a reduced or absent one-PABP Peak and a prominent two-PABP Peak. To further zoom in on the genetic determinant present in the 3’UTR of *LP1*, we mutated three consecutive blocks of 50 nt in the *LP1* 3’UTR, generating constructs named GFP-LP1m1/m2/m3. Each of the three 50 nt blocks was substituted by the first 50 nt of the *DRT112* 3’UTR (Fig. 3a). We chose this sequence because the *DRT112* 3’ region has no major impact on the poly(A) tail length regulation, and we assumed this was a safe sequence to avoid the introduction of unwanted elements that could influence the poly(A) tail length while still being able to disrupt the local nucleotide organization. We also checked that the main polyadenylation site of *LP1* was not affected in any construct (Supplementary Fig. 3a). While modifying the sequence of blocks 1 and 3 had no impact, replacing block 2 of the *LP1* 3’UTR with the *DRT112* sequence clearly modified the poly(A) profile, with a shift of the prominent peak from a two-PABP Peak to a one-PABP Peak (Fig. 3b). We then expressed the *GFP-LP1* and the *GFP-LP1m2* reporters as stable transgenes in Arabidopsis, and monitored the poly(A) profiles by Nano3’RACE both in flowers and seedlings. The poly(A) profiles for *GFP-LP*1 mRNAs were slightly different between flowers and seedlings, but in both tissues, the distribution of the *GFP-LP1m2* mRNAs was shifted towards a one-PABP Peak (Fig. 3c, Supplementary Fig. 3b). This shows that similar results were observed for stable and transient expression of reporter transgenes and therefore confirms the validity of using the *N. benthamiana* transient expression system to study *LP1* poly(A) tail regulation. These results also demonstrate that LP1’s 3’UTR contains an active *cis*-element that we named poly(A) shaping element (PSE).

**Fig. 3.**
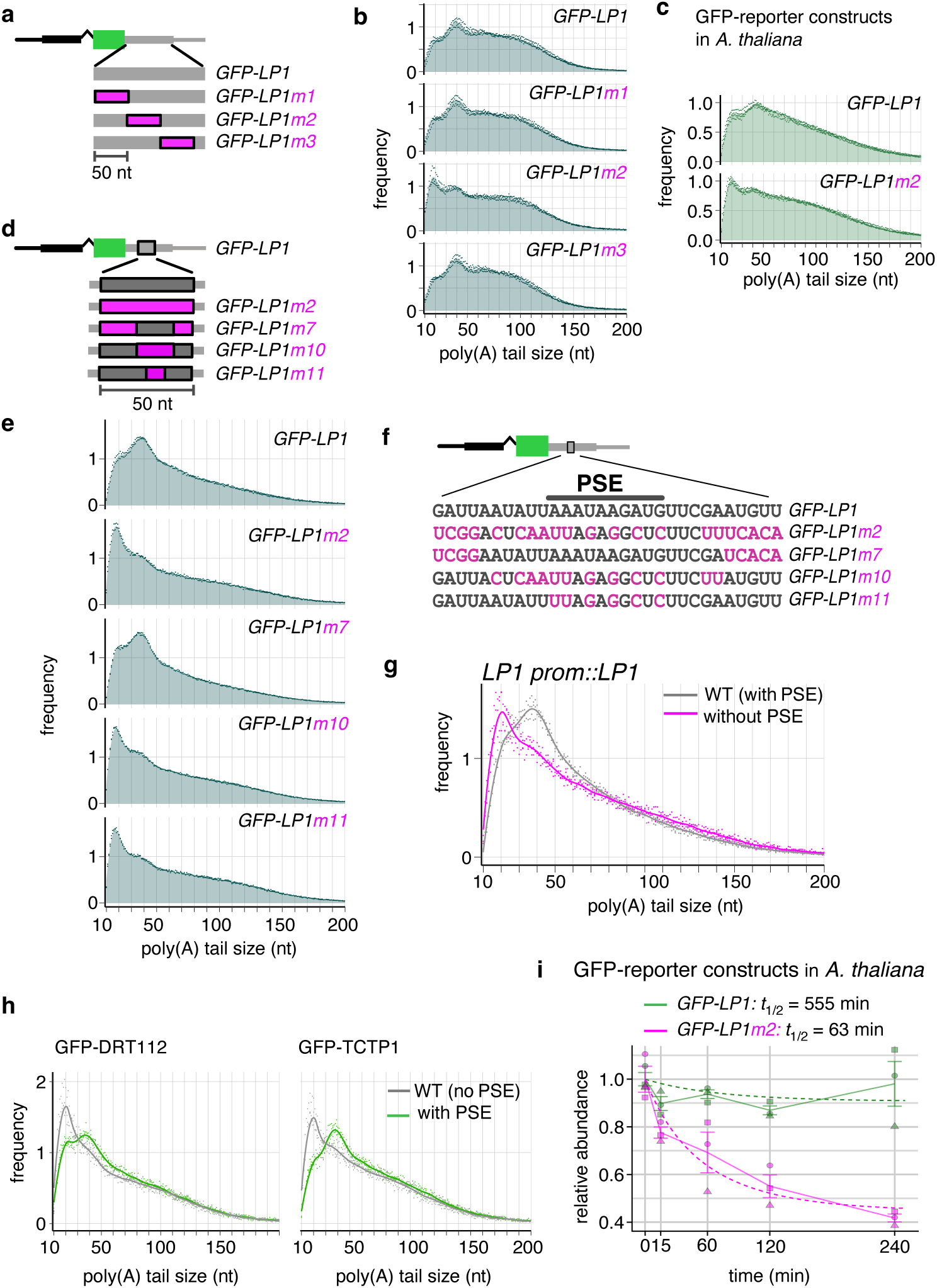
The 3’ UTR of *LP1* contains a poly(A) shaping element (PSE). **a**, Diagram of reporter mRNAs. The black line represents the promoter and the 5’ UTR of the Arabidopsis *UBIQUITIN 10* gene. The intron of the petunia chalcone synthase gene is indicated as bent line. The green block represents the sequence encoding GFP. The grey line represents the 3’ UTR of Arabidopsis *LP1.* The magenta block represents 50 nt derived from the 3’ UTR of *DRT112* that was used to replace the native sequence of the *LP1* 3’ UTR in the indicated region. **b**, Poly(A) size profiles obtained by Nano3’RACE upon transient expression of the reporter constructs in *N. benthamiana* leaves. Each dot shows the frequency (in %) of a specific poly(A) tail size (in nt) in one replicate. The border of the colored area shows the mean of three biological replicates. **c**, Poly(A) size profiles determined by Nano3’RACE of the indicated *GFP* reporter mRNAs with WT or mutated 3’ UTR in flowers obtained from transgenic *Arabidopsis* lines. **d**, Diagram of reporter mRNAs. The grey line represents the 3’ UTR of Arabidopsis *LP1*. The framed box indicates the location of the sequence that was altered for the experiment shown in panel e. The dark grey and magenta blocks indicate the sequence of *LP1* and *DRT112*, respectively. **e**, Poly(A) size profiles obtained by Nano3’RACE upon transient expression of the reporter constructs depicted in d in *N. benthamiana* leaves. **f**, Sequence of the 30 nt region encompassing the poly(A) shaping element (PSE). Nucleotides present in the wild-type sequence of the *LP1* 3’ UTR are shown in black. The nucleotides that were mutated to obtain the reporter mRNAs indicated on the right are shown in magenta. **g**, Poly(A) size profiles determined by Nano3’RACE upon transient expression of the WT (grey) and mutated (magenta) *LP1* gene from *Arabidopsis* in *N. benthamiana* leaves. Each dot shows the frequency (in %) of a specific poly(A) tail size (in nt) in one replicate. The line shows the mean of three biological replicates. **h**, Poly(A) size profiles obtained upon transient expression of the GFP reporter mRNA with the WT (grey) and PSE-containing (green) 3’ UTRs of the Arabidopsis *DRT112* (left) and *TCTP1* (right) genes in *N. benthamiana* leaves. **i**, Decay of *GFP-LP1* and *GFP-LP1m2* transcripts was assessed by RT-qPCR following transcriptional inhibition with cordycepin in transgenic Arabidopsis seedlings. Data were normalized to t = 0. Solid lines indicate the mean of the three biological replicates which are individually shown as distinct shapes. Bars represent standard errors of the mean. Dashed lines show the modeled decay. Details for statistical analyses are shown in Supplementary Table 3.

We then used the GFP-LP1m2 construct to knock-in parts of the *LP1* 3’UTR back. We used 6 fragments of 10 to 20 nt to generate the constructs GFP-LP1m4 to GFP-LP1m9 (Supplementary Fig. 3c). Only one of these constructs, GFP-LP1m7, was able to restore a poly(A) profile with a prominent two-PABP Peak in *N. benthamiana* leaves (Fig. 3d, e; Supplementary Fig. 3d). Because the chimeric GFP-LP1m7 construct contains parts of *DRT112* and *LP1* sequences, we then specifically mutated the corresponding sequence in the *GFP-LP1* reporter to obtain GFP-LP1m10 and still observed the expected shift from a prominent two-PABP Peak to a prominent one-PABP Peak, therefore narrowing down the PSE position within 20 nucleotides (Fig. 3d-f). This shift was also obtained by the mutation of 6 out of 10 nt of the PSE in the reporter construct GFP-LP1m11 (Fig. 3d-f). Finally, we mutated PSE in the full *Arabidopsis LP1* gene (*LP1prom::LP1*) and observed the expected shift in poly(A) tail profiles when expressed in *N. benthamiana* (Fig. 3g). Collectively, those data show that the mutation of PSE is sufficient to alter the poly(A) tail size distribution of the *LP1* gene.

The PSE was then introduced in the 3’UTR of *TCTP1* and *DRT112* fused to the *mGFP5* coding sequence. In both cases, the PSE was sufficient to shift a poly(A) size distribution with a prominent one-PABP Peak to one with a prominent two-PABP Peak (Fig. 3h). Therefore, PSE is able to modify the poly(A) profiles of mRNAs unrelated to *LP1*.

To determine the impact of PSE on *LP1* mRNA stability, the transgenic lines expressing the *GFP-LP1* and the *GFP-LP1m2* reporters were used for decay rate experiments, in which transcription was blocked by cordycepin and the decreasing amounts of the reporter mRNAs were followed by RT-qPCR. Interestingly, the *GFP-LP1m2* mRNAs were degraded *ca* 9 times faster than the *GFP-LP1* mRNAs (Fig. 3i). Therefore, PSE is a small gene-specific determinant which stabilizes *LP1* mRNAs and shapes poly(A) tails. More generally, this example illustrates that gene-specific determinants can impact poly(A) tail profiles.

### PABP toeprint positions may reflect deadenylation activity

The proportion of mRNAs whose poly(A) tails are substantially shaped by gene-specific determinants is unknown. By contrast, it is expected that mRNA metabolism, including decay, participates in controlling poly(A) profiles of all mRNAs. Notably, 3’ deadenylation is highly relevant in shaping the poly(A) tail profile. In *Arabidopsis*, two CCR4-like deadenylases, CCR4A and CCR4B encoded by paralogous genes AT3G58560 and AT3G58580, respectively, participate in shortening mRNA poly(A) tails and are integral components of CCR4-NOT complexes. CCR4A and CCR4B share 76% sequence identity^22^. We simultaneously inactivated both *CCR4A* and *CCR4B* genes using CRISPR/Cas9-based mutagenesis. One of two lines homozygous for mutations in both genes was selected and is hereafter referred to as *ccr4a/b*. In this mutant, a thymidine insertion at the beginning of the second exon of CCR4A introduces a +1 frameshift in the coding sequence (Fig. 4a). This mutation alters the amino acid sequence starting from Thr62 and generates a premature termination codon (PTC), thereby abolishing the production of a functional CCR4A protein. Similarly, a thymidine deletion at the end of the second exon of *CCR4B* causes a -1 frameshift in the coding sequence (Fig. 4a). This alteration modifies the amino acid sequence from Pro274 onward and introduces a PTC at the start of the EEP domain, upstream of the catalytic site (Fig. 4a). Consequently, any protein translated from the mutated *ccr4b* allele would be catalytically inactive. In addition, both mutations strongly affected *CCR4A* and *CCR4B* transcripts, as measured by RNA-seq (Fig. 5a).

**Fig. 4.**
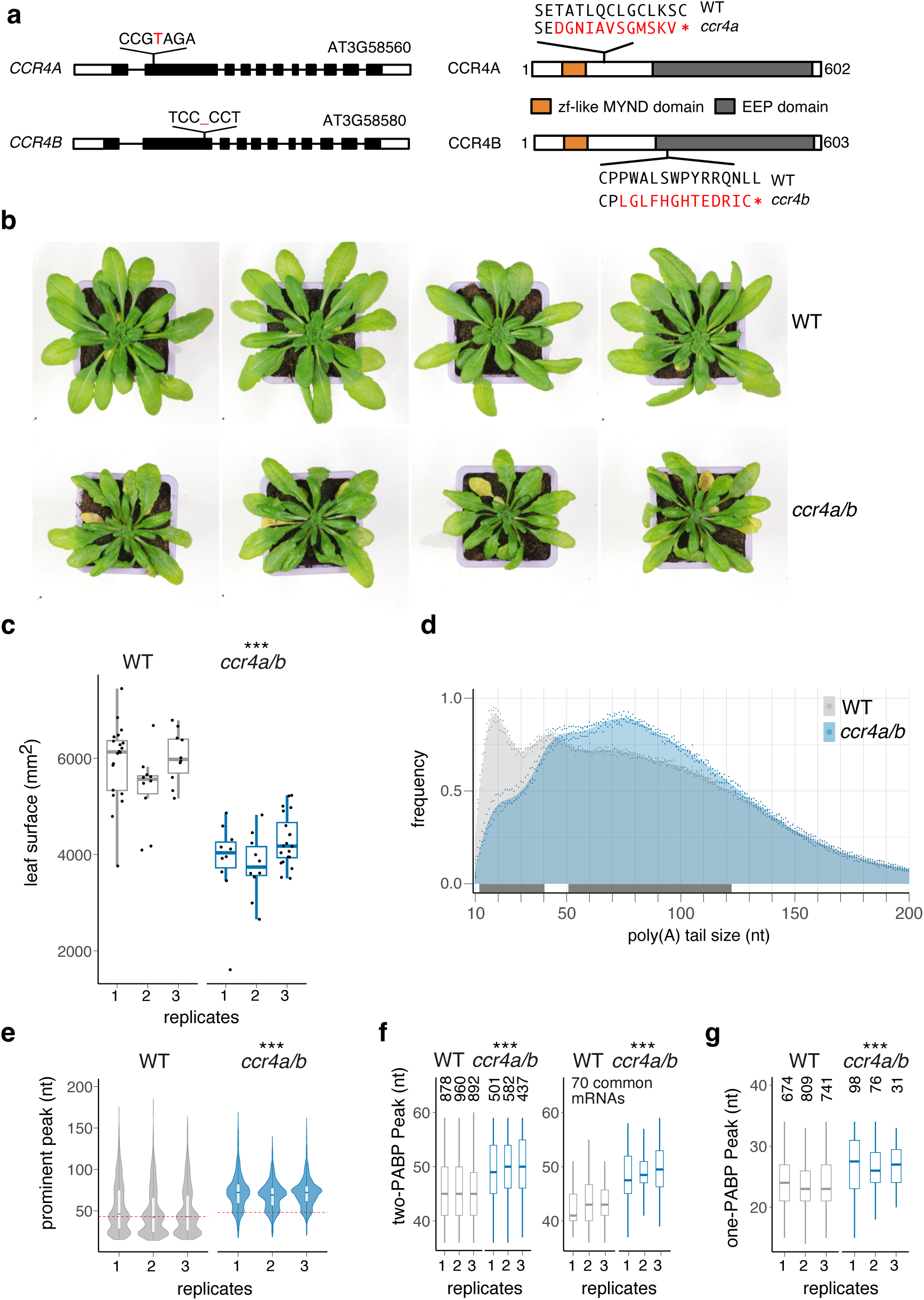
Loss of CCR4A/B shifts the maximum of PABP toeprints. **a**, Diagrams illustrating the structure of the Arabidopsis *CCR4A* and *CCR4B* genes and the respective mutations in the *ccr4a/b* mutant are shown on the left. The diagrams on the right illustrate the CCR4A/B proteins and the altered sequences generated by the mutations. The zf-like MYND domain proposed to mediate the interaction of CCR4 with CAF1 is shown as an orange box. The catalytic EEP domain is shown as a grey box. **b**, Representative images of 6-week-old WT (Col-0) and *ccr4a/b* plants. **c**, Box plot illustrating leaf surface of 6-week-old WT and *ccr4a/b* plants. Leaf area was determined by image analysis of three biological replicates. Each dot represents an individual plant. Differences in leaf surface were test using a Gamma generalized linear mixed-effects model with a log link. **d**, Weighted poly(A) tail size distributions calculated across 3504 mRNAs with at least 50 reads in each FLEP-seq2 library from rosette leaves of WT (grey) and *ccr4a/b* (blue). Each dot shows the frequency (in %) of a specific poly(A) tail size (in nt) in one of three biological replicates. The border of the colored area corresponds to the mean of three replicates. The grey bar indicates parts of the distribution that are significantly different between WT and mutant profiles assessed using a tail-length–resolved linear modeling approach. **e**, Violin plots showing the repartition of prominent peaks detected in the individual poly(A) tail size profiles of 1584 mRNAs supported by at least 150 reads in each library. The red line indicates the size of a two-PABP Peak. **f**, Boxplot showing the position of two-PABP Peak for mRNAs with >150 reads and for which a local maximum between 35-60 As is detected in the poly(A) tail size profiles. Left panel, the number of mRNAs with a two-PABP Peak is indicated for each library. The right panel shows the 70 mRNAs detected in all replicates of both WT and *ccr4a/b*. Differences in peak positions were tested using a linear model or linear mixed-effect model for the left and the right panel, respectively. **g**, Boxplot showing the size of one-PABP Peak for the mRNAs with >150 reads and that possess a local maximum between 10-35 As in their poly(A) tail size profiles. Differences in peaks sizes were tested using a linear mixed-effect model. ***, significantly different from WT (p-value < 0.001). Details for statistical analyses are shown in Supplementary Table 4.

**Fig. 5.**
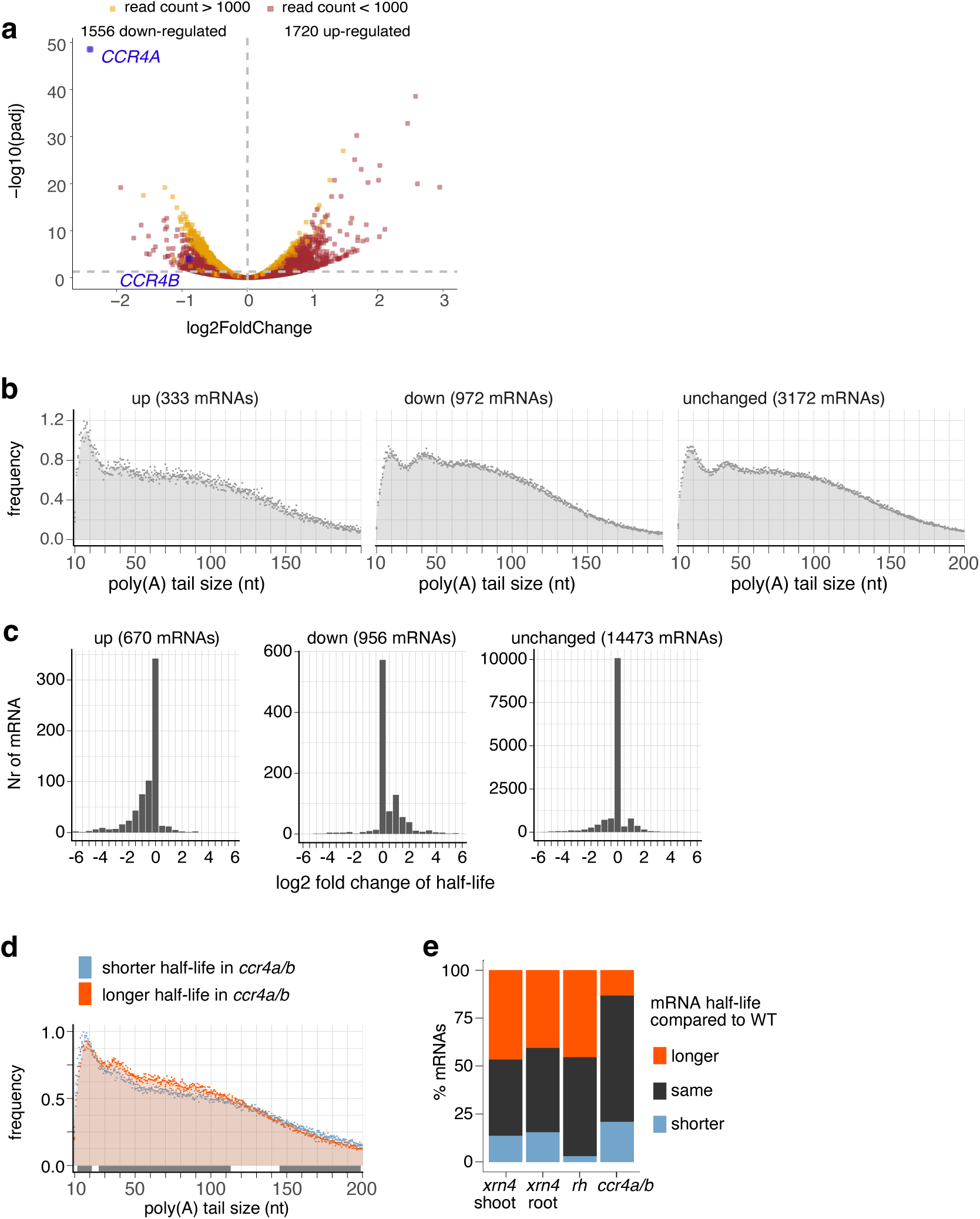
Loss of CCR4A/B impacts only a subset of mRNA half-lives. **a**, RNA-seq analysis to identify misregulated genes in 24-day-old *ccr4a/b* plants as compared to WT plants using DESeq2. The volcano plot shows the down- and up-regulated genes in *ccr4a/b* as compared to WT. The dots are colored by abundance: yellow and red for a DESeq2 normalized value of more or less than 1000, respectively. The downregulated *CCR4A/B* genes are indicated in blue. padj, adjusted p-value (DEseq2). **b**, The FLEP-seq2 WT dataset obtained from rosette leaves was split into mRNAs that were up-regulated, down-regulated or unchanged in the DESeq2 analysis shown in a. The plot shows the weighted poly(A) tail size distribution across the mRNAs in each group. The number of mRNAs identified in the FLEP-seq2 datasets is indicated above each panel. Each dot shows the frequency (in %) of a specific poly(A) tail size (in nt) in one of three biological replicates. The border of the grey area corresponds to the mean of three replicates. Details for statistical analyses are shown in Supplementary Table 5. **c**, Barplots showing the log2 FC for the half-life in *ccr4a/b* vs WT seedlings for the mRNAs that were up-regulated, down-regulated or unchanged according to a DESeq2 analysis performed using RNAseq data from WT and *ccr4a/b* seedlings. **d** Weighted poly(A) tail size distributions across the 1184 mRNAs with shorter (blue) and the 1153 mRNAs with longer (orange) half-life in *ccr4a/b* that had at least 50 reads in each FLEP-seq2 library for aerial parts of 11-day-old WT seedlings. Details for statistical analyses are shown in Supplementary Table 5. Note that the decay-rate measurements were performed on 5-day-old seedlings while the FLEP-seq2 data were obtained from aerial parts of 11-day-old seedlings. **e**, The barplot shows the percent of mRNAs that have longer (orange), shorter (black) or identical (blue) half-lives in the indicated samples as compared to WT. The half-live datasets for *ccr4a/b* vs WT were generated in this study. The datasets for *rh* (*rh6/8/12)* vs WT and *xrn4* shoot/root vs WT shoot/root were taken from^26^ and^27^, respectively.

To assess the phenotypic consequences of the *ccr4a/b* mutation, the CRISPR/Cas9-derived line was grown alongside wild-type (WT) plants for six weeks under 12 h light / 12 h darkness conditions. The *ccr4a/b* mutant exhibited smaller rosettes and curled leaves compared with WT plants (Fig. 4b). Image analysis confirmed a significant 31% reduction in median leaf area in *ccr4a/b* relative to WT (Fig. 4c). At that stage, early leaf senescence is also visible on older leaves of *ccr4a/b* (Supplementary Fig. 4a).

To explore the impact of the *ccr4a/b* mutation on mRNA poly(A) profiles, FLEP-seq2 libraries were produced from rosette leaves from 24-day-old plants, a stage at which no obvious morphological differences with WT plants were apparent. Of note, a change in FLEP-seq2 poly(A) profiles reflects a redistribution of tail lengths within transcripts rather than a change in transcript number; absolute abundances were assessed separately by RNA-seq (Fig. 5). The *ccr4a/b* mutation obviously compromised deadenylation as observed by higher proportions of larger poly(A) tails detected by FLEP-seq2 (Fig. 4d), similar to what was previously observed upon knock-out of *CCR4A* alone, or together with *CCR4B* knock-down^23,24^. However, the lack of CCR4A/B had no or little effect on poly(A) tails larger than ∼120 As (Fig. 4d). The most striking effect of the *ccr4a/b* mutation on the gene-weighted poly(A) size distribution is the decrease of the one-PABP Peak amplitude (Fig. 4d; Supplementary Table 4). The dramatic loss of short tails corresponding to one-PABP Peak can be explained by assuming that the deadenylase activity of CCR4A/B is necessary for their production, or because short-tailed mRNAs are more efficiently degraded in absence of CCR4A/B, or both. Analyzing the impact of the *ccr4a/b* mutation on individual mRNAs, we detected the prominent peak in individual poly(A) profiles for the 1584 mRNAs that were supported by at least 150 reads in each replicate of both WT and *ccr4a/b*. This analysis confirmed that, for most mRNA profiles, the position of the prominent peak changed dramatically in *ccr4a/b* (Fig. 4e, Supplementary Fig. 4b). In addition, we observed a slight increase of the position of the two-PABP Peak in *ccr4a/b* as compared to WT (Fig. 4d, e). This shift was confirmed by computing the position of two-PABP Peak for all mRNAs exhibiting a peak within the 35-60 A range (Fig. 4f left panel, Supplementary Table 4). When considering only the 70 mRNAs common to all WT and *ccr4a/b* replicates, the shift of the two-PABP Peak maximum was quantified from 43 to 49 As in WT and in *ccr4a/b*, respectively (Fig. 4f right panel, Supplementary Table 4). Because PABP levels are not affected in *ccr4a/b* (Supplementary Fig. 4c), this shift towards a larger size for the two-PABP Peak likely reflects a reduced efficiency of PABP removal when CCR4A/B are absent. If this hypothesis is correct, a similar shift should be observed for one-PABP Peak in the *ccr4a/b* mutant. We therefore specifically searched all peaks between 10-35 As in the individual profiles of mRNAs with >150 reads, which confirmed that the position of the one-PABP Peak increases in *ccr4a/b* (Fig. 4g, Supplementary Table 4). Due to the general loss of short tails < 35 As in *ccr4a/b*, only 8 mRNAs, for which a one-PABP Peak was detected, were common to all six libraries. For these 8 mRNAs, one-PABP Peak shifted from 21 As in WT to 25 As in *ccr4a/b* (Supplementary Table 4). Altogether, those data indicate that different positions of PABP toeprint maxima may reflect lower or higher deadenylation activity in Arabidopsis.

### Transcriptome-wide poly(A) profiles and decay-rates in *ccr4a/b* are poorly coupled

We then analyzed the poly(A) tail size distributions of mRNAs that are differentially expressed in *ccr4a/b* compared to WT. As expected, *CCR4A* and *CCR4B* were among the most down-regulated genes (Fig. 5a). The most significant Gene Ontology (GO) biological processes associated with the 1556 down-regulated genes were photosynthesis (GO:0015979; Fold enrichment 7.58; FDR 3.10x10^-78^) and protein biosynthetic process (GO:0160307; Fold enrichment 4.05; FDR 2.96 x10^-50^), whereas response to stimulus (GO:0050896; Fold enrichment 1.37; FDR 5.69x10^-18^) and response to stress (GO:0006950; Fold enrichment 1.49; FDR 2.23 x10^-24^) were among the main processes associated with the 1720 up-regulated genes (Supplementary Table 5). These observations are consistent with the reduced growth and early senescence of older *ccr4a/b* plants (Fig. 4b).

The lists of mRNAs up- and down-regulated in *ccr4a/b* were then used to compare their poly(A) profiles in WT plants. Only 333 of the 1720 mRNAs up-regulated in *ccr4a/b* were recovered from the FLEP-seq2 dataset for WT leaves, as compared to 972/1556 for down-regulated mRNAs. These different ratios can be explained by the lower depth of FLEP-seq2 datasets compared to RNA-seq ones, and because the mRNAs up-regulated in *ccr4a/b*, mostly associated to stress responses, are less expressed than the downregulated mRNAs, associated with translation and photosynthesis (Fig. 5a, Supplementary Table 5). Poly(A) profiles from WT rosette leaves for mRNA up-regulated in *ccr4a/b* had shorter tails than down-regulated ones (Fig. 5b; Supplementary Table 5). However, this observation does not necessarily imply a causal link between abundance and CCR4 deadenylase activity. First, those distinctive profiles might just mirror differences in abundance as shown in Fig. 1d. Second, the variation in mRNA accumulation in *ccr4a/b* likely results from a combination of direct and indirect effects. Finally, this variation in mRNA steady-state levels may not be correlated to CCR4-mediated changes in half-lives, as RNA decay can have synergistic and oppositional effects on mRNA abundance^25^. Oppositional and buffering regulation was recently called countercyclical regulation and shown to be widespread in rosette leaves^25^. Similarly, we observed by analyzing decay rates in seedlings that changes in abundance were not mirrored by changes in half-lives between WT and *ccr4a/b*. For example, the up- and down-regulation of mRNAs in *ccr4a/b* was not explained by increased or decreased half-lives, respectively (Fig. 5c). Moreover, 33% of mRNAs (4732/14473) whose abundance remained constant between WT and in *ccr4a/b* had altered half-lives (Fig. 5c). We then checked for a potential link between decay rate variations and poly(A) profiles, and we used the WT seedlings FLEP-seq2 dataset to draw the poly(A) profiles of mRNAs with affected decay-rates in *ccr4a/b* seedlings. The poly(A) profiles of mRNAs with shorter or longer half-lives in *ccr4a/b* were slightly different in WT, with an accumulation of shorter poly(A) tails for mRNAs with shorter half-lives in *ccr4a/b* and a slightly higher proportion of longer poly(A) tails for stabilized mRNAs (Fig. 5d). However, those differences may just reflect different abundances as shown in Fig. 1d. In fact, the loss of CCR4A/B had only a minor global effect on decay rates when compared with other RNA decay mutants. Those mutants include those lacking the 5’-3’ exoribonuclease XRN4 or the RNA helicases RH6, RH8, and RH12, the three Arabidopsis homologs of the translation inhibitors/decapping activators DHH1/DDX6 in yeast and mammals, respectively^26,27^ (Fig. 5e). The loss of CCR4A/B stabilized only 13% of mRNAs, while 66% and 21% had unchanged or shorter half-lives, whereas in *xrn4 or rh6/8/12*, more than 40% of all mRNAs had longer half-lives. Therefore, even though CCR4A/B loss deeply reshapes poly(A) profiles, only a minority of transcripts are stabilized. This suggests that poly(A) shortening by CCR4A/B is not rate-limiting for the decay of most mRNAs in Arabidopsis. Alternative mechanisms triggering decapping can likely compensate for impaired deadenylation in *ccr4a/b*.

### Decay factors differentially impact mRNA poly(A) profiles

To determine how other key mRNA decay factors influence poly(A) tail size in Arabidopsis, we produced FLEP-seq2 poly(A) profiles from rosette leaves from 24-day-old plants mutated in several mRNA decay components: the cytosolic 5′-3′ exoribonuclease XRN4; the mRNA-uridylating TUTase URT1; the LSM1 component of the cytoplasmic LSM1-7 complex; and the decapping activator and translation repressor DCP5, the ortholog of Scd6 and LSM14A in baker’s yeast and human cells, respectively. Because PABPs are expected to shape poly(A) tail size distributions, we also analyzed a *pab2-1 pab4-1* double mutant (hereafter named *pab2/4*), in which two of the three PABPs expressed in vegetative tissues are inactivated. As we used nanopore sequencing with both R9 and R10 chemistry, we confirmed that very similar poly(A) tail length distributions were obtained using both chemistries with the corresponding analytical pipelines (Supplementary Fig. 5a-d).

Four main types of alterations were identified in poly(A) tail profiles among these mutants. First, *pab2/4* caused a pronounced global increase in poly(A) tail length, accompanied by a marked depletion of short tails potentially bound by a single PABP (Fig. 6a, b). In WT, 40 and 35 % of 1353 mRNAs (supported by >150 reads in both WT and *pab2/4* datasets) had profiles with a first peak corresponding to one-PABP Peak or two-PABP Peak, respectively (Fig. 6c). In *pab2/4*, only 6% of all mRNAs had a peak below 35 As and 65% had no detectable peak below 60 As, indicating that depletion of PAB2 and PAB4 results in a drastic elongation of poly(A) tails for nearly all mRNAs. This observation is consistent with the destabilization of short-tailed mRNAs when PABP availability becomes limiting, or with PABP promoting CCR4 recruitment, as previously reported for other organisms^11,28,29^.

**Fig. 6.**
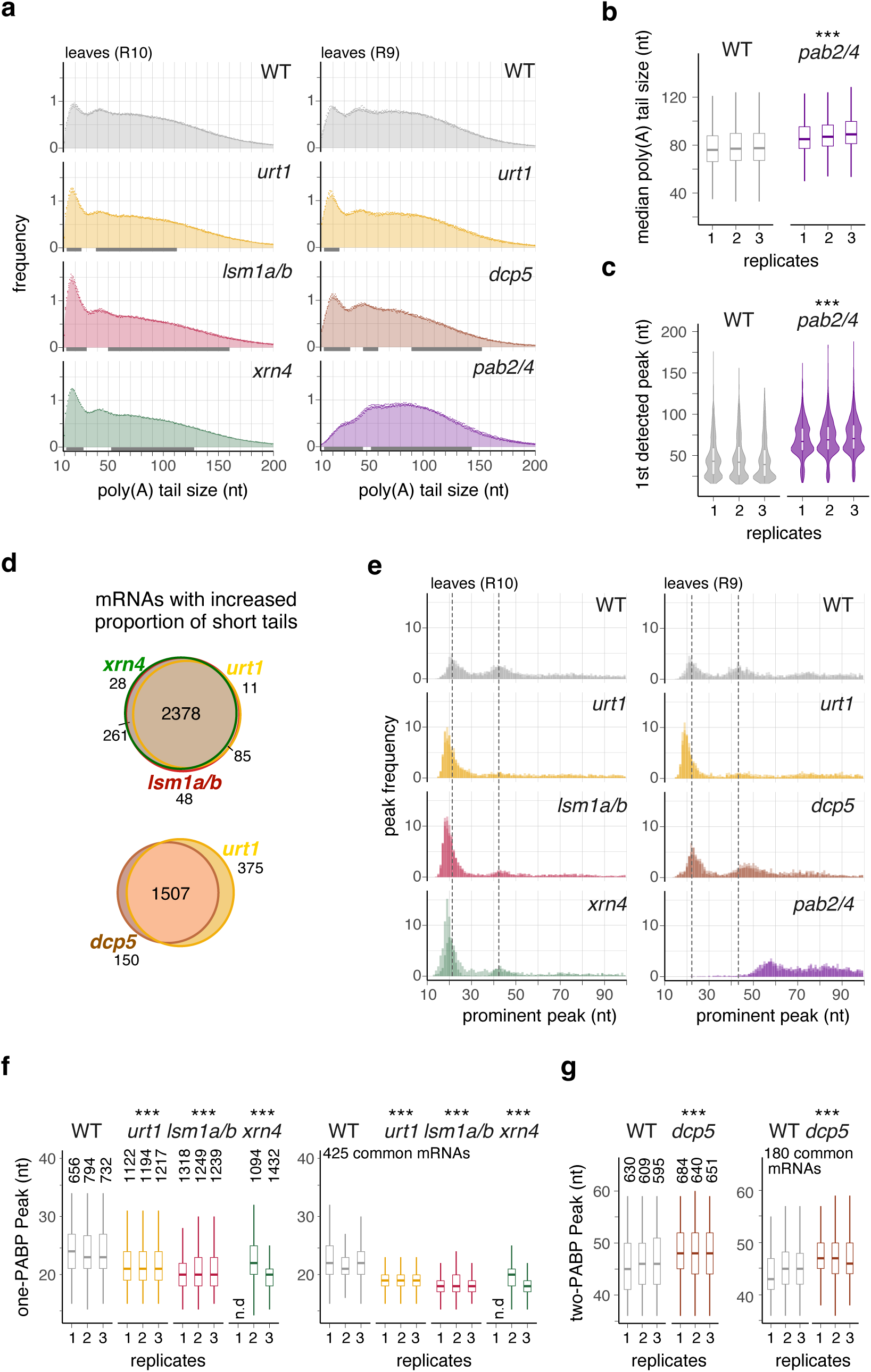
Impaired degradation results in accumulation of short-tailed mRNAs. **a**, Weighted poly(A) tail size distributions in different mRNA decay mutants. The FLEP-seq2 datasets analyzed with Oxford Nanopore R10 and R9 comprised 2885 and 2397 common mRNAs with ≥ 50 reads in each of triplicate libraries, respectively. Each dot shows the frequency (in %) of a specific poly(A) tail size (in nt) in one replicate. The border of the colored area shows the mean of three biological replicates. The grey bar indicates parts of the distribution that are significantly different between mutant and the corresponding WT profiles assessed using a tail-length–resolved linear modeling approach**. b**, Boxplot showing the median poly(A) tail sizes for the 3029 mRNAs that had ≥ 50 reads in each of three biological replicates of WT and *pab2/4*. Significant differences were assessed using a linear mixed-effect model. **c**, Violin plots showing the repartition of the first detected peaks in the poly(A) size density estimation of 1353 mRNAs with ≥ 150 reads in each of the three replicates of WT and *pab2/4*. Significant differences were assessed using a linear mixed-effect model**. d**, Venn diagrams showing the number of mRNAs with increased percentage (mean of 3 biological replicates) of poly(A) tails < 30 As in the indicated genotypes as compared to their respective WT control datasets. **e**, Repartition of prominent peaks detected in the poly(A) size profiles for the 1627 and 1066 individual mRNAs that were supported by at least 150 reads in each library of the R10 or R9 rosette leaf datasets, respectively. The three replicates are shown by superimposed bars of equal opacity. **f**, Boxplot showing the position of one-PABP Peak for mRNAs with >150 reads and for which a local maximum between 10-35 As is detected in the poly(A) tail size profiles. Left panel, the number of mRNAs with a one-PABP Peak is indicated for each library. The panel on the right shows the 425 mRNAs common between all libraries of WT, *urt1*, *lsm1a/b* and *xrn4*. Differences in peak positions were tested using a linear model or linear mixed-effect model for the left and the right panel, respectively. n.d., not determined. **g**, Boxplot showing the size of two-PABP Peak for mRNAs with >150 reads and for which a local maximum between 35-60 As is detected in the poly(A) tail size profiles. Left panel, the number of mRNAs with a two-PABP Peak is indicated for each library. The right panel shows the 180 mRNAs detected in all replicates of both WT and *dcp5*. Differences in peak positions were tested using a linear model or linear mixed-effect model for the left and the right panel, respectively. ***, significantly different from WT (p-value < 0.001). Details for statistical analyses are shown in Supplementary Table 6.

Second, a significant accumulation of short-tailed mRNAs with a one-PABP Peak was observed in *urt1-1*, *lsm1a lsm1b (lsm1a/b)* and *xrn4-3* (Fig. 6a, d; Supplementary Fig. 5e). This increase is likely a consequence of compromising the decapping step in *urt1-1* and *lsm1a/b,* or of impeding the elimination of decapped mRNAs in *xrn4-3*. This increase in one-PABP Peak amplitude, detected by FLEP-seq2 in rosette leaves (Fig. 6a; Supplementary Table 6), parallels our previous observation in *urt1-1* flowers using direct RNA sequencing^30^. By contrast, the *dcp5-1* hypomorphic mutation had only a marginal effect on one-PABP Peak amplitude. Nonetheless, when mRNAs with increased proportions of short tails (<30 As) were quantified relative to WT, shared transcripts were affected in *xrn4*, *urt1*, *lsm1a/b* and *dcp5-1* (Fig. 6d). This suggests that although the hypomorphic *dcp5-1* allele induces a general accumulation of mRNAs with short tails, the effect remains limited, consistent with a mild impairment of decapping activity or elimination of decapped transcripts compared to the more severe *lsm1a/b* mutation.

Third, in addition to its amplitude, the position of the one-PABP Peak was also modified in the RNA decay mutants *urt1-1*, *lsm1a/b* and *xrn4-3*. This shift towards slightly shorter poly(A) tails is visible in both the weighted distributions (Fig. 6a) and in the repartition of the prominent peaks (Fig. 6e). In addition, we observed an average shift of minus 3 As in the position of one-PABP Peak in each of these mutants as compared to WT (Fig. 6f). A likely interpretation is that delaying decapping or the elimination of decapped transcripts allows more time for these mRNAs to be deadenylated.

Fourth, the repartition of the prominent peaks revealed a unique pattern in *dcp5-1*. Although mRNAs in *urt1-1*, *lsm1a/b*, and *xrn4-3* gained short tails resulting in a much higher proportion of mRNAs with a prominent one-PABP Peak, the repartition of transcripts with prominent one-PABP Peak or prominent two-PABP Peak remained largely unchanged in *dcp5-1* (Fig. 6e, Supplementary Fig. 5e). Yet, the position of two-PABP Peak seemed to shift towards slightly longer tails in *dcp5-1* as compared to WT (Fig. 6e). We therefore compared the position of any two-PABP Peak detected between 35 and 60 As for the mRNAs with >150 reads in WT and *dcp5-1*. This gene-to-gene comparison revealed a subtle, yet statistically significant, shift of two-PABP Peak with +2 As in *dcp5-1* versus WT (Fig. 6g, Supplementary Table 6).

We then tested whether this subtle shift also occurred in mutants affecting the DCP5-interacting RNA helicases, RH6/8/12. Because the *rh6/8/12* triple mutant has constitutive immune activation, and consequently exhibits severe growth inhibition and infertility^26^ (Fig. 7a, b), we implemented two genetic suppressors with additive rescuing effects: ectopic expression of the *Pseudomonas putida NahG* gene (encoding salicylate hydroxylase that converts salicylic acid into catechol^31^) and overexpression of the *Landsberg erecta SOV* gene (SOV ^L.er.^) to complement the impaired *SOV* allele of the Col-0 accession^32^. Yet, the rescue was partial and the phenotype of rosette leaves remained affected in *rh6/8/12* SOV^L.er.^ NahG (*rh*SN) as compared to WT (Col-0) and SOV^L.er.^ NahG (SN) (Fig. 7a). To minimize indirect effects due to this phenotypic alteration, we analyzed FLEP-seq2 libraries of 7-day-old seedlings which were less affected (Fig. 7b, c). Of note, the weighted profiles and the prominent peak repartition of WT and SN seedlings were similar, indicating that the transgenes themselves do not affect poly(A) tail size (Fig. 7c). Interestingly, the shift of the two-PABP Peak towards longer tails that we observed in *dcp5-1* was also present in *rh*SN (Fig. 7c, d, e; Supplementary Table 7). The molecular mechanisms underlying this shift remain unknown at present. Yet, because a shift of two-PABP Peak was also detected in the *ccr4a/b* mutant (Fig. 4e-f, Supplementary Fig. 4b), it is possible that deadenylation is less efficient in mutants lacking DCP5, RH6, RH8 and RH12, a defect not observed in *urt1-1*, *xrn4-3* or *lsm1a/b* mutants. Importantly, a two-PABP Peak shift of at least +2 As is observed only for a subset of the mRNAs that we could individually test in *dcp5-1* (92/180), rhSN (64/107) and *ccr4a/b* (55/70), indicating that the mutations differentially affect the poly(A) profiles of individual mRNAs (Supplementary Table 4, 6 and 7).

**Fig. 7.**
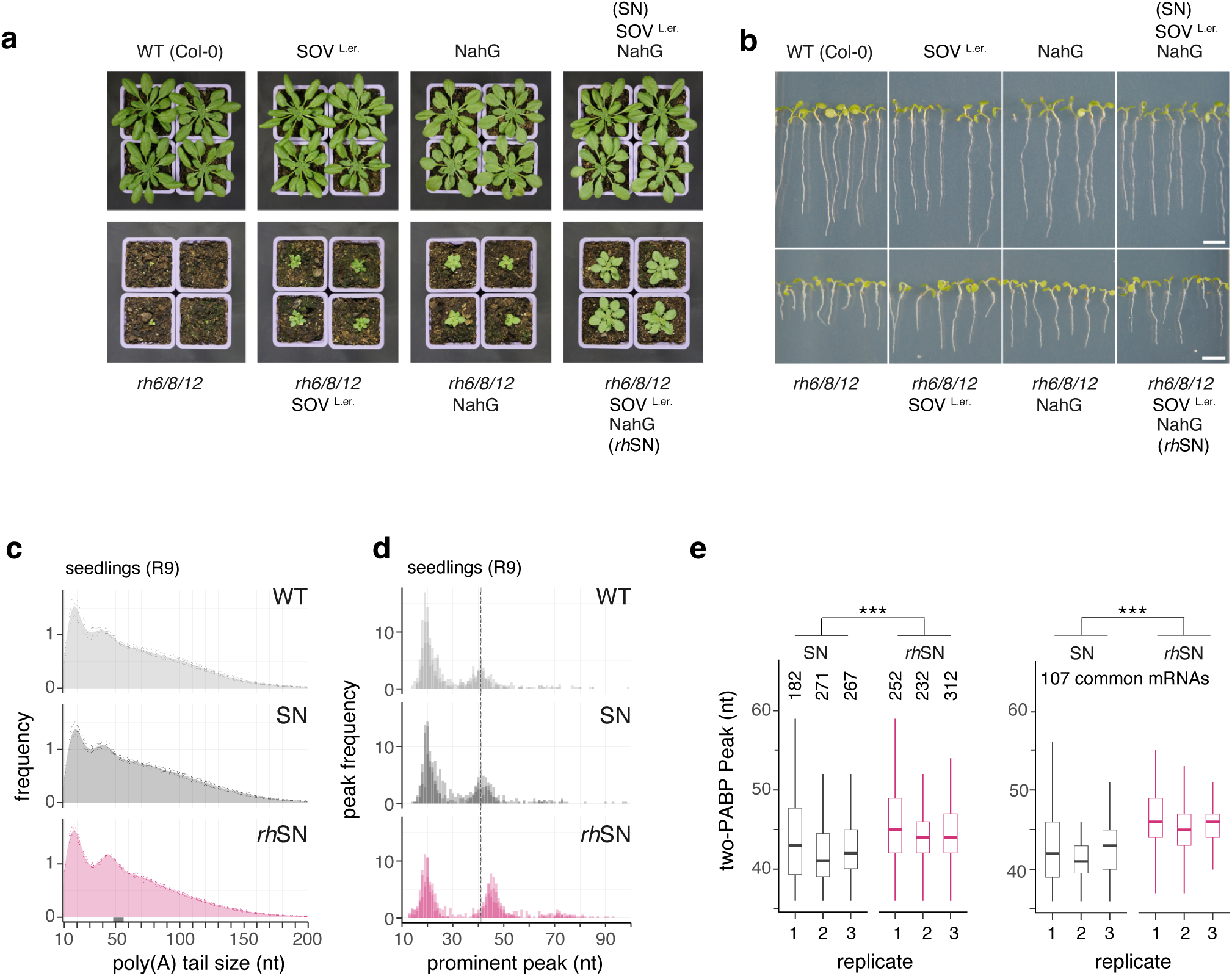
Loss of the RNA helicases RH6, 8 and 12 affects the position of the second PABP toeprint. **a**, **b**, Phenotypes of *rh6/8/12* mutants at two developmental stages: 35-day-old plants (a) and 7-day-old seedlings (b). WT, wild-type (Col-0 accession); *rh6/8/12,* triple mutant lacking the RNA helicases RH6, RH8 and RH12; SOV*^L.er.^*, ectopic expression of the active SOV from the accession *Landsberg erecta (Ler);* NahG, ectopic expression of *NahG* (encoding salicylate hydroxylase) from *Pseudomonas putida.* SN, plant expressing *SOV^L.er.^* and NahG in the Col-0 background; rhSN plant expressing *SOV^L.er.^* and NahG in the *rh6/8/12* triple mutant background. **c**, Weighted poly(A) size distribution of 1010 mRNAs with ≥ 50 reads in each of three biological replicates of FLEP-seq2 libraries of seedlings of WT, *SOV^L.er.^* NahG (SN) and *rh6/8/12 SOV^L.er.^* NahG (*rh*SN) genotypes. Each dot shows the frequency (in %) of a specific poly(A) tail size (in nt) in one replicate. The border of the colored area shows the mean of three biological replicates. The grey bar indicates the part of the distribution that is significantly different between SN and rhSN profiles assessed using a tail-length–resolved linear modeling approach**. d**, Repartition of prominent peaks detected in the poly(A) size density estimation for 348 individual mRNAs that were supported by at least 150 reads in each library of the WT, SN and *rh*SN seedling FLEP-seq2 datasets. **e** Boxplot showing the size of two-PABP Peak for mRNAs with >150 reads and for which a local maximum between 35-60 As is detected in the poly(A) tail size profiles. Left panel, the number of mRNAs with a two-PABP Peak is indicated for each library. The right panel shows the 107 mRNAs detected in all replicates of both SN and *rh*SN. Differences in peak positions were tested using a linear model or linear mixed-effect model for the left and the right panel, respectively. ***, p-value < 0.001. Details for statistical analyses are shown in Supplementary Table 7.

Altogether our data reveal how general decay factors impact and shape poly(A) profiles. Although all factors investigated here affect the majority if not all mRNAs, the extent of their action varies specifically between mRNAs and this contributes to the sustained diversity of individual mRNA poly(A) tail profiles.

### CCR4 prevents the uridylation of long poly(A) tails

Beyond poly(A) tail length profiling, we recently showed that FLEP-seq2 data can also be leveraged to investigate mRNA uridylation^10^. As expected, uridylated poly(A) tails in WT plants were typically short with a median poly(A) size of mostly below 30 As and a single peak in the poly(A) size distribution around 14-15 As (Fig. 8a, c, d; Supplementary Fig. 6a). As previously described, uridylation was markedly reduced in the *urt1-1* mutant (Fig. 8b; Supplementary Fig. 6b; Supplementary Table 8) and we recently showed that the residual uridylation catalyzed in absence of URT1 is mostly catalyzed by another TUTase, HEN1 SUPPRESSOR 1 (HESO1)^10^. By contrast, both gene-specific and global uridylation rates were increased in *lsm1a/b* and *xrn4-3* mutants (Fig. 8b, Supplementary Fig. 6b), consistent with the idea that delaying decapping or the removal of decapped transcripts leads to the accumulation of uridylated mRNAs. A further consequence of impaired RNA degradation was that longer oligo(U) additions were detected in both *lsm1a/b* and *xrn4-3* (Supplementary Fig. 6c). Strikingly, a distinct pattern was observed in the *pab2/4* mutant, where poly(A) tails that underwent uridylation were substantially longer, exceeding 100 As, and the overall uridylation rate was increased (Fig. 8a-c; Supplementary Fig. 6b). These observations are consistent with the notion that PABP binding inhibits uridylation, as proposed for human cells^11,29,33,34^ and observed in *in vitro* assays in which Arabidopsis PAB2 and URT1 compete for the same RNA substrate^35^. In *pab2/4,* the first peak in the size distribution of uridylated A-tails was at 20 As (Fig. 8c), 5 As larger than in WT. Whether this increase reflects the low level of the remaining PAB8 or its specific contribution remains to be investigated. Alternative explanations exist, including that PABP shortage could favor the binding of an unknown factor or impair deadenylation.

**Fig. 8.**
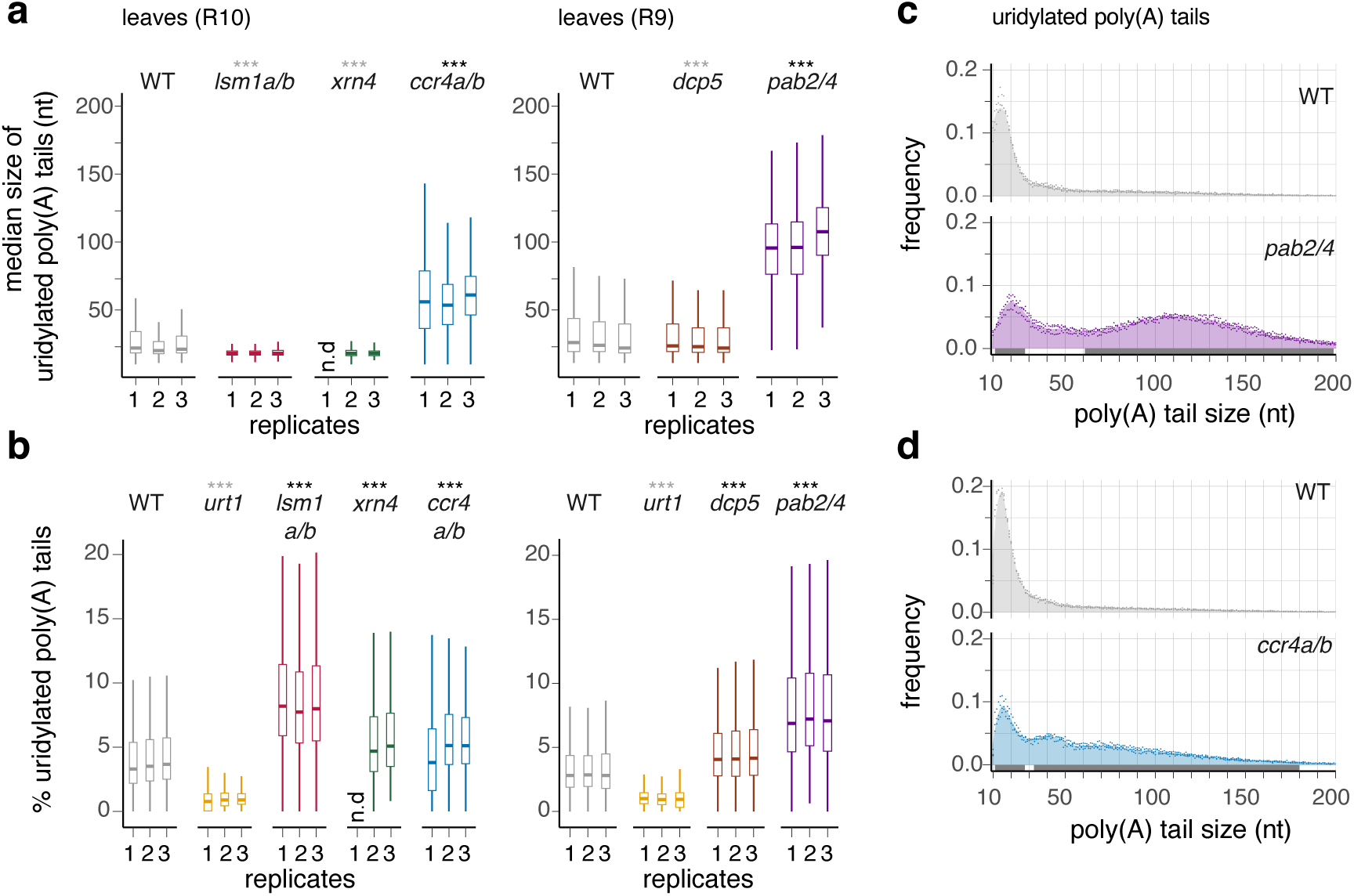
Large poly(A) tails can be uridylated in absence of CCR4A/B or PAB2/4. **a**, Median sizes of uridylated poly(A) tails for the 2885 and 2397 mRNAs supported by ≥ 50 reads in each library of R10 (left) and R9 (right) datasets, respectively. The WT and mutant genotypes are indicated at the top. The samples that have significantly larger or shorter uridylated poly(A) tails as compared to WT are marked by *** in black or grey, respectively (p-value < 0.001, linear mixed-effect model). **b**, Percent of reads with uridylated poly(A) tails per mRNA detected in each library of R10 (left) and R9 (right) datasets, respectively. The WT and mutant genotypes are indicated at the top. The samples with significantly higher or lower uridylation rates than WT are marked by *** in black or grey, respectively (p-value < 0.001, linear mixed-effect model). n.d., not determined. **c**, Weighted size distribution of uridylated poly(A) tails in WT and *pab2/4* (R9). **d**, Weighted size distribution of uridylated poly(A) tails in WT and *ccr4a/b* (R10). Each dot shows the frequency (in %) of a specific poly(A) tail size (in nt) in one replicate. The border of the colored area shows the mean of three biological replicates. The grey bar indicates parts of the distribution that are significantly different between mutant and the corresponding WT profiles assessed using a tail-length–resolved linear modeling approach. Details for statistical analyses are shown in Supplementary Table 8.

Collectively, these results confirm and extend previous findings: PABPs prevent premature uridylation of mRNAs, whereas blocking decapping or RNA degradation results in increased uridylation rate and in the accumulation of mRNAs with short poly(A) tails. Because this population of short-tailed mRNAs, which are prime substrates of the TUTase URT1, was markedly reduced in *ccr4a/b*, we expected a decreased uridylation rate. Surprisingly, no such reduction was observed (Fig. 8b; Supplementary Fig. 6b). Instead, uridylated poly(A) tails median size increased from 21 to > 50 As in the *ccr4a/b* mutant (Fig. 8a), and the size distribution revealed two clearly visible peaks, compatible with toeprints of one and two PABPs (Fig. 8d). These observations have two important implications. First, long poly(A) tails can undergo uridylation *in vivo* despite WT levels of PABPs in *ccr4a/b* (Supplementary Fig. 4c). Thus, although PABP impedes uridylation, it cannot completely prevent it *in vivo*. Second, long uridylated poly(A) tails become detectable only in the absence of CCR4A/B. It is possible that long poly(A) tails are not accessible by URT1 when CCR4A/B are present. Alternatively, CCR4A/B can remove uridines added by URT1 on long poly(A) tails. This latter hypothesis is coherent with the fact that deadenylases from diverse organisms, including Arabidopsis, have been shown to remove uridines, albeit less efficiently than adenosines^36–38^. In any case, our data expose a new role for CCR4 in preventing the accumulation of long uridylated poly(A) tails.

### Antagonistic effects of uridylation and deadenylation shape poly(A) tail profiles

Our results revealed that the absence of URT1 or CCR4 had opposite effects on poly(A) tail length: loss of URT1 led to the accumulation of mRNAs with shorter poly(A) tails compared with WT, whereas loss of CCR4 resulted in longer tails. These findings are coherent with the idea that mRNA poly(A) tail length distributions are shaped, at least in part, by an equilibrium between URT1 and CCR4 functions. If this equilibrium exists, overexpressing one component should alter the balance and thereby modify poly(A) tail profiles. To test this hypothesis, we analyzed poly(A) tail length distributions in rosette leaves of plants overexpressing URT1 (URT1ox) (Supplementary Fig. 7a). URT1 overexpression led to a global increase in mRNA uridylation rates as expected (Fig. 9a). In addition, overexpressing URT1 increased the size of uridylated poly(A) tails (Fig. 9b-c). Thus, URT1ox resembled to some extent the lack of CCR4A/B (Fig. 8b, d, 9c, d). Importantly, overexpression not only altered the size of uridylated poly(A) tails but also the size distribution of non-uridylated A-tails: as compared to WT, the profile of unmodified poly(A) tails showed a clear reduction of one-PABP Peak amplitude (Fig. 9e). These results show that both uridylated and non-uridylated mRNA poly(A) profiles can be modulated by adjusting URT1 expression levels in plants expressing native amounts of PABPs and CCR4A/B. In URT1ox plants, 79% of the 2762 mRNAs with at least 50 reads had fewer tails < 30 As (Fig. 9f) and, thus fewer mRNAs with a prominent one-PABP Peak (Supplementary Fig. 7c, d). Of note, most of these mRNAs also lost short tails in *ccr4a/b* (Fig. 9f). Finally, another observation common to URT1ox and *ccr4a/b* is the slight but significant shift of one-PABP Peak towards longer tails (Fig. 9g, Supplementary Table 9). Therefore, URT1 overexpression phenocopied to some extent the *ccr4a/b* mutation with respect to poly(A) tail length distribution. This prompted us to examine the combined effect of disrupting both pathways. Interestingly, simultaneous loss of CCR4A/B and URT1 partially restored the WT-like poly(A) tail length distribution (Fig. 10a, b; Supplementary Fig. 8). In particular, the vast majority of mRNAs that lose short tails (<30 As) in *ccr4a/b* regain short tails in *urt1-1 ccr4a/b* (Fig. 10c; Supplementary Table 10). We propose that short poly(A) mRNAs are likely stabilized by the lack of URT1 in the *ccr4a/b* background, thereby partially compensating for the molecular defects caused by the absence of CCR4A/B.

**Fig. 9.**
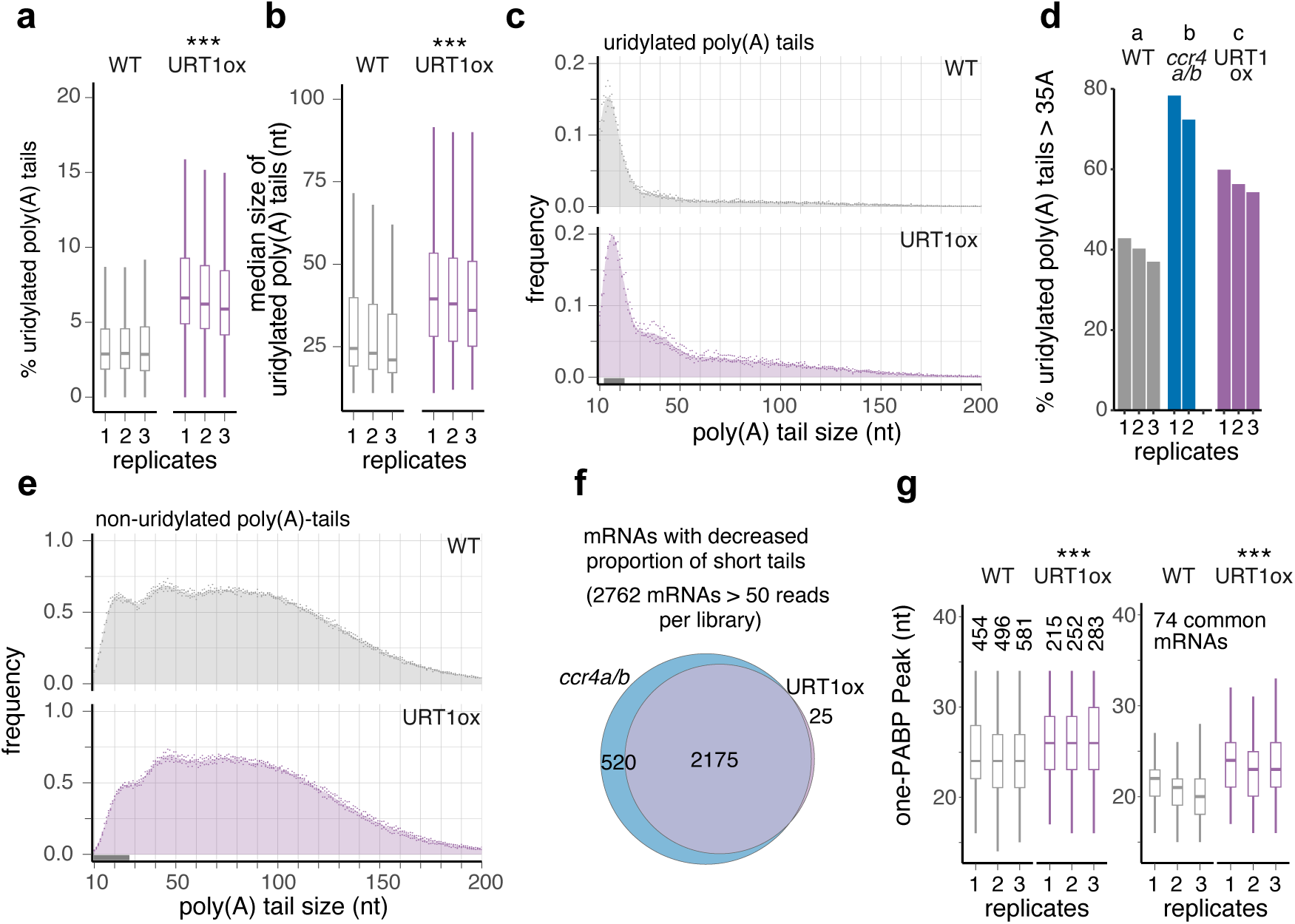
The size of both uridylated and non-uridylated poly(A) tails is increased upon overexpression of URT1. The plots shown in a-c and e were calculated across 2808 mRNAs detected with ≥ 50 reads in each library of WT and the URT1 overexpressing line (URT1ox). The plots shown in d and f were calculated from 2762 mRNAs that had ≥ 50 reads in each library including two replicates of *ccr4a/b* analyzed in the same run. **a**, Percent of reads with uridylated poly(A) tails. Percentage differences were assessed using a linear mixed-effects model on arcsine-square root transformed percentages. **b**, Median size of uridylated poly(A) tails. Median size differences were assessed using linear mixed-effects model. **c**, Weighted size distribution for uridylated poly(A) tails. Each dot shows the frequency (in %) of a specific poly(A) tail size (in nt) in one replicate. The border of the colored area shows the mean of three biological replicates. The grey bar indicates the part of the distribution that is significantly different between URT1ox and WT profiles assessed using a tail-length–resolved linear modeling approach. **d**, Bar plot showing the proportion of uridylated tails longer than 35 As in percent of all uridylated tails. Samples that are different from each other are indicated by different letters (p-value < 0.001, linear model on arcsine-square root transformed percentages). **e**, Weighted size distribution for non-uridylated poly(A) tails. Legend as in c. **f**, Venn diagram illustrating the number of mRNAs with reduced proportions of short tails < 30 As in *ccr4a/b* and URT1ox as compared to WT. **g**, Boxplot showing the size of one-PABP Peak for mRNAs with >150 reads and for which a local maximum between 10-35 As is detected in the poly(A) tail size profiles. Left panel, the number of mRNAs with a one-PABP Peak is indicated for each library. The right panel shows the 74 mRNAs detected in all replicates of both WT and URT1ox. Differences in peak positions were tested using a linear model or linear mixed-effect model for the left and the right panel, respectively. ***, significantly different from WT (p-value < 0.001). Details for statistical analyses are shown in Supplementary Table 9.

**Fig. 10.**
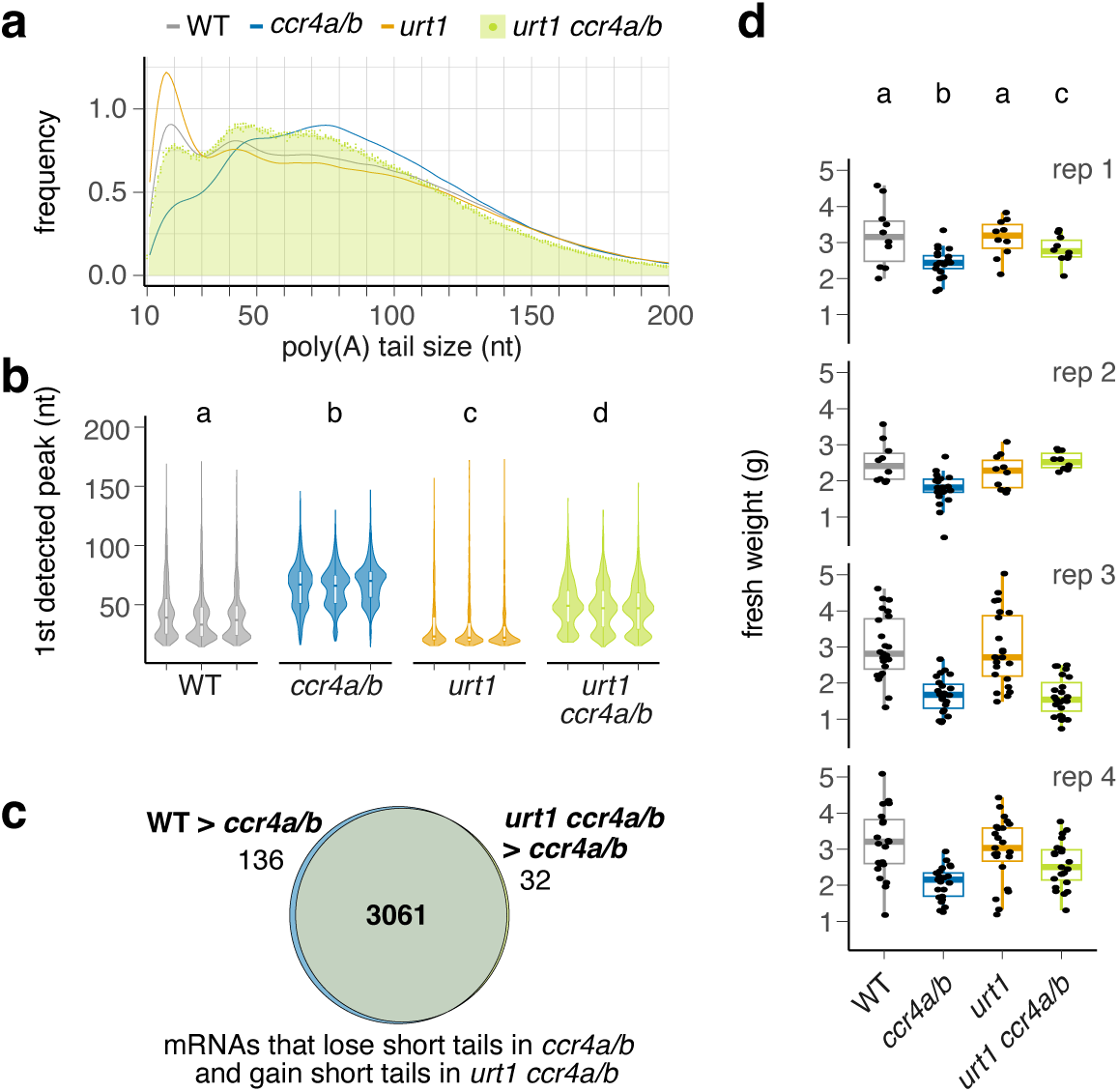
Antagonistic effects of *urt1* and *ccr4a/b* mutations. **a**, Weighted poly(A) tail size distribution across the 3261 mRNAs with ≥ 50 reads in each of the triplicate libraries for WT, *ccr4a/b*, *urt1* and *urt1 ccr4a/b* rosette leaves. Only mean profiles are recalled for WT, *ccr4a/b*, *urt1*. For *urt1 ccr4a/b*, each dot shows the frequency (in %) of a specific poly(A) tail size (in nt) in one replicate. The border of the colored area shows the mean of three biological replicates. **b**, Violin plots showing the repartition of the first detectable peaks in the poly(A) size density estimation for the 1474 individual mRNAs that were supported by at least 150 reads in each library. Letters indicate significantly different values (p-value < 0.001, linear mixed-effects model). **c**, Venn diagram showing the number of mRNAs with decreased proportion of short tails (< 30 As) in *ccr4a/b* as compared to WT in blue, and the number of mRNAs with increased proportion of short tails in *urt1 ccr4a/b* as compared to the *ccr4a/b* single mutant in green. **d**, Boxplots showing the fresh weight of the aerial parts of 6-week-old plants of the indicated genotypes. Four independent biological replicates are shown. Letters indicate significantly different values (p-value < 0.001, gamma generalized linear mixed-effects model with a log link). Details for statistical analyses are shown in Supplementary Table 10.

To test for a phenotypic impact of this partial complementation, we investigated whether the rosette phenotype detected for *ccr4a/b* plants under 12h light / 12h darkness conditions was modified by the *urt1* mutation. Fresh weight of six-week-old rosette were compared between WT, *urt1-1*, *ccr4a/b* and *urt1-1 ccr4a/b* plants. In line with the poly(A) profiles, a slight, yet statistically significant (Supplementary Table 10), gain of fresh weight was observed in *urt1-1 ccr4a/b* as compared with *ccr4a/b* plants (Fig. 10d).

Collectively, these findings reveal that uridylation and deadenylation exert antagonistic influences on mRNA poly(A) tail length in Arabidopsis. While CCR4A/B-mediated deadenylation shortens poly(A) tails, URT1-dependent uridylation counteracts this process. This establishes uridylation as a previously unrecognized mechanism contributing to the dynamic regulation of poly(A) tail length homeostasis in plants.

### The minimal mechanistic model polyADS reproduces polyadenylation profiles

Our results revealed that CCR4A/B-mediated deadenylation, URT1-dependent uridylation, PABP binding and the activities of factors involved in decapping shape mRNA poly(A) tail distribution. However, it remains unclear whether these processes are mostly sufficient to explain the observed profile diversity, or additional yet-to-be-identified factors are required. To address this question and measure the relative contribution of each poly(A) shaping process, we developed a mathematical model (Fig. 11a). polyADS (PolyA tail Distribution Statistics) describes the steady-state poly(A) tail length distribution of a population of mRNAs as a function of a small number of biologically interpretable parameters representing the functional impact of the molecular participants in poly(A) shaping as established above (Fig. 11a). polyADS tracks two populations of mRNAs for each poly(A) tail length *n*: mRNAs actively undergoing deadenylation (state *F_n_*), and mRNAs committed to degradation following decapping initiation (state *G_n_*). mRNAs enter the system at a production rate *q*, distributed across tail lengths according to a negative binomial distribution whose mean, *λ*, is the mean poly(A) size at entry into the cytoplasm, reflecting the range of nascent poly(A) tail lengths observed *in vivo* (entry flux *qλ_n_* at poly(A) tail length *n*). From state *F_n_*, an mRNA can either lose a single adenosine and transition to *F_n_*_−1_ at rate *p_n_*, or enter the decapping queue at rate *κ_n_*. Once committed to degradation (state *G_n_*), mRNAs are eliminated at a fixed rate *d* = 1− *de*, where *de* can be interpreted as a delay between decapping initiation and complete mRNA elimination (Fig. 11a). The total number of mRNAs of length *n* at steady state is thus *F_n_* + *G_n_*, and the model is solved analytically by setting all time derivatives to zero (see Material and methods).

**Fig. 11.**
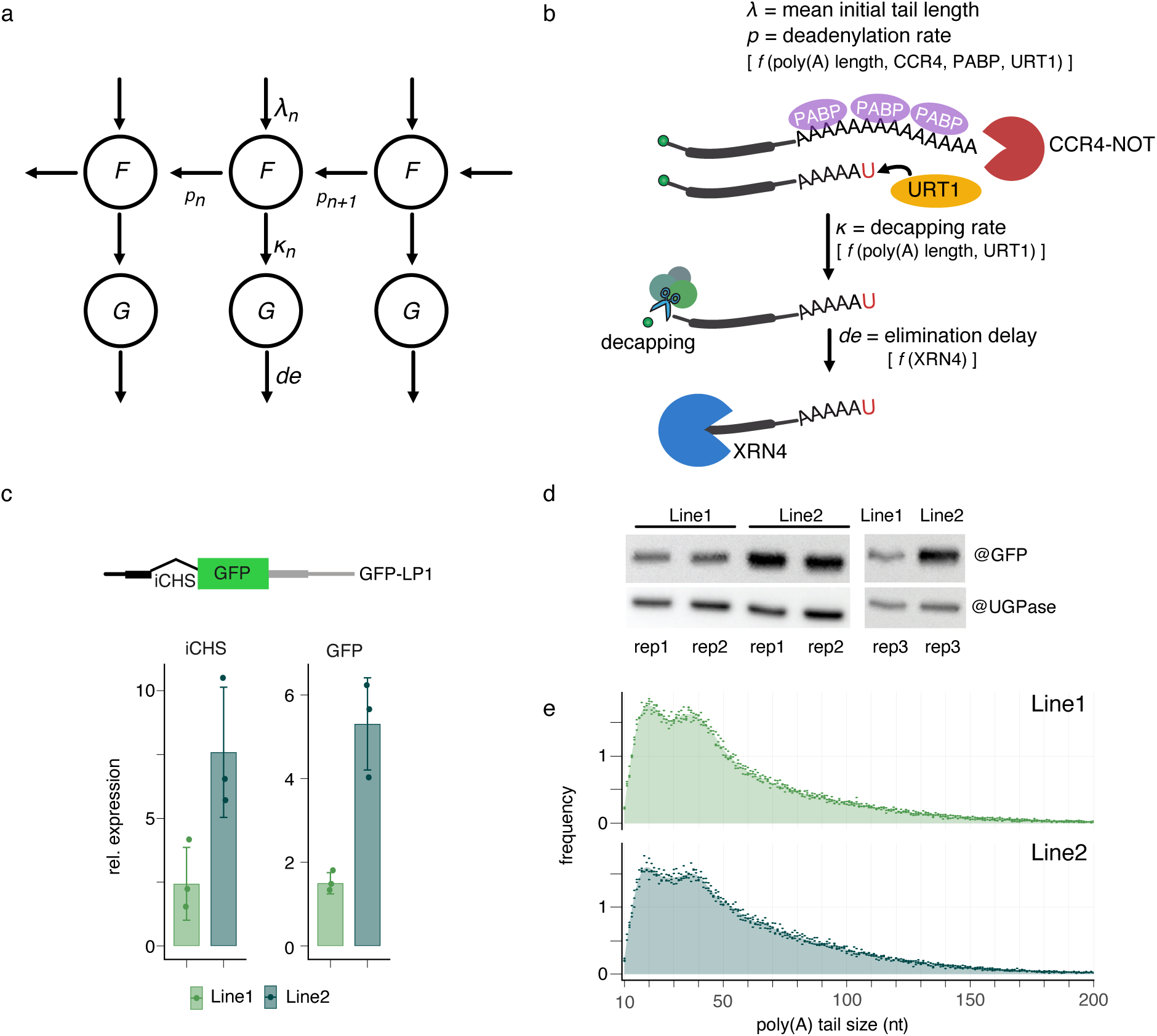
Description of the polyADS model. **a**, Schematic of the Ordinary Differential Equation (ODE)-based model. At each poly(A) length *n*, the abundance of molecules carrying a tail of length *n* in the cytoplasm (*F_n_*) is governed by four competing fluxes: production from longer tails via CCR4-NOT-mediated deadenylation (rate *p_n_*_+1_), loss to the next shorter class (rate *p_n_*), decapping-dependent entry into the decay intermediate pool (*G_n_*; rate *κ_n_*), and net synthesis (flux *qλ_n_*). The decay intermediate pool is depleted by XRN4-mediated 5′-3′ degradation (rate 1 − *de*). Transitions are modulated by PABP occupancy at three binding sites, which attenuates CCR4-NOT activity at tails of approximately 20, 45, and 70 nt. **b** Biological interpretation of the model rates and parameters. mRNAs enter the cytoplasm with a mean poly(A) tail length *λ*. The deadenylation rate *p_n_* reflects CCR4-NOT efficiency (*pc4*), increases slightly with tail length, and is slowed by PABP at the toeprint positions (∼20, 45 and 70 nt; binding strengths *ppabp1–3*) and by URT1-mediated uridylation (*pu*). The decapping rate *κ_n_* combines a basal term, maximal for very short tails, with a URT1-dependent term that promotes decapping of oligo(A)-tailed mRNAs; the tail-length range targeted by URT1 shifts with CCR4-NOT activity. Decapped mRNAs are degraded by XRN4 after an elimination delay *de*. **c**, Two transgenic Arabidopsis lines expressing different levels of the same reporter transgene (depicted on the top) were analyzed by RT-qPCR. The bar graph shows the expression of the pre-mRNA still containing the intron of chalcone synthase (iCHS) and the *GFP* mRNA relative to reference genes of similar expression levels. The bars show the mean of three biological replicates which are indicated as dots. The error bar represents the standard deviation. **d**, Western blot showing the levels of GFP in three biological replicates of Line1 and Line2 seedlings. Immunostaining of UDP-glucose pyrophosphorylase (UGPase) was used as a loading control. **e**, Poly(A) size profiles determined by Nano3’RACE of the *GFP-LP1* reporter mRNA in seedlings of Line 1 and Line2. Each dot shows the frequency (in %) of a specific poly(A) tail size (in nt) in one replicate. The border of the colored area shows the mean of three biological replicates.

Our model is deliberately phenomenological and steady-state: it is designed to test whether the four experimentally identified activities can jointly generate the observed diversity of poly(A) profiles, rather than to infer absolute *in vivo* rate constants. It assumes a single major polyadenylation site per transcript and does not explicitly represent translation, subcellular localization, or nuclear tail synthesis beyond the initial length distribution.

Four rates govern the dynamics, one for each step of the model: entry (*qλ_n_*), deadenylation (*p_n_*), decapping (*κ_n_*) and elimination (1 − *de*). These rates depend on a small set of biologically motivated parameters (Fig. 11b). First, the production rate *q* sets the incoming flow of mRNAs, while *λ* sets their mean poly(A) length at entry into the cytoplasm. Second, the deadenylation rate *p_n_* encodes the joint effect of the CCR4-NOT complex activity, PABP binding, and uridylation on the speed of poly(A) shortening. The base deadenylation rate, set by the CCR4-NOT efficiency *pc4*, is modulated upward for longer tails, consistent with CCR4 processivity, and is reduced at tail lengths corresponding to PABP toeprint positions (binding strengths *ppabp1–3*), reflecting the protection that bound PABP confers against deadenylation. The contribution of uridylation, scaled by the uridylation efficiency *pu*, to slowing deadenylation is also incorporated into *p_n_*, acting preferentially on shorter tails (≤50 nt), which correspond to URT1 substrates. Third, the decapping initiation rate *κ_n_* captures the probability that a given mRNA will be committed to decapping at tail length *n*. This rate is dominated by a basal term, maximal for very short tails, reflecting the higher propensity of very short-tailed mRNAs to enter the decapping pathway, and is strongly amplified by uridylation. Fourth, the elimination delay (*de*) is a transcript-specific constant describing the kinetics of mRNA elimination once decapping has been initiated.

polyADS posits that varying mRNA production rates does not alter the shape of the poly(A) tail length distribution, only the total mRNA abundance. This decoupling of profile shape from transcription rate implies that the poly(A) profile of a given mRNA is determined solely by the post-transcriptional parameters governing its deadenylation, uridylation, and decapping kinetics. To test for this transcription rate-poly(A) shape decoupling, we took advantage of two of our Arabidopsis transgenic lines expressing the *GFP-LP1* reporter gene at different rates. Line #2 expresses approximately three times more the *GFP-LP1* mRNAs as compared to line #1 (Fig. 11c, Supplementary Table 11). Given that the transgene is identical and segregates as a single locus in both lines, this differential expression must arise either from the number of T-DNA copies inserted at a single locus, or because the context of the insertion site drives higher expression in line #2. In agreement with these possibilities, the level of the unspliced *GFP-LP1* mRNAs (i.e., still containing the Petunia chalcone synthase intron) is higher in line #2 as compared to line #1, and the ratio of GFP mRNA/chalcone synthase intron levels is identical between both lines (Fig. 11c). Immunoblots confirmed a higher GFP accumulation in line #2 as compared to line #1 (Fig. 11d). Despite the differential expression, the poly(A) profiles of *GFP-LP1* mRNAs were identical in both lines (Fig. 11e). This result validates that poly(A) tail profiles can be independent of production rate, as long as none of the parameters used for modeling becomes limiting *in vivo*.

To allow polyADS to produce transcriptome-wide population poly(A) profiles, we ran simulations and averaged solutions of the model from a set of 2,000 random parameter values, centered around values calibrated from the FLEP-seq2 data. Weighted aggregate poly(A) size distributions were computed (see Methods). The resulting population-level profile closely resembled the experimentally observed weighted distribution in WT seedlings, including the characteristic two-peak structure with a one-PABP Peak near 18-21 As and a two-PABP Peak between 35 and 60 As (Fig. 12a; compare with Fig. 1a, b). Therefore, the minimal mechanistic model presented here is able to reproduce the WT distribution of poly(A) tails. The polyADS model, including its source code, is archived at Zenodo (https://doi.org/10.5281/zenodo.24334122) and can be explored interactively at https://biocodecs.org/tools/polyads (see Code availability).

**Fig. 12.**
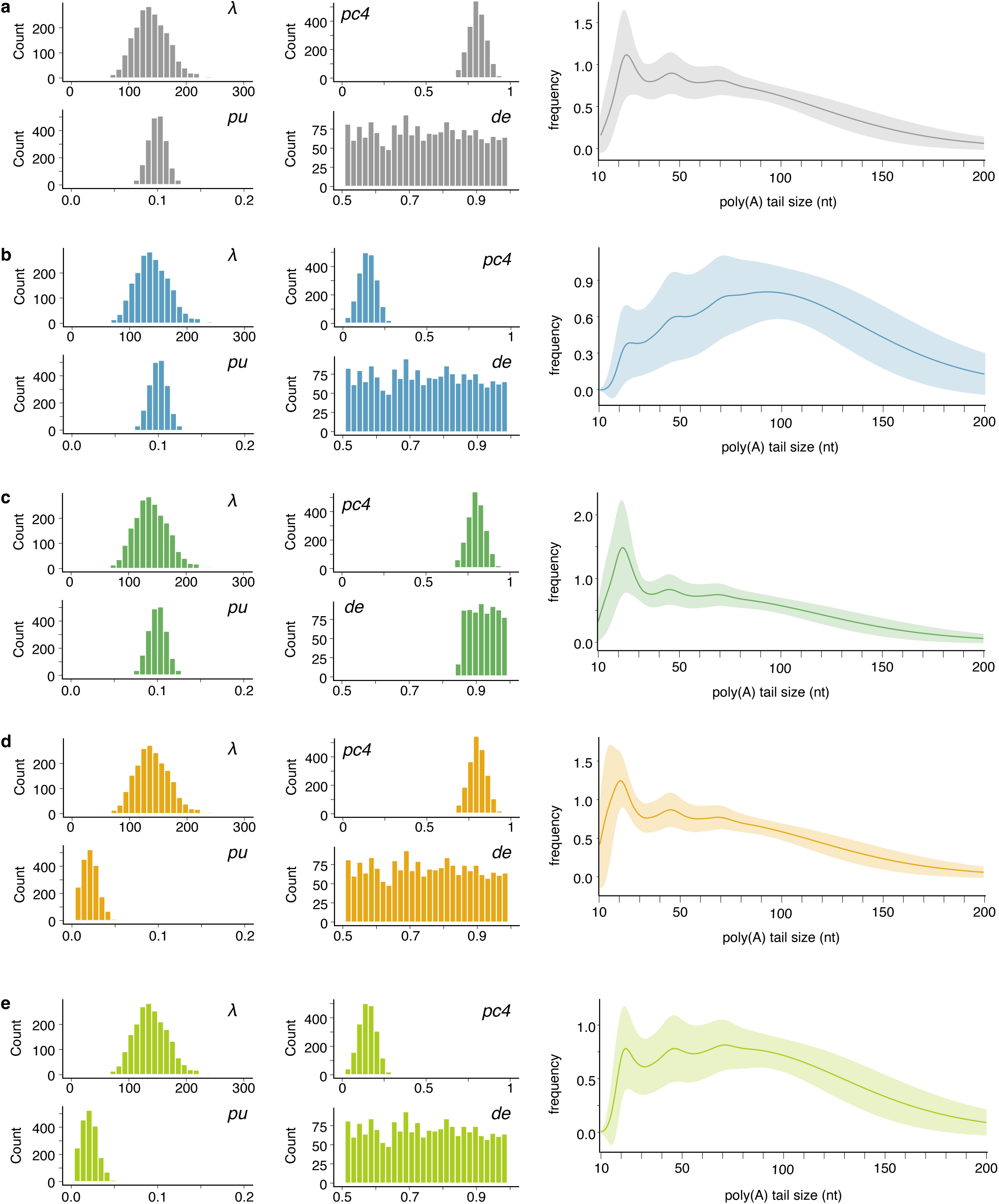
polyADS reproduces poly(A) profiles from WT and RNA decay mutant plants. For each genotype, 2,000 parameter sets were drawn from biologically motivated prior distributions over *λ*, *pc4*, *pu*, *de* and *ppabp1–3* (see Materials and methods). Weighted poly(A) tail size distributions are shown as the mean (solid line) ± one standard deviation (shaded ribbon) across all valid simulations, each simulated mRNA contributing equally. **a**, Wild type (WT). Baseline distribution showing the characteristic two-peak structure, with one-PABP Peak near 20 nt and two-PABP Peak near 45 nt, and a long tail extending to 200 nt, reflecting the interplay of active CCR4-NOT deadenylation, PABP protection, and efficient XRN4-mediated decay. **b**, *ccr4a/b*. Loss of the major cytoplasmic deadenylase subunits strongly reduces the deadenylation rate (lower *pc4*), producing a pronounced shift towards longer poly(A) tails and a flatter distribution. **c**, *xrn4*. Loss of the major cytoplasmic 5′-3′ exoribonuclease slows degradation of decapped intermediates, modelled by restricting *de* to higher values (≥0.85). This leads to accumulation of molecules in the decay intermediate pool and a modified tail length profile. **d**, *urt1*. Loss of URT1-dependent uridylation accelerates the deadenylation of short-tailed mRNAs but reduces their entry into the decapping pathway. In the model this is captured by a lower *pu*, which increases the amplitude of one-PABP Peak and shifts it towards shorter tails, mirroring the profile of *urt1-1*. **e**, *urt1 ccr4a/b*. Combination of the loss of URT1-dependent uridylation and reduced CCR4-NOT deadenylation partially restores a WT-like profile. The histograms on the left show the marginal prior distributions used for *λ*, *pc4*, *pu*, and *de* for each genotype.

### Simulating single-parameter perturbations recapitulates poly(A) profiles of RNA decay mutants

A test for any mechanistic model is its ability to reproduce independent observations not used to fit its parameters. We therefore simulated the effect of individually perturbing each parameter, and compared the resulting population profiles to the experimentally observed profiles of the corresponding mutants.

Strongly reducing the CCR4-NOT efficiency *pc4* shifted the simulated poly(A) distribution toward longer tails and smoothed the one-PABP Peak/two-PABP Peak separation (Fig. 12b), recapitulating the profile of *ccr4a/b* mutants (Fig. 4d). polyADS further predicts that reduced *pc4* should cause a slight outward shift of both PABP toeprint peaks, consistent with the gene-by-gene analysis showing that one-PABP Peak and two-PABP Peak positions are displaced toward longer tails in *ccr4a/b* (Fig. 4f, g).

Increasing the elimination delay *de* increased the amplitude of one-PABP Peak in simulated profiles (Fig. 12c), consistent with the accumulation of short-tailed mRNAs observed in *xrn4-3* (Fig. 6a). polyADS interprets this as follows: when the elimination of decapped mRNAs is slowed, transcripts that have entered the decapping pathway but not yet been degraded continue to contribute to the steady-state pool, inflating the proportion of short-tailed molecules.

Reducing the uridylation efficiency *pu* shifted the simulated distribution to the left and increased one-PABP Peak amplitude (Fig. 12d), mirroring the phenotype of the *urt1-1* mutant (Fig. 6a). This is because uridylation in the model slows deadenylation of short-tailed mRNAs while simultaneously increasing their decapping probability; when URT1 activity is removed, these mRNAs are deadenylated more rapidly but enter the decapping queue less efficiently, allowing short-tailed species to accumulate at steady state.

Finally, simultaneously reducing both *pc4* and *pu* produced a population profile in which the losses of short-tailed mRNAs caused by each perturbation individually were partially offset (Fig. 12e), recapitulating the partial restoration of WT-like profiles observed in *urt1-1 ccr4a/b* double mutants (Fig. 10a, b). Thus, polyADS provides a formal mechanistic explanation for the partial genetic suppression of the *ccr4* molecular phenotype by the *urt1* mutation (Fig. 10): in the absence of CCR4A/B, long poly(A) tails become also major substrates of URT1; removing URT1 in this context reduces the uridylation-driven clearance of mRNAs that would otherwise escape deadenylation, partially restoring a WT-like steady-state distribution.

### The combinations of core parameters can explain the diversity of mRNA poly(A) profiles

We then asked whether polyADS could quantitatively reproduce the full range of poly(A) tail profiles observed among individual abundant mRNAs (Supplementary Fig. 2). By adjusting the model parameters, we were able to recapitulate profiles spanning the spectrum of observed shapes: mRNAs with a sharp, dominant one-PABP Peak; those with a prominent two-PABP Peak and near-absent one-PABP Peak; transcripts with two well-separated peaks of comparable amplitude; and mRNAs with broad, flat distributions extending across 10-150 nt (Fig. 13a; Supplementary Fig. 9). Importantly, near-identical profiles could in some cases be reproduced by distinct parameter combinations (Fig. 13b). This mathematical degeneracy mirrors the biological redundancy revealed experimentally, for instance in the partial restoration of the WT poly(A) profile observed in *urt1-1 ccr4a/b* double mutants (Fig. 10a, b).

**Fig. 13.**
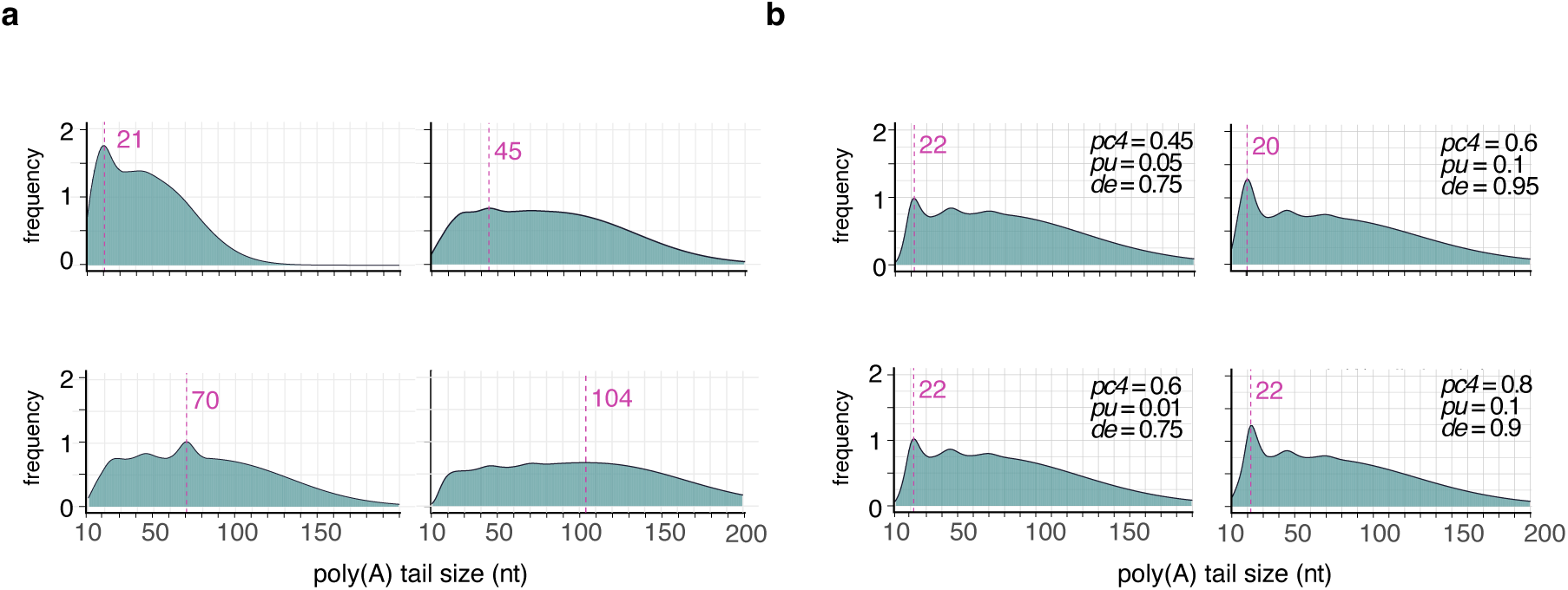
Distinct combinations of parameters reproduce various or common poly(A) profiles. **a**, Representative individual-gene simulations illustrating the range of poly(A) tail distributions produced by the model. Four contrasted parameter sets are shown, spanning tails peaked at 21, 45, 70, and 104 nt respectively. The magenta dashed line and label indicate the most frequent tail length. Parameters were chosen to illustrate how variation in *pc4* and PABP binding strengths (*ppabp1–3*) shifts the tail length distribution. **b**, Parameter degeneracy: four distinct parameter combinations (varying *pc4*, *pu*, and *de*) that produce visually similar poly(A) tail distributions. This illustrates that the observed distribution shape alone is insufficient to uniquely identify individual parameter values, motivating the population-level inference approach.

Taken together, those observations have profound implications for understanding the puzzling diversity of poly(A) profiles, observed even for abundant and well-translated mRNAs. These mRNAs may be regulated by various combinations of post-transcriptional processes (including regulation due to gene-specific determinants). Yet, their effects on poly(A) tails are channeled through a few interrelated mechanisms (chiefly: deadenylation, uridylation, PABP loading and decapping) and those mechanisms can be recapitulated by polyADS. Conversely, polyADS reveals that a combination of distinct parameters can lead to identical profiles. So even abundant mRNAs with similar profiles may be regulated by different post-transcriptional processes. Overall, our data indicate that cells achieve specific poly(A) profiles through different combinations of molecular activities. Those combinations appear quite robust as specific poly(A) profiles are highly reproducible across replicates.

## Discussion

Our study provides a mechanistic explanation for the striking intergenic diversity of mRNA poly(A) profiles. Nanopore-based analysis of poly(A) profiles in RNA decay mutants, coupled with mathematical modeling, revealed that this diversity can arise from a limited set of constraints, reflecting general activities of RNA decay factors, which are further modulated by PABP binding and gene-specific determinants. Moreover, the polyADS mathematical model helps explain why this diversity does not directly reflect mRNA abundance or stability.

### A layered control of poly(A) profiles

Our nanopore-based sequencing data revealed the basic mechanistic features underlying the layered control of poly(A) tail profile diversity. Most of these features were reproduced or could be predicted by polyADS. Across our datasets, the position and amplitude of one-PABP Peak and two-PABP Peak behave as read-outs of PABP occupancy rather than as fixed length features. The spacing between the two peaks (approximately 25 As) is compatible with the region protected by a single PABP. PABP-phased patterns are visible for *C. elegans* and Arabidopsis mRNAs, and become also apparent when CCR4 is depleted in human cell lines^6,8,10,29,30^. The speed at which CCR4 deadenylates PABP-bound poly(A) tails is irregular, because CCR4 is slowed at each PABP displacement^28,29^. In our study, a coordinated shift in the maxima of both one-PABP and two-PABP Peaks was observed in *ccr4a/b* (Fig. 4f, g) indicating that, when CCR4A/B-mediated deadenylation is impaired, PABP is removed less efficiently and tails accumulate at slightly longer, PABP-defined positions. In polyADS, the peaks themselves arise because *p_n_* is reduced at PABP-protected tail lengths, whereas the coordinated outward shift of both peaks is reproduced by lowering the CCR4-NOT efficiency *pc4* (Fig. 12b). This implies that the position of the peaks can serve as an *in vivo* proxy for the local balance between PABP binding and CCR4 deadenylase activity. This balance may differ among transcripts and thereby contribute to the diversity of individual poly(A) profiles.

Another feature contributing to this diversity is the position of the one-PABP Peak. This position is centered around 18-20 As in Arabidopsis vegetative tissues, a size shorter than observed for the equivalent one-PABP Peak in *C. elegans* or human cell lines^4–6,8,10,13,30^. A tail of 20 As is too short to accommodate all four RNA-recognition motifs (RRM1-4) of PABP. Thus, either RRM4 is not bound to the poly(A) tail, or more likely, it interacts with the 3’ UTRs. PABP may establish specific interactions with 3’ UTR sequences immediately upstream of the poly(A) site, and its affinity for those sequences can regulate deadenylation efficiency^28,39^. The variability of the sequences upstream poly(A) sites could provide gene-specific regulation of both the position and amplitude of one-PABP Peak, thereby contributing to poly(A) profile diversity.

PABP binding could also be influenced by interactions with trans-factors, such as La-related protein 1 (LARP1), a translational and stability regulator of 5′ terminal oligopyrimidine (TOP) mRNAs. In HeLa cells, LARP1 forms a stable ternary complex with PABP and the poly(A) tail, slowing deadenylation in the 30-60 A range^40^. This size range would permit binding of up to 2 PABP molecules. Although LARP1 protects 30-60 A tails of all mRNAs, it impacts mostly the stability of 5’ Terminal OligoPyrimidine (TOP) mRNAs^40^, indicating the existence of an additional regulation layer. The LARP1-mediated regulation of deadenylation therefore provides another example of processes that can contribute to poly(A) diversity. Similar trans-factors may influence poly(A) tails profiles in Arabidopsis. Three of the 40 most abundant mRNAs in seedlings (AT1G13440, AT1G79040 and AT5G27850, Supplementary Figure 2) have poly(A) profiles with a sharp, single peak positioned at 17, 18 and 19 As, respectively. This distinctive signature may reflect delayed displacement of the last PABP. Based on current knowledge, stabilization by a trans-factor or by sequences of the 3’UTR immediately upstream of the poly(A) site are the most direct avenues for future investigation of the mechanisms underlying such profiles. It is also possible that other, yet unknown processes participate in this stabilization of short-tailed mRNAs, and their combinatory effects could further expand the variability of one-PABP Peak position and amplitude.

Poly(A) profiling in different RNA decay mutants also helped define the basic processes governing poly(A) tail distribution, yielding both expected and unexpected insights. As expected, delaying decapping or the 5’-3’ exoribonucleolytic elimination of decapped transcripts by knocking-out LSM1a/b, URT1 or XRN4 increased the amplitude of the one-PABP Peak and shifted its position towards smaller sizes. In polyADS, increasing *de* or reducing *pu* reproduces the modified poly(A) profiles observed in *xrn4-3* and *urt1-1*, respectively; the *lsm1a/b* profile is qualitatively similar but was not simulated separately. Knocking-out LSM1a/b or XRN4 is also accompanied by increased uridylation rate. The most straightforward explanation is that delayed decapping or 5’-3’ degradation provides additional time for 3’ shortening and uridylation before the mRNA is ultimately cleared by compensating pathways. Thus, global or transcript-specific poly(A) profiles may change in response to developmental or environmental stimuli that alter mRNA stability.

The lack of URT1, LSM1A/B and XRN4 impacts one-PABP Peak because of the mode and timing of action of these factors, i.e., they act mostly when tails have been shortened enough to favor access to URT1 and the Lsm1/7 complex, or to trigger decapping to allow 5’-3’ exoribonucleolytic degradation by XRN4. By contrast, mutations of DCP5 or of the three RNA helicases RH6, RH8 and RH12 (orthologues of human LSM14A and DDX6, respectively) resulted in a shift towards slightly longer tails for poly(A) > 40 As. We interpret this shift as evidence that DCP5 and RH6,8,12 may facilitate deadenylation of mRNAs even when they are bound by two or more PABPs. This mechanistic explanation will require experimental validation in Arabidopsis, but it is consistent with the known recruitment of the CCR4-NOT complex by Dhh1 and DDX6, respectively the yeast and human orthologues of RH6,8,12^41^.

The influence of CCR4A/B on poly(A) profiles initially appeared straightforward, but closer examination revealed a more complex picture. Deadenylation by CCR4A/B is obviously a major force shaping the poly(A) tails of virtually all mRNAs. This conclusion is supported by the substantial effect of their knockout on poly(A) tail profiles, with a massive shift towards larger sizes. Another general but opposite change in amplitude and position of one-PABP Peak was observed for most mRNAs in decapping and 5’-3’ degradation mutants. Together, these observations argue that poly(A) tail shortening precedes decapping for most mRNAs in Arabidopsis. This idea aligns well with a global causative link between deadenylation and degradation rates as observed in mouse fibroblasts^14^. Yet, downregulation of human CCR4 has little effect on mRNA decay rate^29^. We also observed in this study that although loss of CCR4A/B reshapes poly(A) profiles globally, only a minority of transcripts are stabilized, and many stress-related mRNAs accumulate at steady state without a measurable increase in half-life (Fig. 5). Those observations argue that commitment to decapping and 5’-3’ degradation can proceed through routes that are partly independent of prior poly(A) shortening, at least in *ccr4a/b*, and that the accumulation of stress transcripts in *ccr4a/b* may be an indirect consequence of the mutant physiology rather than direct stabilization. polyADS captures this separation by distinguishing the deadenylation rate (*p_n_*) from the decapping-commitment (*κ_n_*) and elimination (*de*) steps; that these steps can be varied independently to fit mutant profiles mirrors the experimental uncoupling of tail length from transcript stability (Fig. 1).

The impact of CCR4A/B on poly(A) profiles is further complicated by its complex relationship with uridylation. Our data revealed that long poly(A) tails can be uridylated in absence of CCR4A/B. Long poly(A) tails can also be uridylated when PABP level is decreased in the *pab2/4* mutant, but this effect was rather expected as Arabidopsis PAB2 inhibits URT1-mediated uridylation of an RNA substrate *in vitro*^35^ and human PABPC1 prevents uridylation of long poly(A) in human cells^29^. It was therefore proposed that PABP binding to poly(A) blocks uridylation, likely through steric hindrance of TUTase activity. This view may be at least partly reconsidered in light of the unexpected uridylation of long poly(A) tails in absence of CCR4A/B. This observation has at least two implications. First, it indicates that URT1 can uridylate long poly(A) tails even in the presence of wild-type levels of PABP. Thus, although PABPs can impede uridylation, they cannot fully prevent it. Second, it identifies a role for CCR4 in preventing the accumulation of uridylated long poly(A) tails. By analogy with other deadenylases, CCR4A/B is expected to be able to remove these terminal uridines, albeit probably with a lesser efficiency than for adenosines^30,37,38^. Importantly, this processing variability may influence poly(A) shaping and in fact, the opposing activities of URT1 and CCR4A/B define an equilibrium that helps set steady-state tail length. Uridylation both slows deadenylation of short tails and promotes their decapping, whereas deadenylation removes adenosines and, as we show here, limits the uridine marks that would otherwise accumulate on long tails in the absence of CCR4A/B (Fig. 8). The partial restoration of a WT-like profile and of the rosette phenotype in *urt1 ccr4a/b* (Fig. 10) shows that this antagonism operates *in vivo* and is, to a first approximation, general rather than confined to a particular class of transcripts. Yet, preferential routing of some mRNAs to deadenylation or uridylation through the combined action of cis-elements and specific trans-factors could contribute to poly(A) profile diversity by shifting the balance between these processes.

The poly(A) shaping and stabilizing element (PSE) identified in the *LP1* 3’UTR illustrates how a transcript-specific cis-element can be combined with the general machinery that shapes poly(A) tails. A short, portable element is sufficient to impose a prominent two-PABP Peak profile on unrelated transcripts and to stabilize reporter mRNAs (Fig. 2, 3). In the polyADS model, such an element maps onto a local, transcript-specific reduction of *p_n_* or *κ_n_*. Interestingly, PSE acts as a positive rather than a negative regulator of gene expression as it stabilizes a reporter mRNA. It lies in a AU rich region which lacks the prototypical AUUUA motif of AU-rich elements (AREs)^42^. Further investigation is needed to define which nucleotides of PSE are required for its activity, whether a local secondary structure is involved, or whether PSE is conserved within and between species. Identifying the trans-acting factors that read elements such as PSE, and placing them onto specific model parameters, is a natural next step and the focus of ongoing work.

Overall, the diversity of individual poly(A) profiles that motivated this study is thus most parsimoniously explained by a layered architecture: a shared set of deadenylation, uridylation, PABP-binding and decapping activities establishes the general shape of the distribution, which may be biased gene-by-gene by *cis*-acting determinants that alter some of these activities and thereby route particular mRNAs towards specific fates and poly(A) profiles.

### A mechanistic and interpretable model of poly(A) tail shaping (polyADS)

Poly(A) tail functions were first investigated by correlating tail length or profile shape with transcript features, decay rates, or translational output. Such a statistical approach is powerful for detecting associations but, by construction, cannot assign causal roles to individual molecular activities, nor can it explain why two mRNAs with identical abundance and half-life have unrelated profiles. A complementary approach is biochemical modeling of individual steps in isolation, most notably deadenylation. Elegant *in vitro* reconstitution studies have modeled the kinetics of CCR4-NOT stalling at non-adenosine residues within mixed poly(A) tails as a first-order Markov process^38^. This model is genuinely mechanistic, but it describes a single enzymatic reaction under defined conditions, and was not designed to account for the combinatorial action of deadenylation, PABP occupancy, uridylation and decapping commitment that shapes tail length in a living cell. The polyADS model presented here integrates these four processes into a single mechanistic framework capable of reproducing steady-state poly(A) profiles of individual mRNAs from a small set of biologically interpretable parameters (*λ*, *pc4*, *pu*, *de* and *ppabp1–3*). This distinction between mechanistic and descriptive modeling allows profile shape to be interpreted in terms of contributions such as “how fast CCR4A/B removes an adenosine at this tail length” or “how much URT1-dependent uridylation delays commitment to decapping”. Because production enters the model as a simple scaling of the input flux, polyADS implies that the shape of the poly(A) profile should be independent of the production rate. This is an assumption of the framework rather than an emergent prediction, and it may not hold *in vivo*: a transcript expressed well above the capacity of the deadenylation or decapping machinery would be expected to deviate. We therefore tested it directly and found the poly(A) profile of a GFP-LP1 reporter to be unchanged across lines differing several-fold in expression (Fig. 11c-e), indicating that these transcripts remain within the regime where none of the modelled activities is limiting. The same framework makes a further, as-yet-untested prediction that features setting the elimination delay *de*, such as secondary structure or any other features impeding XRN4 progression, should modulate one-PABP Peak amplitude, providing a clear direction for future experiments. A purely statistical model relating such features to tail length could describe such relationships after the fact, but only a model with mechanistically grounded parameters predicts them in advance.

Other *in vivo* studies have modeled poly(A) dynamics at the transcriptome scale and provide the most direct comparisons for polyADS. In mammalian fibroblasts, metabolic labelling was combined with kinetic modeling to show that cytoplasmic decay is predominantly deadenylation-linked, with an approximately 1000-fold range of deadenylation rate constants setting mRNA lifetimes, and most molecules degrading only after their tails fall below about 25 adenosines^14^. In budding yeast, two recent studies reached a complementary conclusion: one showed that global mRNA stability is governed largely by decapping rate and is essentially uncoupled from deadenylation^16^, while the other fitted a gamma-distribution model to direct-RNA-sequencing data to extract transcriptome-wide deadenylation rates and a codon-optimality-linked deadenylation-decay relationship^15^. polyADS extends these frameworks in three respects: it is mechanistic yet integrates four activities (deadenylation, PABP protection, uridylation and decapping commitment) rather than a single rate; it reproduces the full shape of individual poly(A) profiles, including the two-PABP peak structure, rather than summarizing a distribution by one parameter; and it does so in a plant, broadening the phylogenetic scope of poly(A) modeling.

### Current limitations and future improvements

The rates of polyADS are deliberately composite: *p_n_* aggregates CCR4-NOT activity, PABP protection and uridylation, and *κ_n_* aggregates basal and uridylation-driven decapping. A fitted value therefore reports the net effect of several activities that push in the same direction, and cannot be decomposed into their individual contributions. Within these bounds, the model is deliberately minimal, and its ability to reproduce both the WT distribution and the profiles of the four mutant genotypes simulated indicates that the four incorporated activities capture the dominant determinants of poly(A) profile shape in Arabidopsis. However, more parameters could be considered for future developments. For example, the different deadenylase activities of the CCR4-NOT complex are not discriminated in polyADS. In fission yeast and humans, CAF1 and CCR4 enzymes have different catalytic properties^28,43^. The Arabidopsis genome encodes 11 CAF1 paralogues (CAF1a to k). CAF1a,b are proposed to interact with NOT1 of the CCR4-NOT complex but not with CCR4A/B; CAF1c-h seem to bind neither NOT1 nor CCR4A/B; whereas CAF1h-k are expected to bridge the NOT1 subunit to the CCR4 paralogues^17^. The functional characterization of these CAF1 paralogues would reveal their potential contribution to poly(A) tail diversity and may lead to more complex parameters in polyADS.

Moreover, deadenylation rates are influenced by several parameters, including speed of translocating ribosomes and specific cis-elements, usually localized in 3’UTRs and recognized by a variety of factors positively or negatively regulating the recruitment of the CCR4-NOT complex^41^. None of these parameters have been incorporated in polyADS yet. In particular, translation is not represented as an explicit variable: any coupling between translation and deadenylation is absorbed into the effective deadenylation rate *p_n_*, so the steady-state framework cannot distinguish co-translational from translation-independent deadenylation, a distinction left to future kinetic studies. polyADS also treats the elimination delay *de* as independent of uridylation. It therefore does not reproduce the increased uridylation rate measured in *lsm1a/b* and *xrn4-3*, where delayed decapping or delayed 5’-3’ degradation gives URT1 more time to act; coupling uridylation to the residence time in the decay-intermediate pool is a natural extension of the model.

Finally, we noticed that the parameter defining the “initial” poly(A) size (*λ*) is required to reproduce the poly(A) profile of some mRNAs, e.g., *LP1* mRNAs. There is currently no experimental evidence in Arabidopsis supporting this parameter. But the fact that the initial poly(A) size may need to be shortened infers two possibilities; either some mRNAs are exported with shorter poly(A) tails, or a rapid deadenylation step occurs after export. Both possibilities have been reported in human and mouse cells, notably with a diversity of intragenic and intergenic poly(A) tail sizes of exported mRNAs and a 1000 fold variation of cytosolic deadenylation rates^14,44^. In our experimental system, the rapid initial deadenylation step does not require CCR4A/B, because their mutations do not affect long poly(A) profiles of >120 As (Fig. 4d). Notably, no PAN2 homologue has been identified in the Arabidopsis genome and the identity of an additional deadenylase responsible for shortening long PABP-bound poly(A) tails remains elusive so far.

### Functional significance of poly(A) diversity

polyADS surfaces a limitation inherent to any mechanistic description of a multi-step pathway based solely on steady-state data: distinct combinations of parameters can converge on near-identical profiles (Fig. 13b). Rather than a weakness specific to our formulation, we interpret this many-to-one mapping as a mathematical counterpart to the biological redundancy we observe experimentally, for instance the partial phenotypic and molecular rescue of *ccr4a/b* by loss of URT1 (Fig. 10). It also argues that inferring absolute rate constants from poly(A) profiles alone will generally be underdetermined without orthogonal, time-resolved or single-molecule constraints. This degeneracy is itself a mechanistic insight that is unavailable to descriptive approaches: it predicts that cells can reach a robust, WT-like poly(A) landscape through several distinct combinations of deadenylation, uridylation and decapping activity. A corollary is that mRNAs with identical half-lives and abundance can nonetheless display distinct poly(A) profiles if they differ in these kinetic parameters, offering a mechanistic explanation for the weak correlation between median tail length and stability, and echoing the proposal that poly(A) tail length can act as a tunable determinant of translational output and expression noise that is decoupled from mean mRNA degradation^45^.

What, then, is the function of poly(A) tail diversity? Recently, poly(A) profiles were surveyed across 18 mouse tissues^12^. The lack of correlation between poly(A) profiles and transcript abundance was observed between distinct tissues, significantly extending previous observations made in different species or in a few tissues of a given organism. Interestingly, coherent regulatory modules of poly(A) tail lengths were identified across mouse organs for mRNAs encoding factors of known functional interactions^12^. These findings led to the proposal that poly(A) tail dynamics constitutes an independent, functionally coherent layer of gene regulation. Our results extend this possibility. We propose that poly(A) profiles represent signatures of distinct combinations of post-transcriptional processes, rather than constituting an independent regulatory layer *per se*. The potential evolutionary advantage is apparent. In a given cellular or environmental context, different combinations of post-transcriptional processes may produce similar amounts of transcripts, with distinct poly(A) profiles. The existence of these different combinations would have allowed evolution to select for distinct co-regulation of functionally related genes in response to specific developmental or environmental cues. We propose that poly(A) profile diversity is a consequence rather than a cause of regulatory circuits.

## Material and methods

### Plant material

The Arabidopsis Genome Initiative (AGI) references for the main genes investigated in this study are: AT1G19120 (*LSM1A*), AT1G26110 (*DCP5*), AT1G54490 (*XRN4*), AT2G23350 (*PAB4*), AT2G38540 (*LP1*) AT2G45620 (*URT1*), AT2G45810 (*RH6*), AT3G14080 (*LSM1B*), AT3G58560 (*CCR4A*), AT3G58580 (*CCR4B*), AT3G61240 (*RH12*), AT4G00660 (*RH8*) and AT4G34110 (*PAB2*).

All *Arabidopsis thaliana* plants were of the Col0 ecotype. *urt1-1* (SALK_087647C), *lsm1a lsm1b* (SALK_106536, SAIL_756_305), *xrn4-3* (SALK_014209), *pab2-1 pab4-1* (SALK_026293, SALK_113383), *rh6-1* (SAIL_111_H08), *rh8-1* (SALK_016830C), *rh12-2* (SALK_016921C) and *dcp5-1* (SALK_008881) were described previously^26,46–49^. The *ccr4a/b* mutant was generated using CRISPRCas9, targeting 5’-TAGTGTGCATCCATCCGAGA-3’ and 5’-TCTACAGTTACTGTCCTCCT-3’ in the second exons of *CCR4A* (AT3G58560) and *CCR4B* (AT3G58580), respectively. The *urt1 ccr4a/b* double mutant was obtained by crossing. Overexpression of URT1 was achieved by cloning the AT2G45620 cDNA into pUBC-GFP^50^ and by transforming the *urt1-1* mutant using *Agrobacterium tumefaciens* GV3101 pMP90RK strains and the floral dip method.

To generate the *rh6/8/12* SOV^L.er.^ genotype, a hemizygous *rh6+/−/8/12* plant was crossed with a transgenic line expressing the SOV^L.er.^–CFP translational fusion under the control of the CaMV 35S promoter (SOV^L.er.^)^32^. A F1 plant was subsequently backcrossed to a hemizygous *rh6+/−/8/12* plant, and the resulting progeny was screened for individuals exhibiting the characteristic *rh6/8/12* rosette phenotype and carrying the SOV^L.er.^–CFP transgene. Selected lines were propagated through successive generations until the transgene was fixed.

The *rh6/8/12* SOV^L.er.^ NahG (rhSN) line was generated by crossing a hemizygous *rh6+/−/8/12* NahG plant^26^ with the *rh6/8/12* SOV^L.er.^ genotype. F1 plants exhibiting a rosette phenotype similar to that of *rh6/8/12* SOV^L.er.^ plants but with enhanced rosette growth were selected. Of the 12 F1 lines obtained, three were advanced to the F4 generation. Lines homozygous for both transgenes were identified by segregation analysis of the F5 progeny. Homozygosity for the *rh6-1*, *rh8-1*, and *rh12-2* mutant alleles and the presence of both transgenes were confirmed by PCR using T-DNA- and gene-specific primers (Supplementary Table 12).

The SOV^L.er.^ NahG (SN) line was generated by crossing SOV^L.er.^ and NahG plants, both in the Col-0 genetic background. A line homozygous for both transgenes was identified by segregation analysis of the F3 progeny.

If not specified otherwise, plants were sown on soil grown in 16 h light (21°C)/8 h darkness (18°C) illuminated by Cool Daylight HO 49W/865 T5. For seedlings, Arabidopsis seeds were surface-sterilized using 70% ethanol, placed on MS agar supplemented with 1% sucrose and grown for 5, 7 or 11 days in 16 h light / 8 h darkness. Biological replicates were plants grown at different timepoints and in different growing chambers. *N. benthamiana* plants were grown for five weeks in 16h light (21°C) / 8h darkness (18°C).

### Phenotypic characterization

Fresh weight was determined by weighing the aerial part of individual 6-week-old plants grown on soil in 12h light (21°C) / 12 h darkness (18°C) illuminated by Cool white LED 20W/840 T8 2000 lumen. Leaf surface was determined by analyzing images of 42-day-old plants grown in 12h light (21°C) / 12 h darkness (18°C) illuminated by Cool Daylight HO 49W/865 T5 using a custom ImageJ macro. Images were analyzed using a custom Fiji/ImageJ macro. Plants were automatically segmented from the background based on the green channel, and plant area was quantified from the resulting ROI. Plant area was calibrated using a fixed image scale, and measurements were exported as a results table for subsequent analyses. Biological replicates were grown at different timepoints and in different growth chambers.

### Cloning of reporter mRNAs

*DRT112* (AT1G20340), *RCA* (AT2G39730), *RBCS3B* (AT5G38410), *RPL27* (AT3G22230), *TCTP1* (AT3G16640) and *LP1* (AT2G38540) were cloned as genomic sequences including around 2kb upstream of the 5’UTR as promoter and 0.5kb downstream of the 3’UTR as terminator. The intron of chalcone synthase (iCHS) and the coding sequence of mGFP5 used for the reporter mRNAs were amplified from a plasmid provided by Chris Brosnan. The chimeric reporter mRNAs comprising the reporter and the desired 3’ UTR were cloned into pUBC^50^, which provided the promoter and 5’ UTR of the *Arabidopsis thaliana UBIQUITIN10* gene and the plasmid backbone enabling replication in *Agrobacterium tumefaciens* and expression in plants. Cloning was achieved by Gibson assembly. 50 ng of linearized vector and a 2-fold excess of PCR-products were incubated with 150 mM Tris-HCl pH 7.5, 15 mM MgCl_2_, 0.3 mM dNTP, 15 mM DTT, 7.5% PEG8000 (v/v), 1.5 mM NAD, 5 mU/μL T5 Exonuclease (NEB), 5 U/μL Taq Ligase (NEB) and 30 mU/μL Phusion^TM^ High-Fidelity DNA Polymerases (ThermoScientific^TM^) in a final volume of 20µl for 1h at 50°C.

### Transient expression of reporter mRNA in *N. benthamiana*

*A. tumefaciens* GV3101 pMP90RK strains carrying plasmids with the desired reporter mRNA or the gene for the silencing suppressor P19 were grown overnight at 28°C. Bacteria were collected by centrifugation (10 min, 3,500 × *g* at RT) and resuspended in 5 mL 10 mM MgCl_2_, then diluted to a final OD of 1. Equal volumes of the bacterial suspension were mixed, incubated for 2h at RT with 100µM acetosyringone, and infiltrated into *N. benthamiana* leaves as previously described^30^. Biological replicates were independent infiltrations using plants grown at different timepoints. Leaves were harvested 3 days post-inoculation and flash frozen in liquid nitrogen. Stable expression of reporter mRNA in Arabidopsis was achieved by transforming Col0 plants using the floral dip method.

### RNA extraction

Arabidopsis RNA samples were extracted from 5, 7 or 11-day-old seedlings, or from leaves harvested from 24-day old rosette plants, or from closed flower buds harvested from 6-week-old plants. For leaves and flowers, material from 8 individual plants was pooled for each biological replicate. *N. benthamiana* RNA samples were extracted from infiltrated leaf patches. RNAs were extracted using TRI-reagent (EUROMEDEX, TR118-100) and purified using RNeasy MinElute Cleanup Kit (Qiagen, 74204) following manufacturer’s instructions.

### RNA-seq libraries

Libraries were prepared using Illumina TruSeq Stranded Total RNA Library Prep kit following rRNA depletion (Ribo-Zero) according to manufacturer’s instructions. Single-end sequencing (1x50bp) was performed on an Illumina NextSeq 2000 by the GenomEast platform.

### RNA-seq analysis

Raw reads from Illumina sequencing were trimmed with Cutadapt (v 3.4)^51^ and the wrapper Trim_galore (v 0.6.7) using the settings: trim_galore --fastqc --dont_gzip -q 30 --stringency 6 --max_n=5. Trimmed reads were mapped on the *Arabidopsis thaliana* genome (TAIR10) using Hisat2 (v 2.2.1)^52^ using the settings: hisat2 -p 4 -t --rna-strandness R --max-intronlen 2000 -q. Read assignment was performed with the file Araport11_GTF_genes_transposons.Feb2022.gtf using featureCounts (v 2.0.1)^53^ and featureCounts -s 2 -t gene,transposable_element -g gene_id --minOverlap 10 as settings. Differential gene expression analysis was performed using R (v 4.5.2) and the DEseq2 package (v 1.50.2)^54^. |log2 FC| > 0.5 and adjp-value < 0.05 (obtained by Benjamini-Hochberg correction) were used to identify DEGs.

### FLEP-seq2 libraries

FLEP-seq2 libraries were prepared from 3 µg of total RNA as described in^8^. Briefly, 3 µg of RNA were ribodepleted using the *Arabidopsis thaliana* riboPOOL kit (siTOOLSs BIOTECH, dp-K024-000008) and then ligated to 50 pmol of a 5’-riboadenylated DNA oligonucleotide (Universal miRNA cloning linker, NEB) in a 20 µl reaction containing 20 U of T4 RNA Ligase 2 truncated KQ (NEB, M0373S), 1X T4 RNA Ligase Reaction Buffer (NEB, 50 mM Tris-HCl pH 7.5, 10 mM MgCl_2_, 1 mM DTT), 25% PEG8000 and 40 U RNAseOUT (Life Technologies, 10777019). Ligation reactions were incubated for 10 hours at 16°C and subsequently purified using RNA Clean & Concentrator-5 kit (ZYMO, R1013). The ligated RNAs, 2 pmol of a custom reverse transcriptase primer (FLEP_seq2_RT, Supplementary Table 12) and 10 nmol of dNTPs were incubated at 65°C for 5 min and then placed on ice for 2 min. cDNA synthesis was performed in 20µl containing 40 U RNaseOUT, 20 pmol of Strand-Switching Primer (SSPI or SSPII, ONT, SQK-PCB111.24) and 200 U Maxima H Minus Reverse Transcriptase (Thermo Fisher, EP0752) and Maxima RT Buffer (Thermo Fisher, EP0752). Samples were incubated in a thermal cycler at 42°C for 90 min, followed by 10 cycles with 50°C for 2 min and 42°C for 2 min; and a final incubation at 85°C for 5 min. cDNA libraries were amplified for 14 cycles in a 25 µl reaction containing 1X PrimeSTAR GXL Buffer (TaKaRa, R050A), 5 nmol of each dNTP, 7.5 pmol of each barcoded primer and 0.625 U of PrimeSTAR GXL DNA polymerase (TaKaRa, R050A). For the libraries analyzed by Oxford Nanopore R9, we used the PCR-cDNA Barcoding kit ONT SQK-PCB111.24. For the libraries analyzed by Oxford Nanopore R10, we used ONT SQK-LSK114 and Nanopore barcoded primers (Supplementary Table 12). PCR conditions were as follows: 30s at 98°C; 14-16 cycles of 10s at 98°C, 15s at 65°C and 10 min at 68°C; finally, 5 min at 68°C. PCR products were incubated for 15 min at 37°C with 20 U of Exonuclease I (NEB, M0293), and denatured for 15 min at 80°C. For each sample, 4-6 PCR reactions were pooled. PCR products were purified using NucleoMag NGS Clean-up and Size Select kit (Macherey-Nagel, 744970.50) using successive bead ratios of 0.8X, 0.55X and 0.55X, respectively. Libraries were quantified using Quant-iT HS DNA assay (Invitrogen, Q33120) and a QuBit fluorometer. Quality was checked using the Agilent High Sensitivity DNA Kit and an Agilent 2100 Bioanalyzer System before adding a nanopore adapter (Rapid Adapter T, SQK-PCB111 for ON R9 and Ligation Sequencing Kit V14 SQK-LSK114 for ON R10). Libraries were sequenced for ∼72 hours on a P2 PromethION 2 Solo device using FLO-PRO002 (R9.4.1) or FLO-PRO114M (R10.4.1) flowcells. An overview of all FLEP-seq2 runs analyzed in this study can be found in Supplementary Table 1.

### FLEP-seq2 data analysis

The raw FAST5 files generated by Oxford Nanopore R9 were basecalled using Guppy (Version 6.3.8+d9e0f64) with default parameters using the high accuracy model (-c dna_r9.4.1_450bps_hac). Reads with a mean quality score below 7 were filtered out. The remaining reads were mapped to the *Arabidopsis thaliana* TAIR10 genome using Minimap2 (2.26-r1175) with the Long-read spliced alignment preset enabled (-ax splice) without keeping secondary alignments (--secondary=no). Adapter quality assessment, poly(A) tail size estimation, the annotation of read start and read end positions and the retrieval of the corresponding AGIs were performed with the previously described pipeline^10^, available on Github (https://github.com/jackson-peter/FLEPseq2). The adapted pipeline includes a script to extract and analyze the composition and the length of the sequence between the end of the detected poly(A) tail and the beginning of the 3’ adapter, referred to as “additional tail” below.

The POD5 files generated by Oxford Nanopore R10 were basecalled using Dorado 0.9.0 (model: dna_r10.4.1_e8.2_400bps_sup@v4.3.0) with the poly(A) tail size estimation enabled (--estimate-poly-a) and the adapter sequences (front_primer = "TTTCTGTTGGTGCTGATATTGCT", rear_primer = "ATTGATGGTGCCTACAG") provided in the polya_config.toml file. The reads were mapped to the Arabidopsis TAIR10 genome using minimap2 inside Dorado 0.9.0 (option --mm2-opts "-x splice"). Only primary alignments were kept. The start and end position of each read, the estimated polyA size values, the annotation and soft-clipped sequences were extracted from the aligned .bam file using a housemade python 3 script (https://git.unistra.fr/hzuber/FLEPseq2.git). The soft-clipped sequence corresponding to the 3’ end was split into poly(A) tail, 3’ adapter and additional tail.

Reads corresponding to organellar genomes, non-coding RNA or transposons were removed. Only reads corresponding to annotated mRNAs were retained, using a manually curated list of mRNA annotations (https://git.unistra.fr/hzuber/FLEPseq2.git). Non-polyadenylated reads including reads ending in encoded A-stretches were omitted from the downstream analysis. As Dorado 0.9.0 used for the R10 runs does not return an estimated poly(A) size for tails <9A, such tails were also omitted from the runs performed with Oxford Nanopore R9. Reads for which no A residues were detected in the basecalled sequence were also excluded from the analysis. Polyadenylated reads were considered as A-tails if no additional tail was detected, and as uridylated A-tails if the additional tail contained > 74% T.

Within each dataset, only the mRNA with at least 50 reads in each library and each replicate were compared between genotypes. To ensure that highly abundant AGIs do not dominate the profile of poly(A) tail size distributions, the data were normalized for the number of observations per AGI. Each AGI within a replicate and genotype was assigned a weight of 1 divided by the total number of observations for that AGI in that replicate and genotype. For each genotype, replicate, and poly(A) tail size, the weight was summed, and the proportion of each poly(A) size within a replicate was calculated as a percentage of the total of all weights. First peaks in poly(A) profiles of individual mRNAs were detected as the local maxima with the smallest x-value in a kernel density estimation of poly(A) size for the mRNAs with at least 150 reads in each library using the Sheather-Jones bandwidth selection method. Prominent peaks were defined as the local maximum with the highest y-value. One-PABP Peak and two-PABP Peak were defined as a prominent peak in the size range of 9 to < 35 and > =35 to <=60, respectively and are NA if no local maximum is detected.

### Nano 3’RACE libraries

Nano 3’RACE libraries were prepared as described in^21^. Briefly, 50 pmoles of a 5’-riboadenylated DNA oligonucleotide was ligated to 5μg of total RNA. Reverse transcription was performed for 30 min at 50°C as described above for FLEP-seq2. cDNAs were amplified for 15-18 cycles using a 5’ primer specific to the target RNA and comprising a sequence to enable subsequent barcode addition, and a 3’ primer complementary to the ligated 3’ adapter (Supplementary Table 12). A second PCR reaction (11-20 cycles, depending on the target) added the Nanopore barcoded primers (Supplementary Table 12). PCR products were cleaned using 1x NucleoMag NGS Clean-up and Size Select kit (Macherey-Nagel, 744970.50). Nanopore adapters were added using SQK-LSK110 (for R9) or LSK114 (for R10) following the manufacturers manual. 70 fmol of the pooled DNA libraries were sequenced on a MinION Mk1B MN26523 device using FLO-MIN002 (R9.4.1) or FLO-MIN114 (R10.4.1) flowcells. An overview of all Nano 3’RACE runs analyzed in this study can be found in Supplementary Table 2.

### Nano3’RACE data analysis

The pipeline for the analysis of Nano3’RACE R9 raw data is available on github (https://github.com/jackson-peter/NanoRACE/). R10 raw data were analyzed using Dorado 0.7.0 as described previously for FLEP-seq2. Reads were mapped to custom fasta files of *DRT112* (AT1G20340), *RCA* (AT2G39730), *RBCS3B* (AT5G38410), *RPL27* (AT3G22230), *TCTP1* (AT3G16640), *LP1* (AT2G38540) or the respective chimeric mGFP5 reporter mRNA (Supplementary Tables 2 and 3).

### Decay rate of reporter mRNAs

Arabidopsis lines expressing *GFP-LP1* or *GFP-LP1m2* reporters were grown for 5 days on half-strength Murashige and Skoog medium (0.5× MS; Murashige and Skoog medium including vitamins and MES buffer, M0255.0050, Duchefa Biochemie) supplemented with 0.8% agar with 16h light/21°C and 8h/16°C darkness. Three independent biological replicates were performed, with each replicate corresponding to an independent culture grown and harvested at a different time. For each time point, approximately 100-200 µL of seedlings were collected. At T0, seedlings were harvested directly. For subsequent time points, seedlings were transferred to a solution containing 15 mM sucrose, 1 mM PIPES (pH 6.25), 1 mM KCl, 1 mM sodium citrate and 1 mM cordycepin (3’-deoxyadenosine; ND02930, Biosynth). Samples were collected at T0 and after 15, 30, 60, 120 or 240 min. Total RNA was extracted using the Monarch® Spin RNA Isolation Kit (Mini) (T2110S, New England Biolabs) according to the manufacturer’s instructions.

### RT-qPCR

Total RNA was first treated with DNase I to remove residual genomic DNA. Briefly, 10 µg of RNA was incubated in 1X DNase I reaction buffer with 10 U DNase I (Thermo Scientific, EN0521; final volume 100 µL) for 30 min at 37°C. RNA was subsequently purified by phenol-chloroform extraction, ethanol precipitation, and resuspended in 16 µL RNase-free water.

First-strand cDNA was synthesized from 1 µg of DNase-treated total RNA in a final volume of 20µl LunaScript RT SuperMix (New England Biolabs, E3010S), according to the manufacturer’s instructions. Quantitative PCR was performed using Takyon® No ROX SYBR 2X MasterMix Blue dTTP (Eurogentec, CS-CKIT-PROD). Each 10µl reaction contained 5 µL of 2X MasterMix, 0.2µl cDNA, and 5 pmol of each primer (Supplementary Table 12). Three technical replicates were performed for each of the three independent biological replicates. Ct values were averaged across technical replicates before analysis. Relative transcript abundance was determined by normalizing Ct values to the reference gene, using GAPDH for GFP-LP1 and GFP-LP1m2 transcripts and TIP41 for the lowly expressed iCHS transcripts. ΔCt values were converted to relative expression values using the 2^−ΔCt^ method. For mRNA decay assays, relative expression values were further normalized to the corresponding T0 sample.

### *ccr4a/b d*ecay rate assays

WT and *ccr4a/b* seedlings were grown vertically for 5 days on half-strength Murashige and Skoog media with 1% sucrose 0.8% agar and continuous 70 µmol m^-2^ s^-1^ light. For preincubation, 40 seedlings were transferred to a 35-mm Petri dish containing 3 mL of incubation buffer (15 mM sucrose, 1 mM PIPES, pH 6.25, 1 mM KCl, and 1 mM sodium citrate) and incubated for 20 min at 125 rpm. Following preincubation, cordycepin was added to a final concentration of 1 mM by adding 30 µL of a 100 mM stock solution in DMSO, followed by immediate mixing. Seedlings were then subjected to three rounds of vacuum infiltration at room temperature under ambient laboratory light. Samples were flash-frozen in liquid nitrogen at 0, 15, 60, or 240 min after the first vacuum release and stored at -80 °C until RNA extraction. Unless otherwise noted, all steps were performed at 21-22 °C in the growth chamber.

Total RNA was extracted from pulverized, flash-frozen whole seedlings using the Quick-RNA Plant Miniprep Kit (Zymo Research) according to the manufacturer’s instructions. Residual genomic DNA was removed by treatment with DNase I (RNase-Free; New England Biolabs).

RNA quality assessment, library preparation, and sequencing were performed by the Huntsman Cancer Institute Genomics Core at the University of Utah. Total RNA (100-500 ng per sample) was depleted of cytoplasmic, mitochondrial, and chloroplast rRNA using the Ribo-Zero Plant depletion system. Stranded RNA-seq libraries were prepared using the Illumina TruSeq Stranded Total RNA Library Prep Kit with Ribo-Zero Gold. Individual libraries were normalized to 10 nM, pooled in equimolar amounts, chemically denatured, and sequenced on an Illumina NovaSeq X instrument using the NovaSeq X Series 10B Reagent Kit to generate 151 × 151 bp paired-end reads.

### Data processing and RNA decay rate modeling

Adapter sequences (Read 1: AGATCGGAAGAGCACACGTCTGAACTCCAGTCA, Read 2: AGATCGGAAGAGCGTCGTGTAGGGAAAGAGTGT) were trimmed from paired-end sequencing reads using Cutadapt. Libraries were aligned to the Arabidopsis TAIR10 genome sequence^55^ using HISAT2. Strand-specific transcript-aligned reads were counted based on TAIR10 gene annotations using the R function summarizeOverlaps of the GenomicAlignment*s* package in “union” mode. Library counts were scaled to correct for global RNA reduction using abundances of 30 stable reference genes: AT1G26630, AT1G57720, AT1G78900, AT2G07671, AT2G07687, AT2G07727, AT2G21170, AT2G33040, AT3G11630, AT3G55440, AT4G38970, AT5G08670, AT5G08690, AT5G48300, AT5G53300, ATCG00140, ATCG00490, ATCG00570, ATCG00580, ATCG00600, ATCG00680, ATMG00060, ATMG00070, ATMG00160, ATMG00220, ATMG00280, ATMG00410, ATMG00730, ATMG01170, ATMG01320. RNA decay rates were estimated by maximum likelihood modeling as previously described^19^ using the *RNAdecay* package. RNA half-lives (*t*_1/2_) were calculated from the decay rates and capped at a maximum value of 1,440 min.

### Western blot

Proteins were extracted using Tri-Reagent (MRC, TR118-100) following the manufacturer’s instructions. Protein samples were separated by 10% SDS polyacrylamide gel electrophoresis and transferred onto a 0.45µm PVDF membrane (Millipore; IPVH00010). For detection of PAB2 and UGPase, membranes were incubated with the respective primary antibodies diluted 1:10,000. Anti-PAB2 antibody^56^ and anti-URT1 antibody^35^ was incubated for 1 h at room temperature, whereas anti-UGPase antibody (Agrisera, AS14 2813) was incubated overnight at 4°C. Membranes were then incubated with horseradish peroxidase (HRP)-conjugated goat anti-rabbit secondary antibody (1:10,000) for 30 min at room temperature. GFP fusion proteins were detected directly using an HRP-conjugated anti-GFP antibody (Miltenyi Biotec, 130-091-833, lot no. 5260105459) diluted 1:10,000 and incubated for 1 h at room temperature.

### Development of the mathematical model

#### System of equations

The model describes the evolution of two populations of mRNAs of tail length *n*: actively deadenylating molecules (state *F_n_*) and molecules committed to degradation (state *G_n_*). The time evolution of both states is governed by the following system of ordinary differential equations:

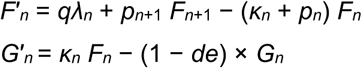

The eigenvalues (−(*κ_n_* + *p_n_*) and −(1 − *de*)) of the matrix governing these equations being strictly negative, all solutions converge to the unique steady state obtained by setting *F*′*_n_* = *G*′*_n_* = 0. This yields the following closed-form expressions for the steady state:

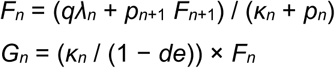

The first expression can be iterated from the maximum tail length (230 nt) downward to yield an exact, fully explicit solution for *F_n_* at every length. The total number of mRNAs of tail length *n* at steady state is then *F_n_* + *G_n_*.

#### Rates and parameters

- Production rate *q* and entry length distribution *λ_n_*. The entry length distribution *λ_n_* is a negative binomial distribution (size parameter 20) with a user-specified mean poly(A) tail length *λ*, normalized over the modelled tail lengths (0–230 nt), and the incoming flow at tail length *n* is *qλ_n_*, where *q* is a user-specified total production rate. Varying *q* scales the absolute abundance of all mRNA species equally but leaves the normalized tail length distribution unchanged.
- Deadenylation rate *p_n_*. The deadenylation rate is computed as *p_n_* = *pc4_n_* × *p*^PABP^*_n_* × *p*^U^*_n_*, where *pc4_n_* is a linear interpolation between the user-entered CCR4-NOT efficiency *pc4* and a 20% increase of this value at longer tail lengths, reflecting CCR4 processivity. *p*^PABP^*_n_* encodes the slowing effect of PABP binding: it equals 1 except within 12 nt of the first, second and third PABP toeprints (20, 45 and 70 nt), where it dips along a truncated Gaussian profile (sd = 5 nt) to 1 − *ppabp1*/2, 1 − *ppabp2*/2 and 1 − *ppabp3*/2, respectively, *ppabp1*, *ppabp2* and *ppabp3* being user-defined PABP binding strengths between 0 and 1. *p*^U^*_n_* encodes the contribution of uridylation to reducing deadenylation speed: *p*^U^*_n_* = 1 − *P*^Ut^*_n_* × *pu* × 0.5, where *P*^Ut^*_n_* is a length-dependent uridylation probability factor that is maximal (equal to 1) for short tails up to ∼20 nt and decays for longer tails, with the length at which it starts to decay shifting with *pc4* to reflect the co-regulation of deadenylation and uridylation observed experimentally, and *pu* is a user-defined uridylation efficiency, which scales the overall level of uridylation (*P*^Ut^*_n_* × *pu* is the probability that an mRNA with a tail of length *n* is uridylated).
- Decapping rate *κ_n_*. The decapping rate is modeled as a linear combination of a basal term and a uridylation-driven term: *κ_n_* = (1 − *P*^Ut^*_n_* × *pu*) × *Ψ_n_* + *P*^Ut^*_n_* × *pu* × 0.5, where *Ψ_n_* is a shape function composed of a Gaussian centered at tail length zero (sd = 6 nt) plus a small constant floor (5 × 10^−5^), normalized so that *Ψ*_1_ = 1. This captures the strong enrichment of decapping initiation at very short poly(A) tails, with a low background probability at all lengths.
- Elimination delay *de*. A single transcript-specific constant reflecting the time between decapping initiation and complete mRNA elimination. This parameter is uniform across all tail lengths in the base model.

#### Population-level simulations

To simulate the weighted poly(A) tail distribution of a heterogeneous transcript population, 2,000 individual mRNA profiles were generated for each genotype by sampling parameter sets from the following distributions: *λ* from a negative binomial distribution (mean 140 nt, size 26); *pc4* from a Gaussian (mean 0.8, sd 0.05) clipped to [0, 1]; *pu* from a Gaussian (mean 0.1, sd 0.01) clipped to [0, 0.2]; *de* from a Uniform(0.5, 1); and *ppabp1*, *ppabp2* and *ppabp3* from Gaussians (means 0.8, 0.25 and 0.1; sd 0.10, 0.08 and 0.05, respectively) clipped to [0, 1]. Mutants were simulated by setting the mean of *pc4* to 0.15 (*ccr4a/b*), the mean of *pu* to 0.02 (*urt1*), both (*urt1 ccr4a/b*), or the lower bound of *de* to 0.85 (*xrn4*). For each parameter set, the steady-state solution was computed analytically. The resulting profiles were normalized to unit area and averaged, weighted equally across all parameter sets, to produce the aggregate population-level distribution.

### Statistical analysis

All statistical analyses were performed using R (v. 4.5.2) on RStudio (2026.01.0+392). Poly(A) tail length distributions were compared using a tail-length-resolved linear modeling approach. For each replicate and condition, poly(A) tail length fractions were smoothed using a centered rolling mean (window size = 5 nt; zoo package v1.18-15), and linear models were fitted independently at each tail length with genotype or treatment as the explanatory variable. Pairwise comparisons were performed using estimated marginal means (emmeans package v2.0.3), and p-values were adjusted for multiple testing using the Benjamini-Hochberg false discovery rate (FDR) procedure.

For quantitative molecular traits (e.g., peak positions, percentages of short poly(A) tails, median uridylated tail lengths), linear mixed-effects models were fitted using the lme4 package, with genotype as a fixed effect and gene or biological replicate, as appropriate, as random effects. When required, percentage data were arcsine square-root transformed prior to analysis to improve homoscedasticity and normality. Fixed effects were assessed by analysis of variance using either Satterthwaite’s or Kenward-Roger’s approximation for degrees of freedom, and pairwise comparisons were performed using estimated marginal means (emmeans package v2.0.3). For analyses not requiring random effects (e.g., global uridylation percentages), linear models were fitted using the stats package (v4.5.2), followed by Tukey-adjusted pairwise comparisons.

Plant fresh weight and leaf area were analyzed using generalized linear mixed-effects models with a Gamma error distribution and log-link function, including genotype as a fixed effect and biological replicate as a random effect.

### Other analyses

All plots were generated using R (v.4.4.1) and the R package ggplot2 (v. 4.0.3) on RStudio (v. 2024.04.2+764). Boxplots shown in the paper display the median, first and third quartiles (lower and upper hinges), the largest value within 1.5 times the interquartile range above the upper hinge (upper whisker) and the smallest value within 1.5 times the interquartile range below the lower hinge (lower whiskers). Publicly available mRNA half-life and translational engagement data were retrieved from^19,20^. Poly(A) tail length analysis of Jia *et al.* data^8^ was performed using read-info file available on China National Center for Bioinformation with accession OMIX881. Gene Ontology (GO) enrichment analysis was performed using the PANTHER Overrepresentation Test (release 20240807) with the GO Ontology database (released October 5, 2025). The list of up and down-regulated mRNAs was tested against the list of all detected mRNAs in RNAseq analyses, using Fisher’s exact with an adjusted p-value of 0.05 (FDR) as threshold of significance.

The authors used AI tools to improve the readability and language of the manuscript. The authors reviewed and edited the content as needed and take full responsibility for the content of the publication.

## Data and code availability

• Mapping files (.bam) for the FLEP-seq2 and Nano3’RACE datasets, as well as RNA-seq datasets generated from Arabidopsis rosette leaves in this study, have been deposited in the Sequence Read Archive (SRA): accession number PRJNA1505113.

• RNAseq datasets for decay-rate analysis in WT and *ccr4a/b* seedlings have been deposited in NCBI’s Gene Expression Omnibus: accession number GSE350911.

• Bioinformatic pipelines and scripts are available on https://github.com/jackson-peter/FLEPseq2 (FLEP-seq2, chemistry 9), on https://git.unistra.fr/hzuber/FLEPseq2 (FLEP-seq2, chemistry 10) and on https://github.com/jackson-peter/NanoRACE/ (Nano3’RACE), and are publicly available as of the date of publication.

• The polyADS model, including the source code of the model, of its interactive application and of the scripts generating the model figures, is archived at Zenodo (https://doi.org/10.5281/zenodo.24334122).

• Raw images associated with the figures in the paper have been deposited at Zenodo (https://doi.org/10.5281/zenodo.24714780).

## Contributions

DG conceived, supervised the research and acquired funding; HZ performed research, analyzed the data, contributed to research supervision, supervised all bioinformatics analyses, and acquired funding; AC, NES and HQ designed and developed the polyADS model; HL analyzed the data and produced the figures; PG performed experiments related to PSE characterization, including data analysis, with the assistance of ADAAS, IB and EU; QS performed experiments related to *ccr4a/b* mutant characterization, including data analysis, with the assistance of EU, CDA and AG; LG, HY, MD, JP, DaG. and DP produced and/or analyzed FLEP-seq2 libraries; HL, PN and TC performed experiments related to *rh6/8/12* mutant characterization; RSS and LES performed and analyzed *ccr4a/b* decay rate analyses; AA from IBMP’s Gene Expression Analysis platform provided assistance with Nanopore sequencing.

---

**Supplementary Fig. 1.**
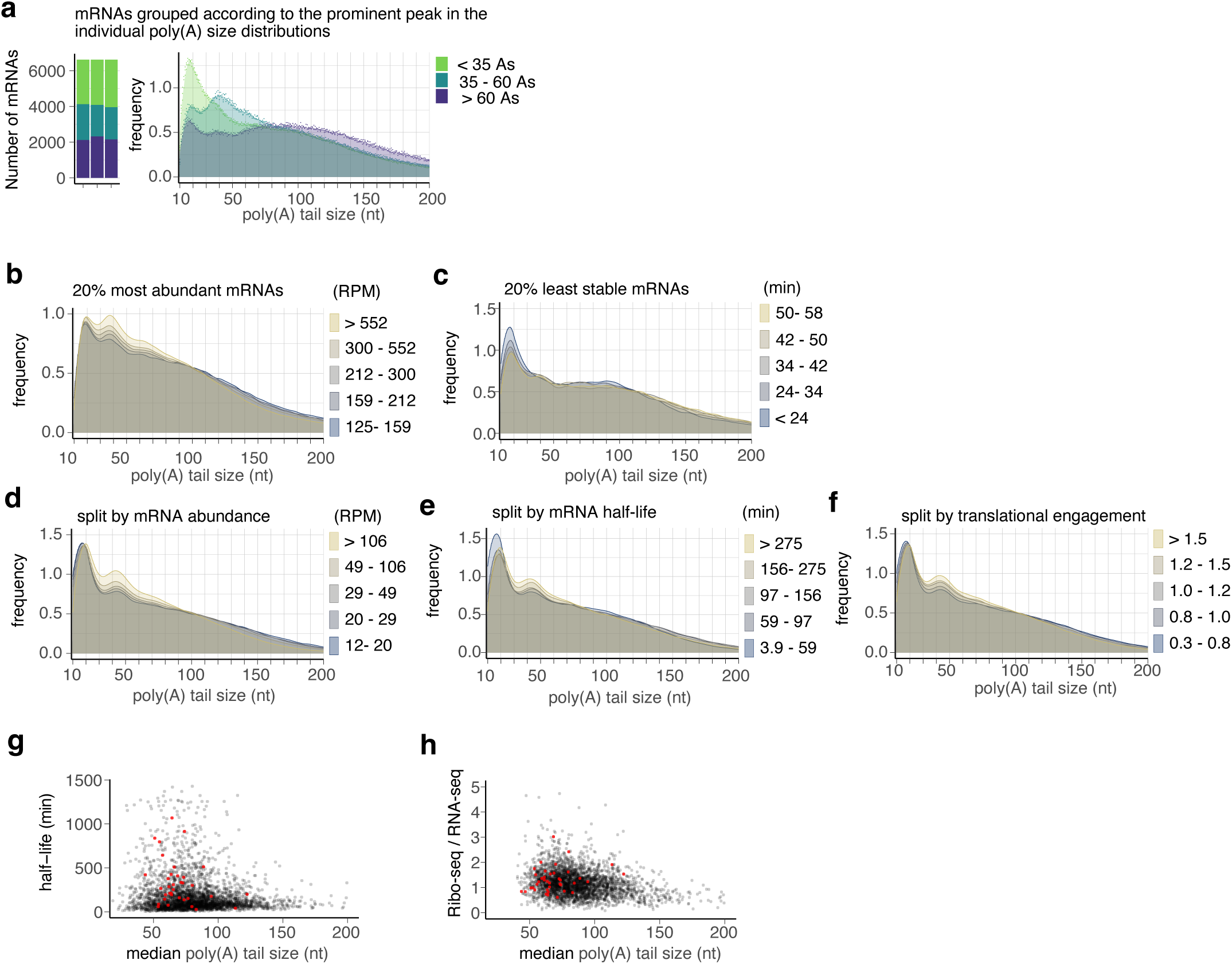
Poly(A) size distributions in WT seedlings. **a**, Prominent peaks in the individual poly(A) tail size distributions were determined for each of the 6622 mRNAs in the seedling dataset. The bar plot on the left shows the number of mRNAs with a prominent peak < 35 As, between 35 and 60 As or > 60 As. The weighted poly(A) size distribution for each group is shown on the right. Each dot shows the frequency (in %) of a specific poly(A) tail size (in nt) in one replicate. The border of the colored area shows the mean of three biological replicates. **b**, Weighted poly(A) tail size distributions for the 20% most abundant mRNAs in the seedling FLEP-seq2 dataset split into quantiles by their relative abundance (in RPM). **c**, Weighted poly(A) tail size distributions of the 20% least stable mRNAs split into quantiles using mRNA half-life data from^19^ **d-f**, Same analysis as shown in Fig. 1 d, f, h for 7601 mRNAs detected with ≥ 50 reads in two replicates from a previously published FLEP-seq2 dataset generated from whole seedlings^8^. **g, h**, Same dot plots as in Fig. 1 e and g, the red dots highlight the 40 most abundant mRNAs shown in Supplementary Fig. 2. Details for statistical analyses are shown in Supplementary Table 1.

**Supplementary Fig. 2.**
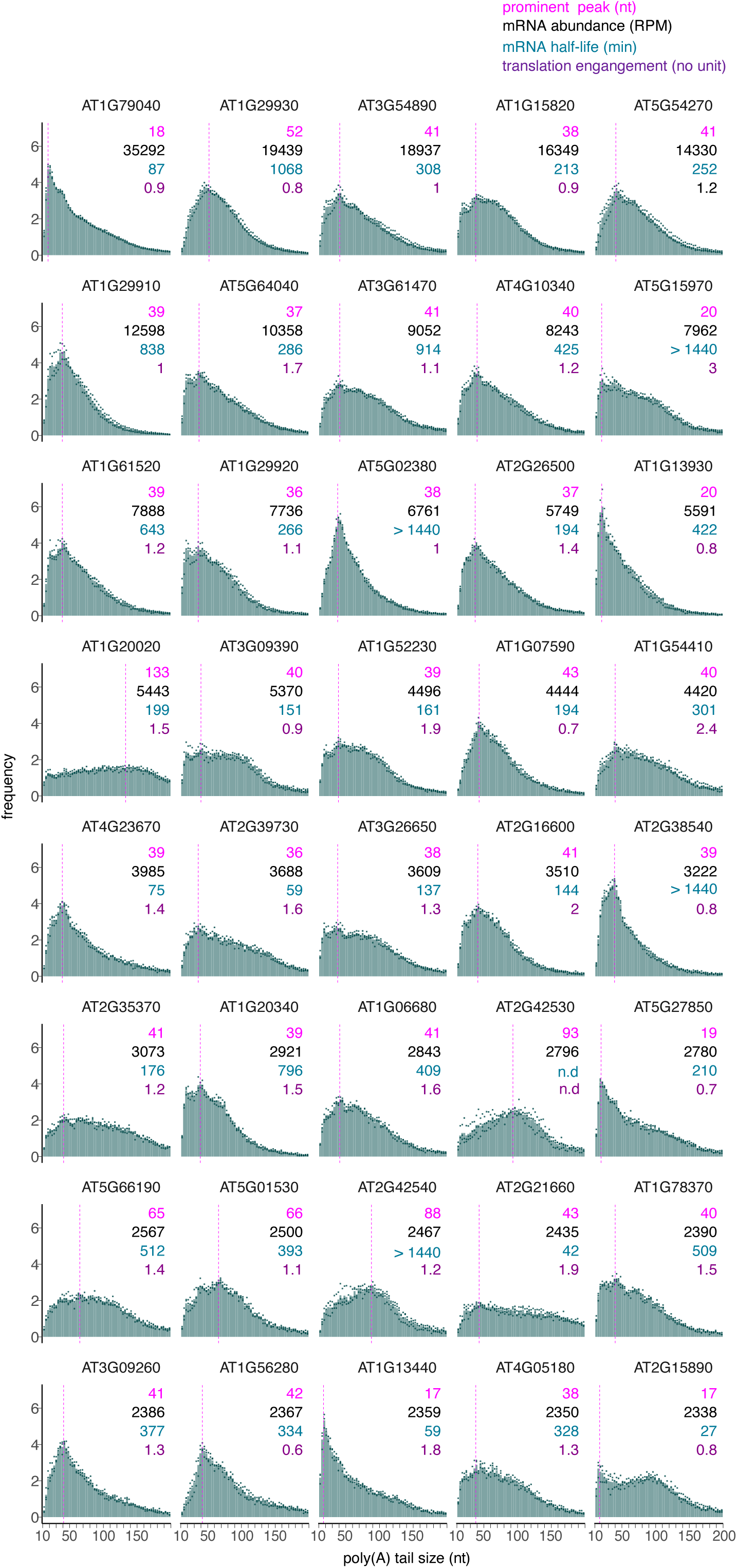
Poly(A) profiles of abundant mRNAs. Poly(A) tail size distributions of the 40 most abundant mRNAs detected in the FLEP-seq2 datasets from seedlings. The dots show the frequency (in %) for poly(A) tail size bins of 3 nt for individual replicates. The bars represent the mean of three biological replicates. The dashed vertical line indicates the most prominent peak determined by calculating the local maxima in the density estimation across the pooled data from three replicates. The numbers on the top right of each panel indicate, from top to bottom: prominent peak in the size distribution (in nt), relative mRNA abundance (in RPM), mRNA half-life (in min, dataset from^19^), and translation engagement (no unit, dataset from^20^).

**Supplementary Fig. 3.**
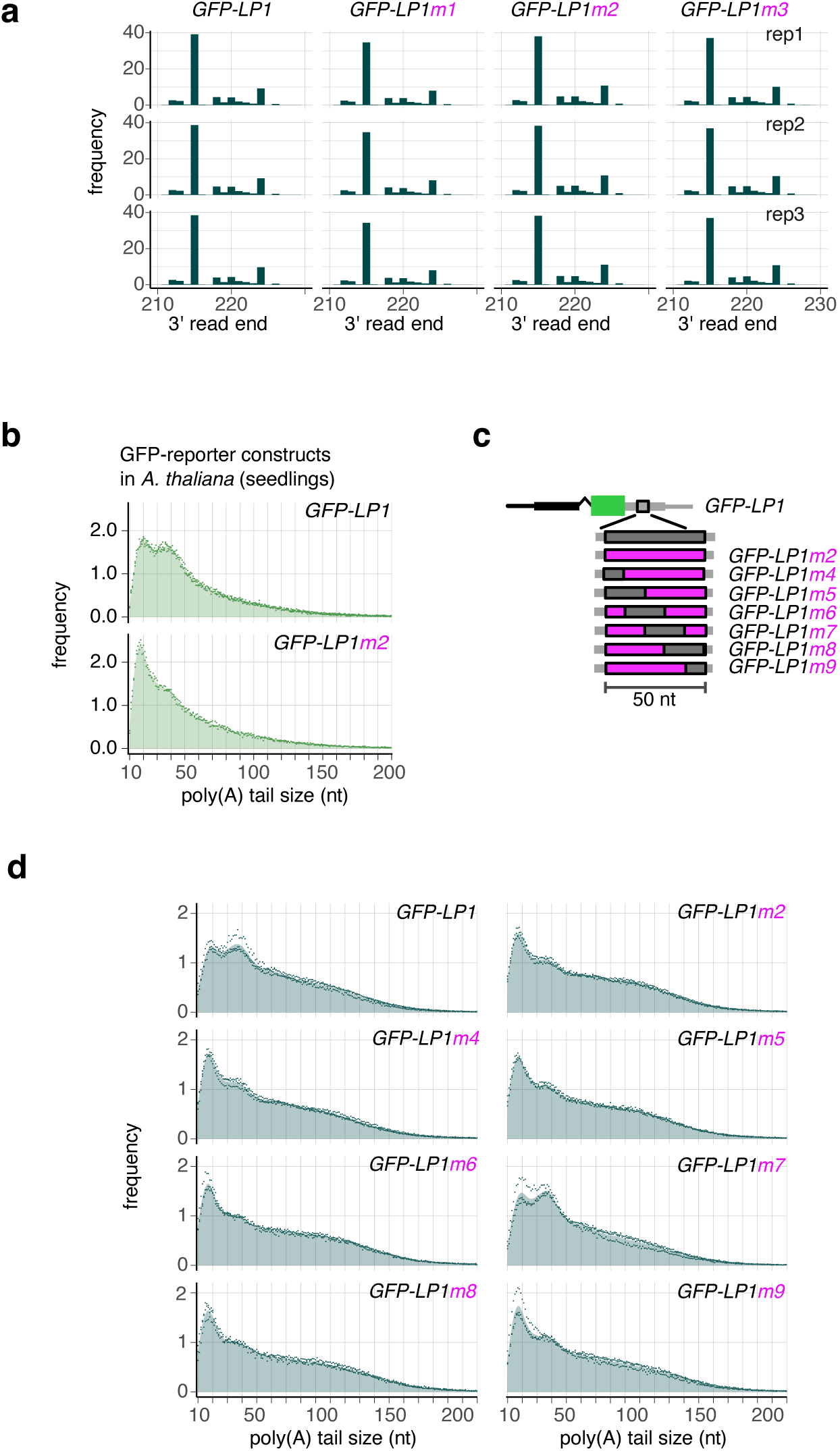
Mutation of *LP1* PSE affects poly(A) profiles but not the frequency of polyadenylation sites. **a**, Frequency (in%) of polyadenylation sites detected upon transient expression of the GFP reporter with the wild-type or mutated versions of *LP1* 3’ UTR. The x-axis indicates the distance from the first nucleotide after the stop codon. **b**, Poly(A) size profiles determined by Nano3’RACE of the indicated *GFP* reporter mRNAs with WT or mutated 3’ UTR in *Arabidopsis* transgenic lines using seedlings as starting material. Each dot shows the frequency (in %) of a specific poly(A) tail size (in nt) in one replicate. The border of the colored area shows the mean of three biological replicates for *GFP-LP1* and two biological replicates for *GFP-LP1m2*. **c**, Diagram showing the reporter mRNAs. The black line represents the promoter and the 5’ UTR of the Arabidopsis *UBIQUITIN 10* gene. The intron of the petunia chalcone synthase gene is indicated as bent line. The green block represents the sequence encoding GFP. The grey line represents the 3’ UTR of Arabidopsis *LP1*. The framed box indicates the location of the sequence that was altered for the experiment shown in d. The dark grey and magenta blocks indicate the wild-type sequence of the *LP1* and *DRT112*, respectively. **d**, Poly(A) size distributions determined by Nano3’RACE upon transient expression of the indicated reporter mRNAs in *N. benthamiana*. Each dot shows the frequency (in %) of a specific poly(A) tail size (in nt) in one replicate. The border of the colored area shows the mean of three biological replicates. Details for statistical analyses are shown in Supplementary Table 3.

**Supplementary Fig. 4.**
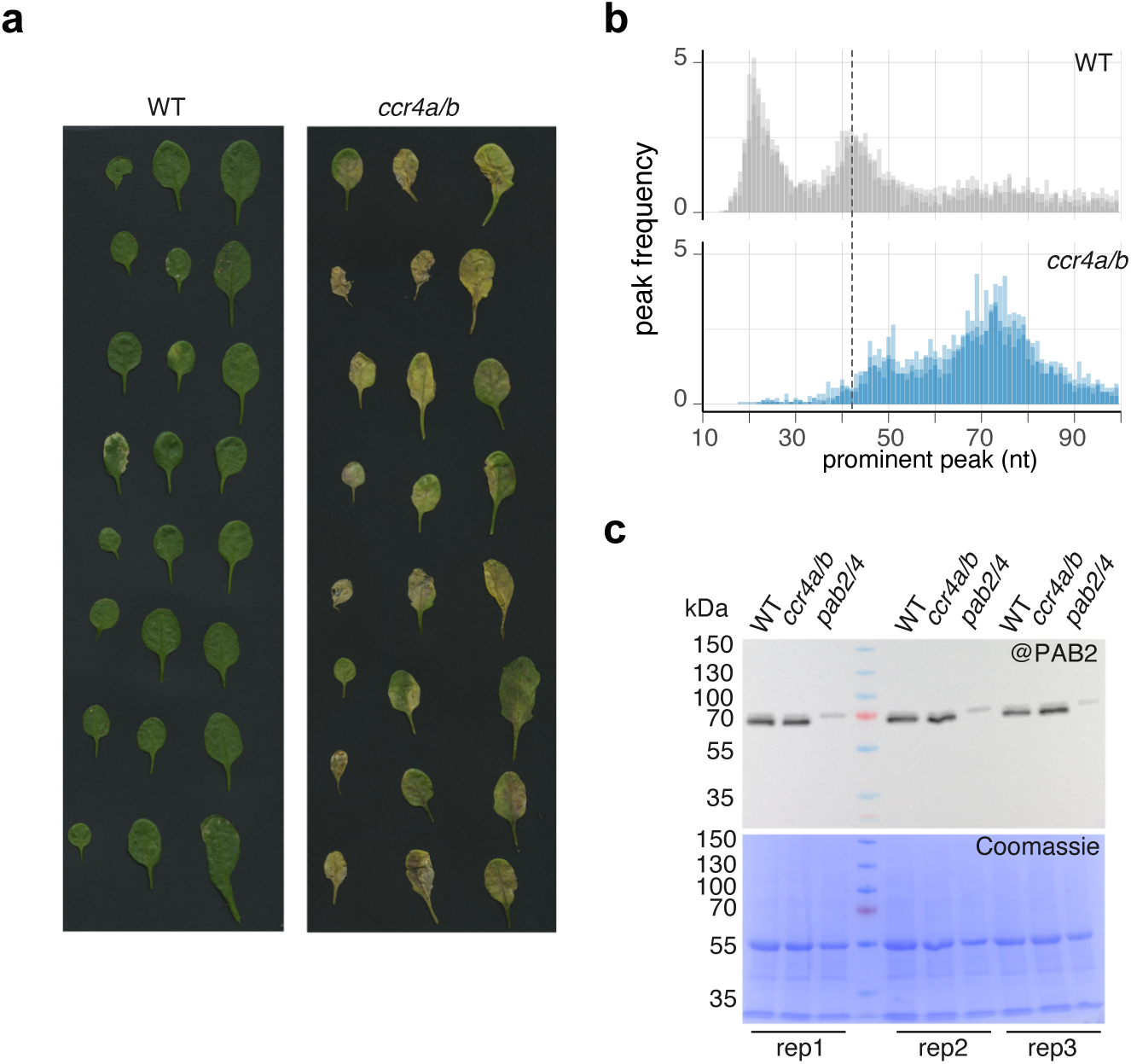
Phenotypes of *ccr4a/b* mutants. **a**, Early senescence of older leaves in *ccr4a/b* plants as compared to WT. Each row shows the three first true leaves of 6-week-old wild-type (WT) and *ccr4a/b* plants. **b**, Repartition of prominent peaks detected in the poly(A) size distribution profiles of 1584 individual mRNAs that were supported by at least 150 reads in each FLEP-seq2 library of WT and *ccr4a/b* rosette leaves. The three replicates are shown by superimposed bars of equal opacity. Details for statistical analyses are shown in Supplementary Table 4. **c**, Immunostaining using an anti-PAB2 antibody of rosette leaf proteins extracted from three biological replicates of WT, *ccr4a/b* and *pab2/4* plants. The main band corresponds to PAB2, and the upper faint band, directly above the main band, to PAB4 and PAB8. An image of Coomassie stained membrane serves as a loading control. Migration of molecular weight standards are indicated on the left in kDa.

**Supplementary Fig. 5.**
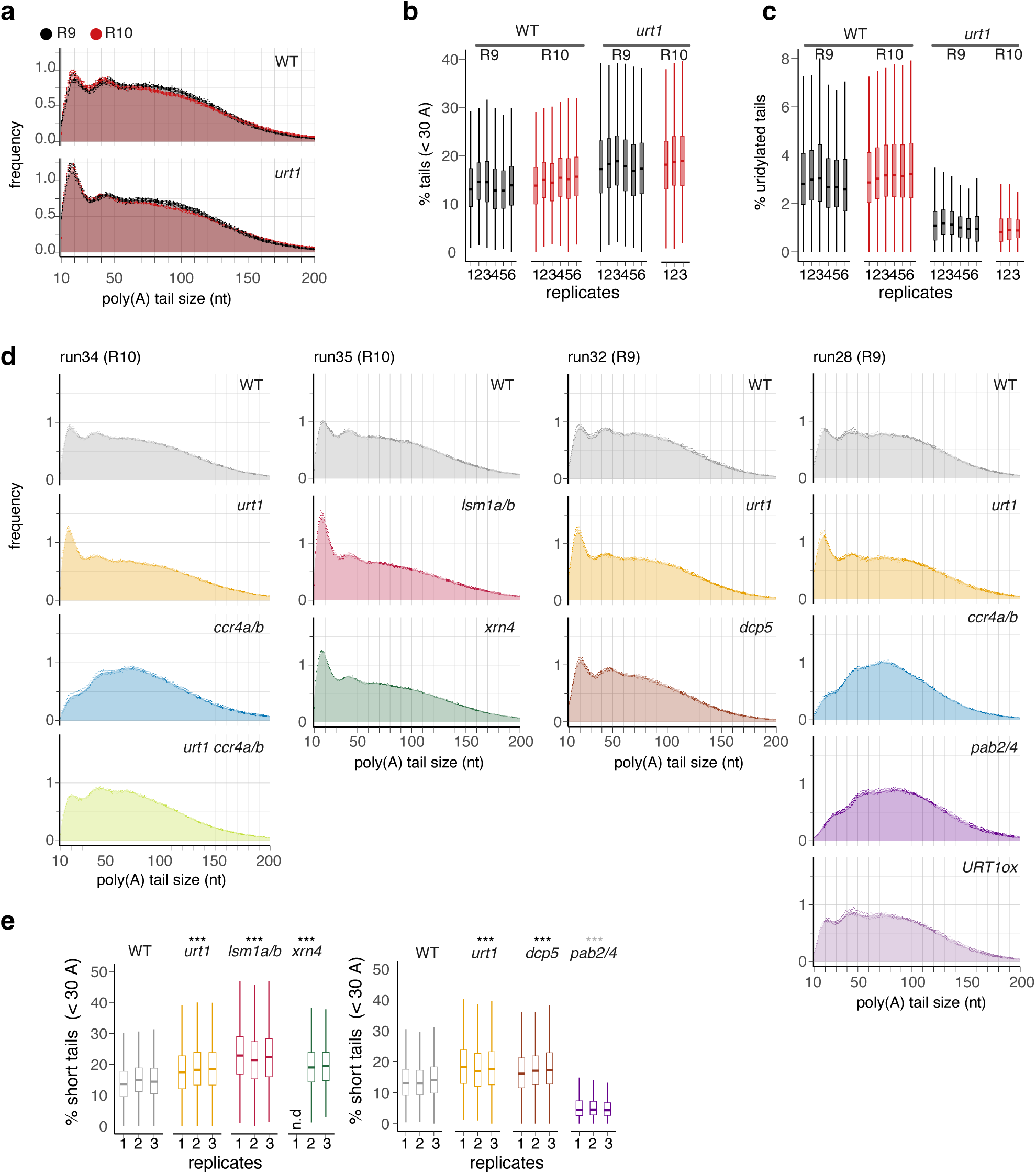
Comparison of poly(A) size distributions obtained with Oxford Nanopore chemistries R9 and R10. **a**, Weighted poly(A) tail size distribution for WT and *urt1* samples analyzed using Oxford Nanopore R9 (black) and R10 (red) chemistries. The dataset contained 2125 mRNAs with ≥ 50 reads in each library. Six biological replicates of both WT and *urt1* were analyzed by R9. The R10 runs comprised six replicates for WT, and three replicates for *urt1*. **b**, **c** Boxplots showing the percent of tails with less than 30 As (b) and the percentage of uridylated reads (c) per mRNA for WT and *urt1* samples analyzed using Oxford Nanopore R9 (black) and R10 (red) chemistry. **d**, Weighted poly(A) tail size distributions for the common mRNAs with ≥ 50 reads per library for each of the independent nanopore runs that were used in this study. Each panel shows three biological replicates except for (R10) *xrn4* and (R9) *ccr4a/b,* for which only two replicates had sufficient read counts. **e**, Boxplots showing the proportion of reads with tails < 30 As for mRNAs with > 50 reads in each library. Samples with significantly higher and lower proportions of short-tailed reads than the respective WT are marked by *** in black and grey, respectively (p-value < 0.001, linear mixed-effects model on arcsine-square root transformed percentages). n.d., not determined. Details for statistical analyses are shown in Supplementary Table 6.

**Supplementary Fig. 6.**
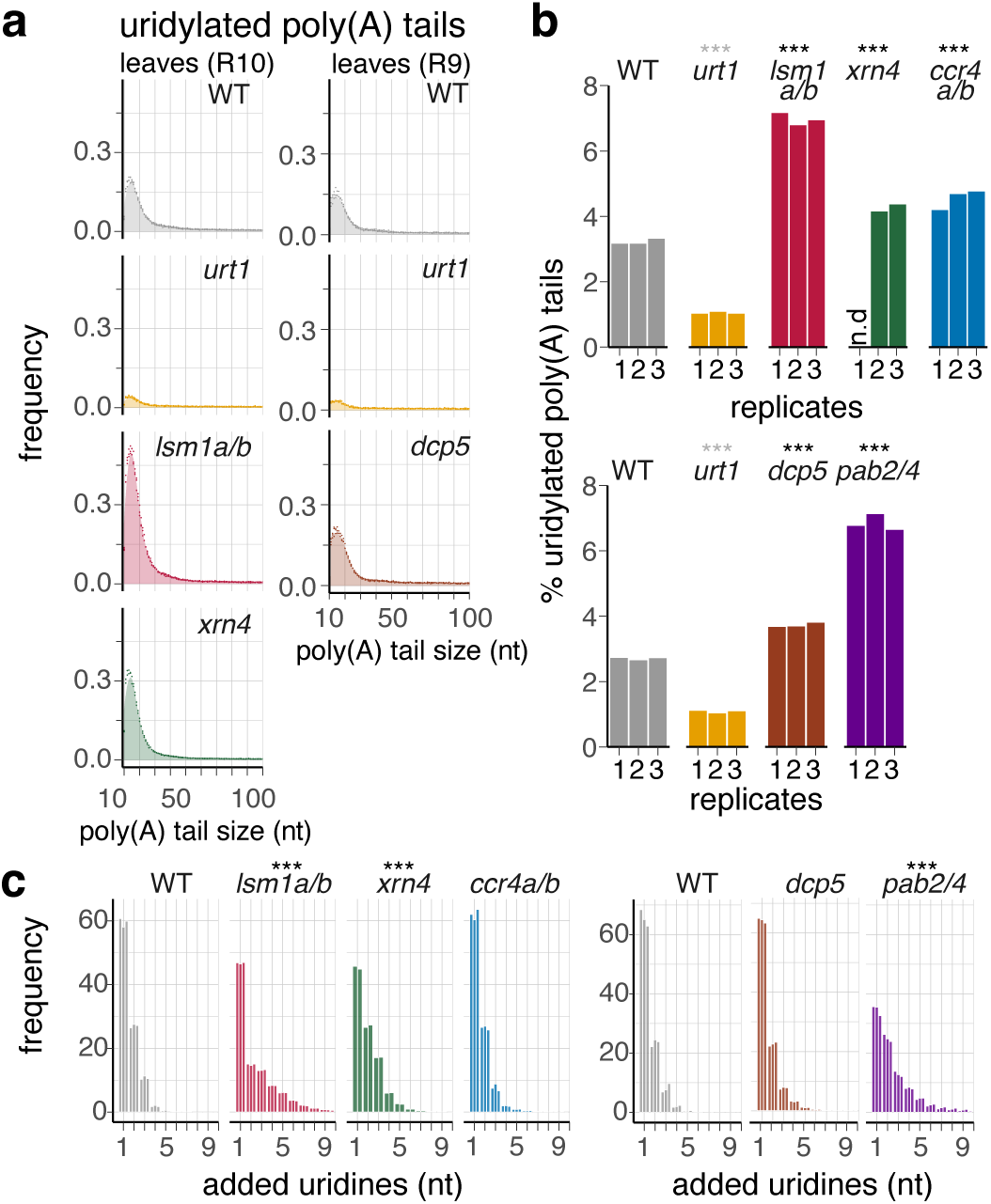
Analysis of uridylated poly(A) tails. **a**, Weighted size distribution of uridylated poly(A) tails in the indicated genotypes analyzed by R10 or R9 Oxford Nanopore chemistry. Each dot shows the frequency (in %) of a specific poly(A) tail size (in nt) in one replicate. The border of the colored area shows the mean of three biological replicates. **b**, Proportion of uridylated reads (in % of total) for each library. The samples with significantly higher and lower uridylation rates than WT are marked by *** in black and grey, respectively (p-value < 0.001, linear model on arcsine-square root transformed percentages). n.d., not determined. **c**, Number of uridines detected at the 3’ end of uridylated poly(A) tails for each library. Differences were assessed using a linear model on arcsine-square root transformed percentages of U-tails longer than 2 Us. ***, p-value < 0.001. Only mRNAs supported by ≥ 50 reads per library were taken into account. Details for statistical analyses are shown in Supplementary Table 8.

**Supplementary Fig. 7.**
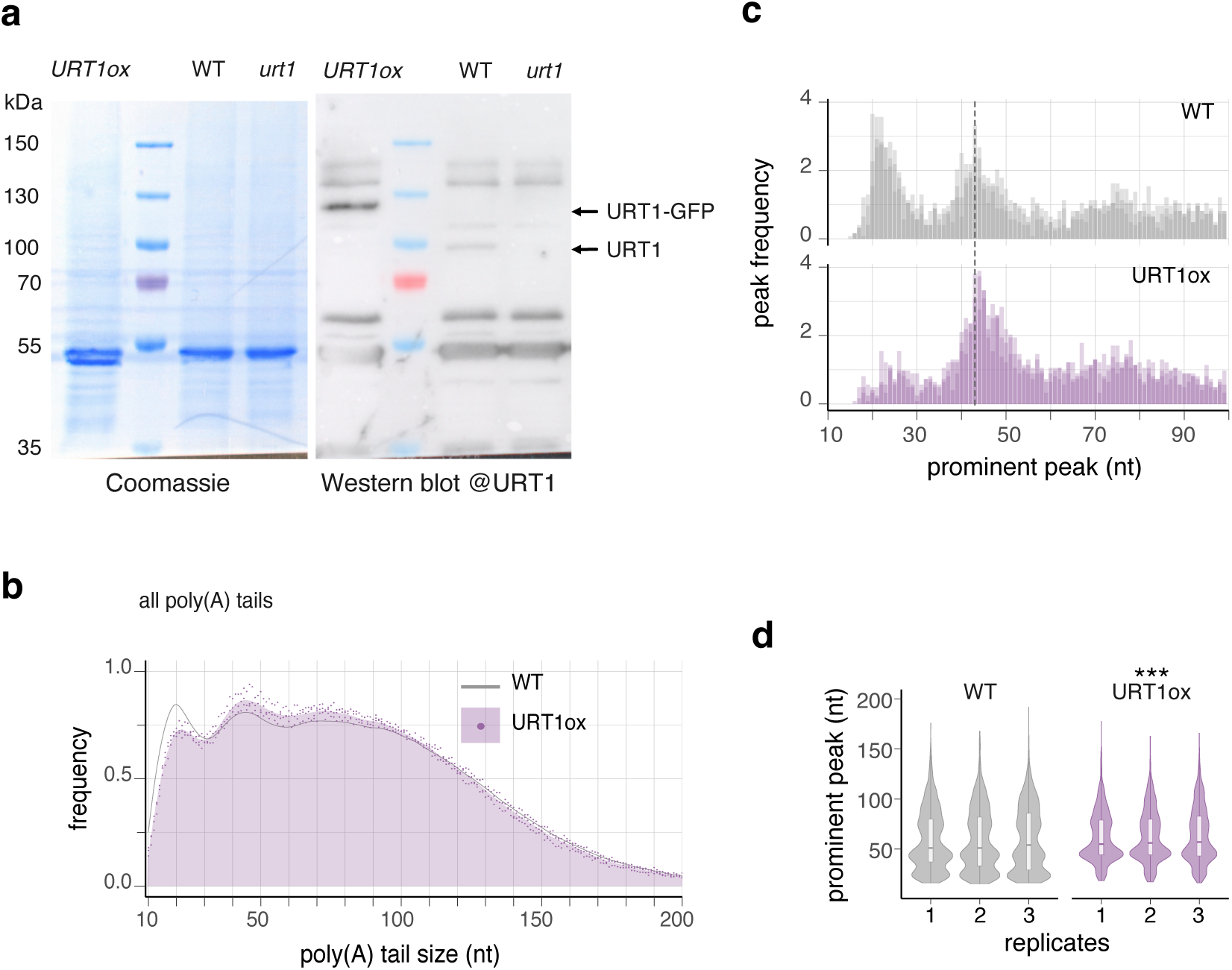
URT1 overexpression. **a**, Immunostaining of protein extracts from WT, *urt1* and URT1ox rosette leaves using an anti-URT1 antibody. The URT1ox line corresponds to the *urt1-1* mutant overexpressing URT1 fused to GFP. **b,** Size distribution of all poly(A) tails (including uridylated and non-uridylated tails) in the URT1ox line. Each dot shows the frequency (in %) of a specific poly(A) tail size (in nt) in one replicate. The border of the colored area shows the mean of three biological replicates. The profile obtained in WT is indicated as a line (mean of three replicates). **c**,**d** Repartition of prominent peaks detected in the poly(A) size profiles of the 1238 individual mRNAs supported by at least 150 reads in each library for WT and URT1ox. In c, the three replicates are shown by superimposed bars of equal opacity. Size differences of prominent peaks were assessed using a linear mixed-effects model. ***, p-value < 0.001. Details for statistical analyses are shown in Supplementary Table 9.

**Supplementary Fig. 8.**
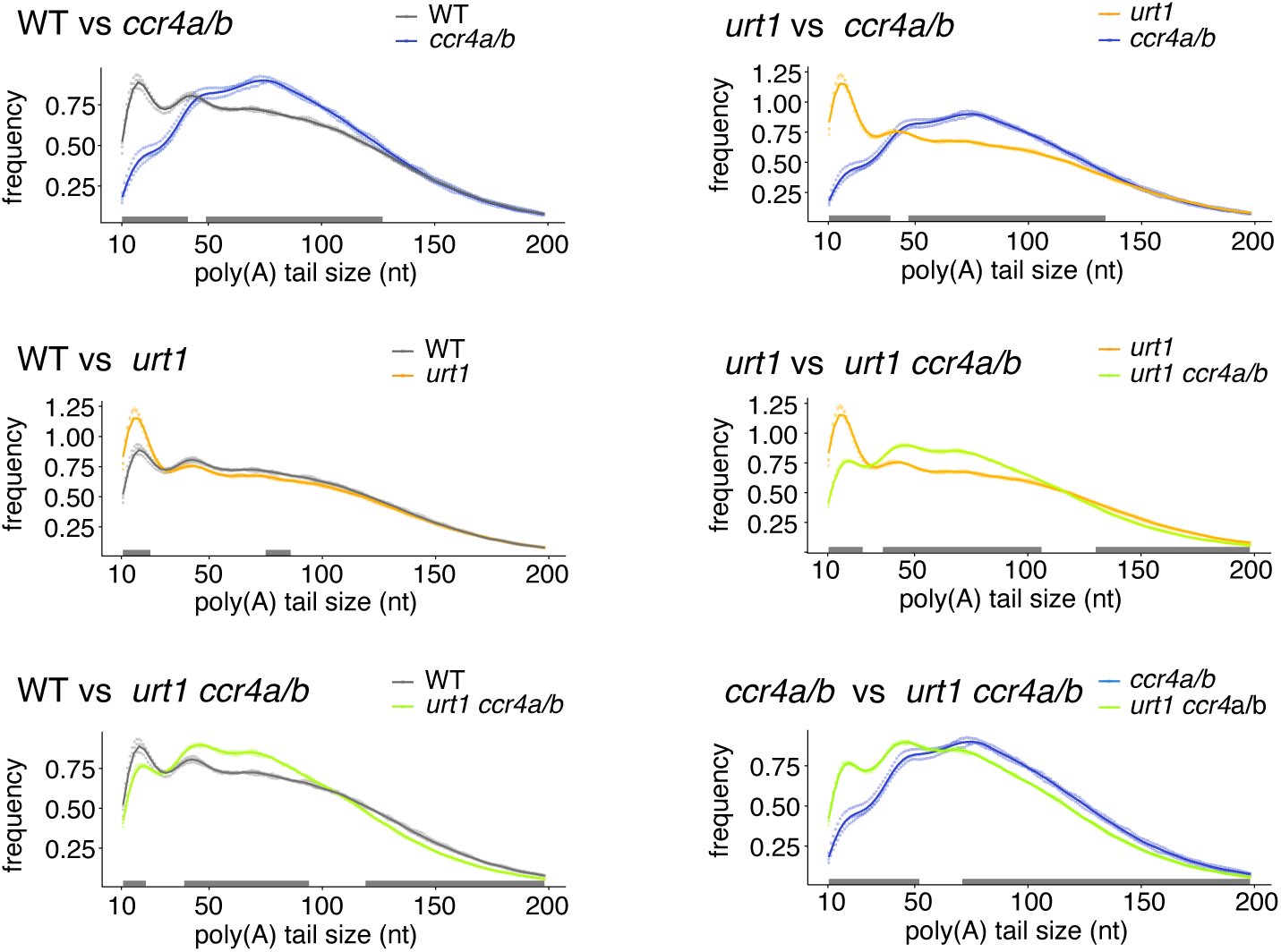
Pairwise comparisons of the poly(A) profiles shown in Fig. 10. Each dot shows the frequency (in %) of a specific poly(A) tail size (in nt) in one replicate. The lines show the mean of three biological replicates. Grey bars indicate the part of the distributions that are significantly different for the respective comparisons assessed using a tail-length-resolved linear modeling approach. Details for statistical analyses are shown in Supplementary Table 10.

**Supplementary Fig. 9.**
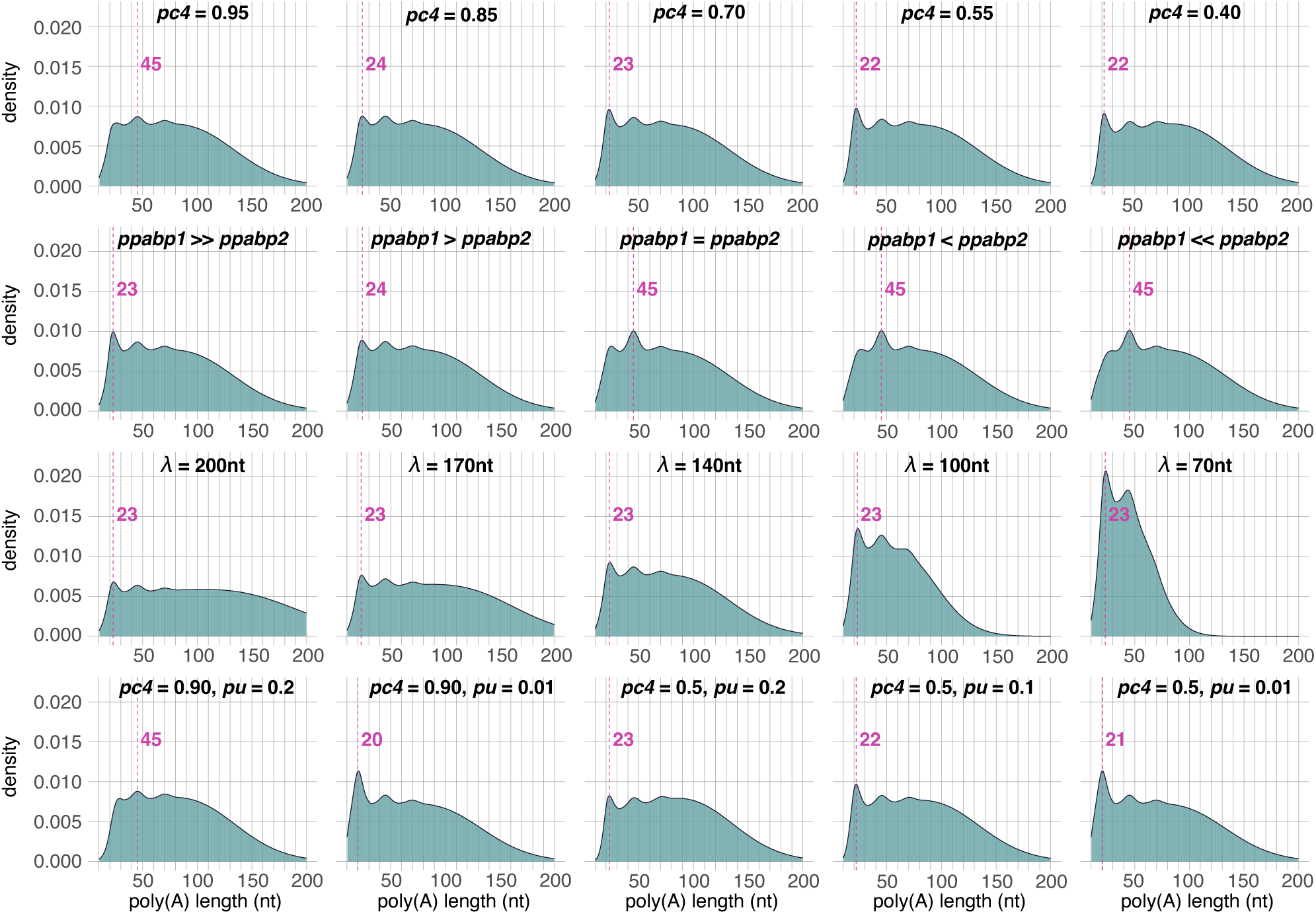
Diversity of poly(A) tail length profiles across the parameter space of the polyADS model. Each panel shows the steady-state poly(A) tail length distribution (density, y-axis) predicted by the model as a function of tail length (x-axis, 0-200 nt), with the dashed magenta line and adjacent number marking the dominant peak. Unless otherwise indicated, all parameters other than the one being varied are held at their default values. Row 1: the *pc4* parameter, which sets the strength of CCR4-NOT–mediated deadenylation, is decreased from 0.95 to 0.40; the peak position decreases correspondingly, from 45 nt to 22 nt, with the profile also becoming more structured as the influence of PABP occupancy becomes more visible relative to CCR4-NOT activity. Row 2: the relative preponderance of PABP binding at the first two occupancy peaks is varied from *ppabp1* ≫ *ppabp2* to *ppabp1* ≪ *ppabp2*, showing how this balance redistributes tail lengths between the corresponding peak positions. Row 3: the mean poly(A) tail length at the mRNA’s entry into the cytoplasm (*λ*) is decreased from 200 nt to 70 nt, showing how shorter length of newly exported tails lead to drastically sharper poly(A) profiles. Row 4: the efficiency of URT1-dependent uridylation (*pu*) is varied at two levels of CCR4-NOT efficiency (*pc4* = 0.90 and *pc4* = 0.5), illustrating how decreasing uridylation leads to shorter poly(A) distributions with sharper first peak.

## Bibliography

1. Passmore, L.A., and Coller, J. (2022). Roles of mRNA poly(A) tails in regulation of eukaryotic gene expression. Nat Rev Mol Cell Biol 23, 93–106. 10.1038/s41580-021-00417-y.

2. Lee, M., Kim, B., and Kim, V.N. (2014). Emerging roles of RNA modification: m(6)A and U-tail. Cell 158, 980–987. 10.1016/j.cell.2014.08.005.

3. Shu, Y., Li, J., Sun, Z., Li, Y., Zhang, Y., Lu, W., Long, Y., Xia, Y., Zeng, F., Chen, X., et al. (2026). SPARP-seq reveals poly(A) tail length as a signature of ribosome engagement. Nat Struct Mol Biol, 1–10. 10.1038/s41594-026-01944-y.

4. Chang, H., Lim, J., Ha, M., and Kim, V.N. (2014). TAIL-seq: genome-wide determination of poly(A) tail length and 3’ end modifications. Mol. Cell 53, 1044–1052. 10.1016/j.molcel.2014.02.007.

5. Subtelny, A.O., Eichhorn, S.W., Chen, G.R., Sive, H., and Bartel, D.P. (2014). Poly(A)-tail profiling reveals an embryonic switch in translational control. Nature 508, 66–71. 10.1038/nature13007.

6. Lima, S.A., Chipman, L.B., Nicholson, A.L., Chen, Y.-H., Yee, B.A., Yeo, G.W., Coller, J., and Pasquinelli, A.E. (2017). Short poly(A) tails are a conserved feature of highly expressed genes. Nat Struct Mol Biol 24, 1057–1063. 10.1038/nsmb.3499.

7. Brouze, A., Krawczyk, P.S., Dziembowski, A., and Mroczek, S. (2023). Measuring the tail: Methods for poly(A) tail profiling. WIREs RNA 14, e1737. 10.1002/wrna.1737.

8. Jia, J., Lu, W., Liu, B., Fang, H., Yu, Y., Mo, W., Zhang, H., Jin, X., Shu, Y., Long, Y., et al. (2022). An atlas of plant full-length RNA reveals tissue-specific and monocots–dicots conserved regulation of poly(A) tail length. Nat. Plants 8, 1118–1126. 10.1038/s41477-022-01224-9.

9. Gumińska, N., Matylla-Kulińska, K., Krawczyk, P.S., Maj, M., Orzeł, W., Mackiewicz, Z., Brouze, A., Mroczek, S., and Dziembowski, A. (2025). Direct profiling of non-adenosines in poly(A) tails of endogenous and therapeutic mRNAs with Ninetails. Nat Commun 16, 2664. 10.1038/s41467-025-57787-6.

10. Peter, J., Roignant, J., Sacharowski, S., Ubrig, E., Lefèvre, B., Swiezewski, S., Gagliardi, D., and Zuber, H. (2026). The terminal uridylyltransferase URT1 regulates the transcriptome and primary dormancy of seeds. Plant Cell 38, koag019. 10.1093/plcell/koag019.

11. Xiang, K., and Bartel, D.P. (2021). The molecular basis of coupling between poly(A)-tail length and translational efficiency. eLife 10, e66493. 10.7554/eLife.66493.

12. Lei, H., Long, Y., Wu, S., Wang, X., Peng, Y., Liu, Z., Lu, W., Shu, Y., Zhu, H., Zou, M., et al. (2026). Pan-organ poly(A) atlas reveals a post-transcriptional regulatory layer independent of RNA abundance. Nat Commun 17, 5323. 10.1038/s41467-026-71703-6.

13. Chen, Y., Lu, W., He, H., Zheng, L., Pan, X., Sun, T., Bu, F., Fang, Y., Sun, Y., Long, Y., et al. (2026). A kingdom-wide full-length RNA atlas reveals the evolutionary landscapes of plant poly(A) tails. Genome Biol 27, 146. 10.1186/s13059-026-04040-y.

14. Eisen, T.J., Eichhorn, S.W., Subtelny, A.O., Lin, K.S., McGeary, S.E., Gupta, S., and Bartel, D.P. (2020). The Dynamics of Cytoplasmic mRNA Metabolism. Molecular Cell 77, 786–799.e10. 10.1016/j.molcel.2019.12.005.

15. Czarnocka-Cieciura, A., Poznański, J., Turtola, M., Tomecki, R., Krawczyk, P.S., Mroczek, S., Orzeł, W., Saha, U., Jensen, T.H., Dziembowski, A., et al. (2024). Modeling of mRNA deadenylation rates reveal a complex relationship between mRNA deadenylation and decay. EMBO J. 10.1038/s44318-024-00258-3.

16. Audebert, L., Feuerbach, F., Zedan, M., Schürch, A.P., Decourty, L., Namane, A., Permal, E., Weis, K., Badis, G., and Saveanu, C. (2024). RNA degradation triggered by decapping is largely independent of initial deadenylation. EMBO J. 10.1038/s44318-024-00250-x.

17. Arae, T., Morita, K., Imahori, R., Suzuki, Y., Yasuda, S., Sato, T., Yamaguchi, J., and Chiba, Y. (2019). Identification of Arabidopsis CCR4-NOT Complexes with Pumilio RNA-Binding Proteins, APUM5 and APUM2. Plant and Cell Physiology *60*, 2015–2025. 10.1093/pcp/pcz089.

18. Khalizeva, E., Latifkar, A., Xiang, K., Bartel, D.P., Ly, J., and Cheeseman, I.M. (2026). Global stabilization of the transcriptome in mitotic cells. EMBO J 45, 3563–3588. 10.1038/s44318-026-00765-5.

19. Sorenson, R.S., Deshotel, M.J., Johnson, K., Adler, F.R., and Sieburth, L.E. (2018). Arabidopsis mRNA decay landscape arises from specialized RNA decay substrates, decapping-mediated feedback, and redundancy. Proceedings of the National Academy of Sciences of the United States of America 115, E1485–E1494. 10.1073/pnas.1712312115.

20. Wu, H.-Y.L., Ai, Q., Teixeira, R.T., Nguyen, P.H.T., Song, G., Montes, C., Elmore, J.M., Walley, J.W., and Hsu, P.Y. (2024). Improved super-resolution ribosome profiling reveals prevalent translation of upstream ORFs and small ORFs in Arabidopsis. Plant Cell 36, 510–539. 10.1093/plcell/koad290.

21. Giraudo, P., Simonnot, Q., Pflieger, D., Peter, J., Gagliardi, D., and Zuber, H. (2024). Nano3’RACE: A Method to Analyze Poly(A) Tail Length and Nucleotide Additions at the 3’ Extremity of Selected mRNAs Using Nanopore Sequencing. Methods Mol Biol 2723, 233–252. 10.1007/978-1-0716-3481-3_14.

22. Suzuki, Y., Arae, T., Green, P.J., Yamaguchi, J., and Chiba, Y. (2015). AtCCR4a and AtCCR4b are Involved in Determining the Poly(A) Length of Granule-bound starch synthase 1 Transcript and Modulating Sucrose and Starch Metabolism in Arabidopsis thaliana. Plant and Cell Physiology 56, 863–874. 10.1093/pcp/pcv012.

23. Shimada, A., and Saze, H. (2024). RNA quality control by CCR4 safeguards chromatin integrity and centromere function in Arabidopsis. Preprint at bioRxiv, 10.1101/2024.08.23.608929 10.1101/2024.08.23.608929.

24. Wang, L., Li, H., Lei, Z., Jeong, D.-H., and Cho, J. (2024). The CARBON CATABOLITE REPRESSION 4A- mediated RNA deadenylation pathway acts on the transposon RNAs that are not regulated by small RNAs. New Phytologist 241, 1636–1645. 10.1111/nph.19435.

25. Sorenson, R.S., and Sieburth, L.E. (2025). Decay drives RNA abundance regulation using three distinct regulatory mechanisms. Preprint at bioRxiv, 10.1101/2025.05.09.653099 10.1101/2025.05.09.653099.

26. Chantarachot, T., Sorenson, R.S., Hummel, M., Ke, H., Kettenburg, A.T., Chen, D., Aiyetiwa, K., Dehesh, K., Eulgem, T., Sieburth, L.E., et al. (2020). DHH1/DDX6-like RNA helicases maintain ephemeral half-lives of stress-response mRNAs. Nature Plants 6, 675–685. 10.1038/s41477-020-0681-8.

27. Carpentier, M.-C., Receveur, A.-E., Boubegtitene, A., Cadoudal, A., Bousquet-Antonelli, C., and Merret, R. (2024). Genome-wide analysis of mRNA decay in Arabidopsis shoot and root reveals the importance of co-translational mRNA decay in the general mRNA turnover. Nucleic Acids Research 52, 7910–7924. 10.1093/nar/gkae363.

28. Webster, M.W., Chen, Y.-H., Stowell, J.A.W., Alhusaini, N., Sweet, T., Graveley, B.R., Coller, J., and Passmore, L.A. (2018). mRNA Deadenylation Is Coupled to Translation Rates by the Differential Activities of Ccr4-Not Nucleases. Molecular Cell 70, 1089–1100.e8. 10.1016/j.molcel.2018.05.033.

29. Yi, H., Park, J., Ha, M., Lim, J., Chang, H., and Kim, V.N. (2018). PABP Cooperates with the CCR4-NOT Complex to Promote mRNA Deadenylation and Block Precocious Decay. Molecular Cell 70, 1081–1088.e5. 10.1016/j.molcel.2018.05.009.

30. Scheer, H., de Almeida, C., Ferrier, E., Simonnot, Q., Poirier, L., Pflieger, D., Sement, F.M., Koechler, S., Piermaria, C., Krawczyk, P., et al. (2021). The TUTase URT1 connects decapping activators and prevents the accumulation of excessively deadenylated mRNAs to avoid siRNA biogenesis. Nat Commun 12, 1298. 10.1038/s41467-021-21382-2.

31. Gaffney, T., Friedrich, L., Vernooij, B., Negrotto, D., Nye, G., Uknes, S., Ward, E., Kessmann, H., and Ryals, J. (1993). Requirement of salicylic acid for the induction of systemic acquired resistance. Science 261, 754–756. 10.1126/science.261.5122.754.

32. Zhang, W., Murphy, C., and Sieburth, L.E. (2010). Conserved RNaseII domain protein functions in cytoplasmic mRNA decay and suppresses Arabidopsis decapping mutant phenotypes. Proc. Natl. Acad. Sci. U.S.A. 107, 15981–15985. 10.1073/pnas.1007060107.

33. Lim, J., Ha, M., Chang, H., Kwon, S.C., Simanshu, D.K., Patel, D.J., and Kim, V.N. (2014). Uridylation by TUT4 and TUT7 marks mRNA for degradation. Cell 159, 1365–1376. 10.1016/j.cell.2014.10.055.

34. Yu, S., and Kim, V.N. (2020). A tale of non-canonical tails: gene regulation by post-transcriptional RNA tailing. Nat Rev Mol Cell Biol 21, 542–556. 10.1038/s41580-020-0246-8.

35. Zuber, H., Scheer, H., Ferrier, E., Sement, F.M., Mercier, P., Stupfler, B., and Gagliardi, D. (2016). Uridylation and PABP cooperate to repair mRNA deadenylated ends in Arabidopsis. Cell Rep 14, 2707–2717. 10.1016/j.celrep.2016.02.060.

36. Scheer, H., Zuber, H., De Almeida, C., and Gagliardi, D. (2016). Uridylation earmarks mRNAs for degradation… and more. Trends in Genetics 32, 607–619. 10.1016/j.tig.2016.08.003.

37. Tang, T.T., Stowell, J.A., Hill, C.H., and Passmore, L.A. (2019). The intrinsic structure of poly(A) RNA determines the specificity of Pan2 and Caf1 deadenylases. Nat Struct Mol Biol 26, 433–442. 10.1038/s41594-019-0227-9.

38. Lee, Y., Levdansky, Y., Jung, Y., Kim, V.N., and Valkov, E. (2024). Deadenylation kinetics of mixed poly(A) tails at single-nucleotide resolution. Nat Struct Mol Biol 31, 826–834. 10.1038/s41594-023-01187-1.

39. Muller, R.Y., Myers, T.M., Valkov, E., and Bartel, D.P. (2026). The molecular determinants of PABPC-mediated deadenylation rate. Preprint at bioRxiv, 10.64898/2026.06.05.728831 10.64898/2026.06.05.728831.

40. Park, J., Kim, M., Yi, H., Baeg, K., Choi, Y., Lee, Y., Lim, J., and Kim, V.N. (2023). Short poly(A) tails are protected from deadenylation by the LARP1–PABP complex. Nat Struct Mol Biol 30, 330–338. 10.1038/s41594-023-00930-y.

41. Caulier, G., Siblini, J., Sène, L., Mauxion, F., and Séraphin, B. (2025). The CCR4–NOT complex: a multifaceted sensor of molecular signals instructing eukaryotic mRNA translation and stability. Nucleic Acids Res 53, gkaf1401. 10.1093/nar/gkaf1401.

42. Siegel, D.A., Le Tonqueze, O., Biton, A., Zaitlen, N., and Erle, D.J. (2022). Massively parallel analysis of human 3′ UTRs reveals that AU-rich element length and registration predict mRNA destabilization. G3 Genes|Genomes|Genetics *12*, jkab404. 10.1093/g3journal/jkab404.

43. Yi, H., Park, J., Ha, M., Lim, J., Chang, H., and Kim, V.N. (2018). PABP Cooperates with the CCR4-NOT Complex to Promote mRNA Deadenylation and Block Precocious Decay. Molecular Cell 70, 1081–1088.e5. 10.1016/j.molcel.2018.05.009.

44. Alles, J., Legnini, I., Pacelli, M., and Rajewsky, N. (2023). Rapid nuclear deadenylation of mammalian messenger RNA. iScience 26, 105878. 10.1016/j.isci.2022.105878.

45. Grandi, C., Emmaneel, M., Nelissen, F.H.T., Roosenboom, L.W.M., Petrova, Y., Elzokla, O., and Hansen, M.M.K. (2024). Decoupled degradation and translation enables noise modulation by poly(A) tails. Cell Syst. 15, 526–543.e7. 10.1016/j.cels.2024.05.004.

46. Gazzani, S., Lawrenson, T., Woodward, C., Headon, D., and Sablowski, R. (2004). A link between mRNA turnover and RNA interference in Arabidopsis. Science 306, 1046–1048. 10.1126/science.1101092.

47. Xu, J., and Chua, N.-H. (2009). Arabidopsis decapping 5 is required for mRNA decapping, P-body formation, and translational repression during postembryonic development. Plant Cell 21, 3270–3279. 10.1105/tpc.109.070078.

48. Sement, F.M., Ferrier, E., Zuber, H., Merret, R., Alioua, M., Deragon, J.-M., Bousquet-Antonelli, C., Lange, H., and Gagliardi, D. (2013). Uridylation prevents 3’ trimming of oligoadenylated mRNAs. Nucleic Acids Res. 41, 7115–7127. 10.1093/nar/gkt465.

49. Wawer, I., Golisz, A., Sulkowska, A., Kawa, D., Kulik, A., and Kufel, J. (2018). mRNA decapping and 5′-3′ decay contribute to the regulation of ABA Signaling in Arabidopsis thaliana. Front. Plant Sci. 9, 312. 10.3389/fpls.2018.00312.

50. Grefen, C., Donald, N., Hashimoto, K., Kudla, J., Schumacher, K., and Blatt, M.R. (2010). A ubiquitin-10 promoter-based vector set for fluorescent protein tagging facilitates temporal stability and native protein distribution in transient and stable expression studies. Plant J. 64, 355–365. 10.1111/j.1365-313X.2010.04322.x.

51. Martin, M. (2011). Cutadapt removes adapter sequences from high-throughput sequencing reads. EMBnet.journal 17, 10–12. 10.14806/ej.17.1.200.

52. Kim, D., Paggi, J.M., Park, C., Bennett, C., and Salzberg, S.L. (2019). Graph-based genome alignment and genotyping with HISAT2 and HISAT-genotype. Nat Biotechnol 37, 907–915. 10.1038/s41587-019-0201-4.

53. Liao, Y., Smyth, G.K., and Shi, W. (2014). featureCounts: an efficient general purpose program for assigning sequence reads to genomic features. Bioinformatics 30, 923–930. 10.1093/bioinformatics/btt656.

54. Love, M.I., Huber, W., and Anders, S. (2014). Moderated estimation of fold change and dispersion for RNA-seq data with DESeq2. Genome Biology 15, 550. 10.1186/s13059-014-0550-8.

55. Lamesch, P., Berardini, T.Z., Li, D., Swarbreck, D., Wilks, C., Sasidharan, R., Muller, R., Dreher, K., Alexander, D.L., Garcia-Hernandez, M., et al. (2012). The Arabidopsis Information Resource (TAIR): improved gene annotation and new tools. Nucleic Acids Res 40, D1202–1210. 10.1093/nar/gkr1090.

56. Dufresne, P.J., Ubalijoro, E., Fortin, M.G., and Laliberté, J.-F. (2008). Arabidopsis thaliana class II poly(A)-binding proteins are required for efficient multiplication of turnip mosaic virus. Journal of General Virology 89, 2339–2348. 10.1099/vir.0.2008/002139-0.

